# Excitatory and inhibitory spike timing dependent plasticity shape motif evolution and computations in recurrent networks

**DOI:** 10.64898/2026.12.07.772138

**Authors:** Zach Mobille, Nabhit Singhal, Lorelei Linkel, Hannah Choi

## Abstract

Networks of excitatory and inhibitory neurons (E-I networks) in the brain exhibit non-random structure and are dynamic at the level of both neural activity and plastic synapses. Spike-timing dependent plasticity (STDP) is a powerful mechanism for enabling computations and creating favorable dynamical regimes in small circuits and large networks. It has been shown that excitatory STDP (eSTDP) is able to modify the structure of recurrent neural networks at the level of large neural assemblies as well as in local microcircuits or “motifs” of neurons connected by one or two synapses, embedded in the larger network. Our understanding of the effects that inhibitory STDP (iSTDP) has on the resulting dynamics of 2-synapse motifs in recurrent E-I networks, however, is comparably limited. To this end, we extend a previously developed mean-field theory for 1- and 2-synapse motif evolution in purely excitatory networks with eSTDP receiving uncorrelated stimuli to the case of E-I networks with both excitatory and inhibitory STDP that are driven by stimuli with varying degrees of spatial correlations. We find that small amounts of correlation in the external stimulus can induce qualitatively different outcomes for the evolution of two-synapse motif strengths, as compared to the case of independent stimuli. The direction of these motif strength dynamics are shown to depend on the frequency of underlying motifs in the network’s topology. Our theory agrees with simulations on Erdős–Rényi networks and predicts motif strength dynamics in networks with more realistic topologies including rat visual cortex and fly central complex. The anatomical changes induced by plasticity are shown to be associated with changes to local and global computations by the network. Altogether, our results reveal how cell-type specific plasticity, stimulus correlations, and network topology jointly shape the evolution of motifs and their associated computations in recurrent networks, providing insight into how biological learning and naturalistic stimulus statistics sculpt synaptic connectivity, and in turn, influence network computation.

## I. INTRODUCTION

The collective dynamics of neuronal networks emerge not only from intrinsic single-cell dynamics, but also from the interplay between synaptic connectivity and external inputs [1, 2]. Conversely, neuronal activity shapes synaptic connectivity through plasticity and learning on timescales ranging from milliseconds to years [3]. This two-way relationship between stimulus-dependent neural activity and synaptic plasticity is becoming an increasingly appreciated area of interest by theorists [4–12] and experimentalists [13–16], alike.

Spike-timing dependent plasticity of excitatory synapses (eSTDP) is one instance of synaptic dynamics which was first observed in cortex [17] and later quantified more precisely in hippocampus [18]. Since its discovery, eSTDP has garnered wide interest and been shown to enable sequence learning [19, 20], selectively amplify correlated input [21], enable temporal spike coding [22], facilitate transitions from sub-critical to super-critical network states [23], promote the formation of neural assemblies in response to correlated input [10, 12], and much more (see Refs [24–26] for a review). Particularly relevant to the present work, eSTDP has been shown to be a mechanism that can suppress or promote the formation of 1- and 2-synapse microcircuits or “motifs” in purely excitatory networks receiving uncorrelated white noise stimuli, depending on initial network structure [9]. Importantly, this study [9] did not consider the presence or plasticity of inhibitory neurons, nor did it consider how correlations in the stimulus to the recurrent network would shape the evolution of its motif structure. These are two important biological factors whose combined effect on the evolution of synaptic connectivity are only beginning to be understood [10, 12].

Inhibitory spike-timing dependent plasticity (iSTDP) was first discovered in hippocampus [27] and characterized quantitatively in cortex [28]. Perhaps owing to its later discovery [29, 30], iSTDP has received considerably less attention than eSTDP in modeling studies. Classic work shows that homeostatic iSTDP is necessary for the maintenance of stable network states in the face of excitatory assembly learning [7] and can mediate the formation and retrieval of synaptic memories [31, 32]. While iSTDP has been included in recent models of assembly learning in excitatory-inhibitory (EI) networks [10, 12], it is assumed to act instantaneously on the timescale of eSTDP and the resulting dynamics of inhibitory motifs simplify greatly; two-synapse motifs involving inhibitory neurons are not considered and do not contribute significantly to the evolution of network structure. Furthermore, only the excitatory neurons are considered to receive stimulus correlations in these studies [10, 12], even though experimental evidence suggests that stimulus correlations exist between excitatory and inhibitory neurons in cortex [33]. Recent work has characterized how heterogeneity in the eSTDP rules of small circuits and all-to-all coupled networks receiving uncorrelated stimuli is needed for the formation of all possible 3-neuron motifs [34]. Although iSTDP was included in this study [34], it played a purely stabilizing role on the excitatory firing rates and the time evolution of cell-type specific 2-synapse motifs in sparse networks receiving correlated stimuli were not studied. Comprehensive mean-field approximations of motif dynamics shaped by both eSTDP and iSTDP in realistic stimulus conditions, therefore, are missing.

Motivated by these gaps in the theoretical literature, as well as a growing body of empirical work characterizing the over- and underrepresentation of cell-type specific 2- and 3-neuron motifs in mouse cortex [35] and fly whole brain [36], we aim to extend the approach originally developed in Ref. [9] to recurrent E-I networks receiving correlated stimuli with both eSTDP and iSTDP—an important extension given that sensory signals in natural environments are often correlated across space. Namely, we derive a set of self-consistent mean-field equations for the evolution of all one- and two-synapse motifs that evolve under *E →E* and *I→ E* plasticity in a recurrent network receiving spatially correlated white noise input. With this theory in hand, we show how stimulus correlations and initial network structures jointly determine the long term dynamics of motifs when driven by both eSTDP and iSTDP. Lastly, we demonstrate how these changes in the anatomical structure predicted by our theory result alter computations both locally, at the motif level, and globally, at the network level.

## II. RESULTS

### A. Spiking neuronal network model

#### 1. Neuronal dynamics

Our networks are comprised of *N* exponential integrate and fire neurons [9, 12, 37] with the voltage dynamics:

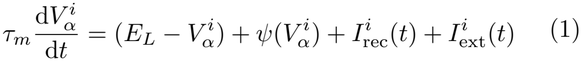

where *α* = {*E, I}* indicates whether the *i*^th^ cell is excitatory or inhibitory. Unless otherwise noted, we take *N*_*E*_ = 800 of the cells to be excitatory and *N*_*I*_ = 200 of the cells to be inhibitory. The first term in Equation 1 captures exponential relaxation to the leak potential *E*_*L*_ with a membrane time constant *τ*_*m*_ when the neuron is in a passive state. The second term 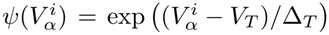 is an exponential nonlinearity with sharpness Δ_*T*_ that amplifies depolarizations of 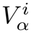 above the threshold *V*_*T*_ . This nonlinearity leads to spikes when the voltage exceeds a maximum *V*_max_, at which point it is clamped to a reset value *V*_re_ *< V*_max_ for a refractory period of *τ*_ref_ before continuing to obey Eq. 1. The third term models the recurrent input to neuron *i* from other neurons in the network and is given by 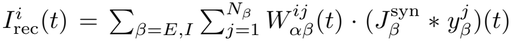. The pre-synaptic spike trains 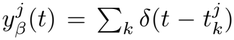are convolved with synaptic filter 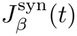 and multiplied by the synaptic connection strength 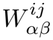 from *j* to *i* which is time-dependent according to the plasticity rules described below. For *β* = *E* (excitatory inputs), the synaptic filter is 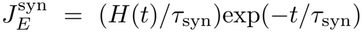 and for *β* = *I* (inhibitory inputs), it is given by 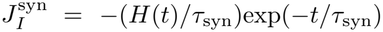. The quantity *H*(*t*) is a Heaviside function taking a value of 0 for *t ≤* 0 and 1 for *t >* 0. The fourth and final term in Eq. 1 describes the external input to neuron *i* and is given by the white noise process 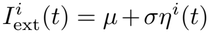where 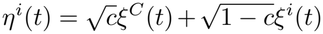.

The common input *ξ*^*C*^(*t*) and the private inputs *ξ*^*i*^(*t*) for *i* = 1, …, *N* are independent white noise processes. By tuning the stimulus correlation parameter *c* from 0 to 1, we modulate the level of common input provided to the network but keep the overall variance of the external input fixed at *σ*^2^. A depiction of our network model is shown in Fig. 1A with example raster plots in Fig. 1B. The values and descriptions of parameters for the neuronal dynamics are in Table I.

**FIG. 1.**
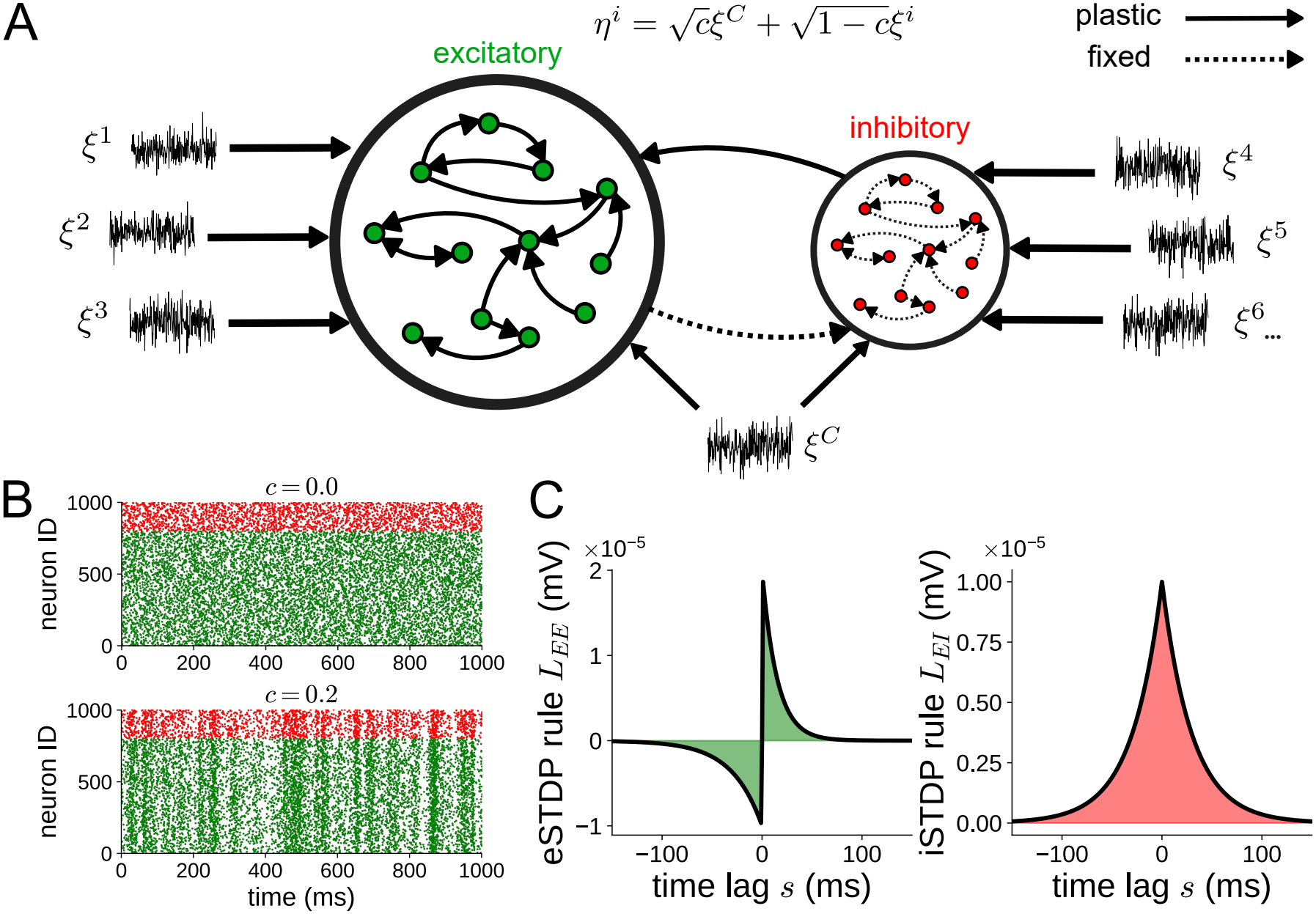
(A) Schematic of stimulus-driven spiking network and plasticity model. (B) Example raster plots of spiking network activity in response to uncorrelated white noise stimuli (top, *c* = 0.0) and correlated stimuli (bottom, *c* = 0.2). (C) Depiction of spike timing dependent plasticity (STDP) learning rules for excitatory-to-excitatory synapses (left) and inhibitory-to-excitatory synapses (right). The eSTDP rule we use here has a negative integral (*S*_*EE*_ *<* 0) which means it is a depression-dominated rule [9]. In addition to the spike timing component of the iSTDP rule indicated in the plot here, there is a fixed depression *d*_*EI*_ of the synaptic weight every time the pre-synaptic inhibitory neuron spikes, as explained in Section II A 3.

#### 2. Excitatory plasticity

The excitatory to excitatory (*E→ E*) synapses 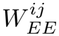 are dynamic in our model and follow a spike timing dependent plasticity (STDP) rule we refer to as the eSTDP rule [10, 12]. When a pair of spikes occur at two connected excitatory neurons, the strength of the synapse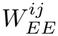 that couples them follows the update

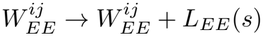

where 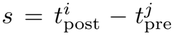 is the time lag between the two spikes. The function *L*_*EE*_(*s*) describes the eSTDP rule and is given by:

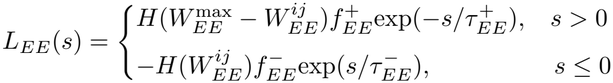

where 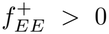 and 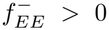are the amplitudes of synaptic potentiation and depression with corresponding timescales 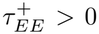 0 and 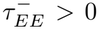. The Heaviside functions *H*(.) prevent the excitatory weights from depressing to negative values or potentiating above a certain maximum 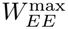. A plot of this function for our choice of parameters is shown on the left of Fig. 1C. We define the integral of this function to be 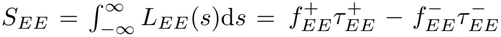, an important quantity in the low dimensional theory for motif evolution studied below. Potentiation-dominated rules with *S*_*EE*_ *>* 0 have previously been shown to result in monotonic dynamics where the weights of purely excitatory networks all potentiate to maximum, regardless of initial condition. We instead focus on depression-dominated rules with *S*_*EE*_ *<* 0 which have been shown to admit bi-stable motif dynamics where weights either depress to 0 or potentiate to maximum, depending on initial synaptic strength [9]. Our specific choice of 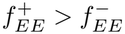 and 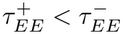 is informed by experimental measurements [24, 38]. Since potentiation only occurs when the pre-synaptic spike precedes the post-synaptic spike, the rule described by *L*_*EE*_ above is causal [12].

#### 3. Inhibitory plasticity

In addition to excitatory plasticity, we also include inhibitory plasticity in our recurrent network model and assume that it only occurs at the inhibitory to excitatory (*I→ E*) synapses. The particular inhibitory spike timing dependent plasticity (iSTDP) rule used here has been studied elsewhere [10, 12, 31] and incurs a weight change

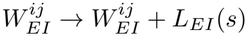

when a presynaptic inhibitory spike at 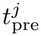and a post-synaptic excitatory spike at 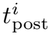 are separated by time 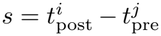 . The weight change as a function of *s* is given by

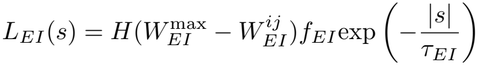

where *f*_*EI*_ *>* 0 is the amplitude of synaptic potentiation at timescale *τ*_*EI*_ *>* 0. The Heaviside function prevents the weights from potentiating over a maximum strength 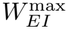. This function is shown on the right of Fig. 1C and its integral is given by 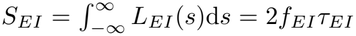 . Due to the symmetry of the iSTDP rule with respect to zero time lag *s* = 0, this is considered an acausal STDP rule [12].

In addition to synaptic potentiation occurring on pairs of spikes between a pre-synaptic inhibitory neuron *j* and post-synaptic excitatory *i* neuron, synaptic depression occurs whenever pre-synaptic *j* spikes [27, 39]. The update is given by

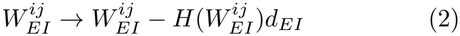

where *d*_*EI*_ *>* 0 is the amplitude of depression and 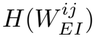 prevents the weights from running negative. This combination of depression and potentiation at *I* →*E* synapses creates a target firing rate for the excitatory neurons given by

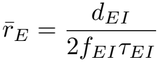

which was proven in Ref. [31]. Since this iSTDP stabilizes the excitatory neurons at a fixed firing rate, it is often referred to as a “homeostatic rule,” a terminology we adopt here. The specific values we use here for the time constant *τ*_*EI*_ = 30 ms and target firing rate 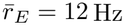have been inherited from a previous theoretical study [12] where they were chosen to induce stable firing rate dynamics. The order of magnitude for the amplitude of the iSTDP rule *f*_*EI*_ used here is distinct from previous theoretical studies [10, 12] in which a large *f*_*EI*_ allowed for a simplification of the fast dynamics of inhibitory motifs. Instead, we choose a value for *f*_*EI*_ where the speed of iSTDP is similar to that of eSTDP, which allows for richer inhibitory motif dynamics and is also consistent with experiments demonstrating that iSTDP stabilizes on the timescale of tens of minutes and not instantaneously [40, 41]. All parameter values for both eSTDP and iSTDP rules are in Table II.

#### 4. Network construction

Before plasticity is applied to our networks, they are initialized as

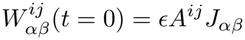

where *ϵ* = 1*/N* is a scaling factor that ensures weak coupling, *J*_*αβ*_ is a cell-type specific coupling strength, and *A*^*ij*^ is the adjacency matrix taking a value of 0 when no connection from *j* to *i* exists and a value of 1 when there is a connection from *j* to *i*. We utilize two different models for *A*^*ij*^. The first model is an Erdős–Rényi network with Pr(*A*^*ij*^ = 1) = *p*_conn_ and Pr(*A*^*ij*^ = 0) = 1 *−p*_conn_ where *p*_conn_ is the connection probability. To test the effect of higher order motif structure in *A*^*ij*^ on motif formation and computation, we also implement second order networks (SONETs) [42] with the following probability distribution:

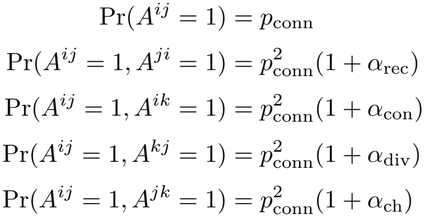

where *α*_rec_, *α*_con_, *α*_div_, and *α*_ch_ are parameters controlling the amount of reciprocal, convergent, divergent, and chain motifs relative to those expected in an independent network. For more details on this network model, see ref. [42]. For all networks studied here, we do not allow autapses by setting *A*^*ii*^ = 0 for all *i* = 1, …, *N* . For all parameter values relevant to the initial network structures used here, see Table III.

### B. Individual weight dynamics under correlated stimuli

Following previous work [9, 12], our theory assumes that the networks operate in a weak-coupling regime where the spike trains *y*^*i*^(*t*) = Σ_*k*_ *δ*(*t − t*^*ik*^) can be described as a small perturbation 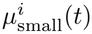 to their state in the absence of network coupling, 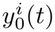 (*t*). First defining the mean-subtracted spike trains in the Fourier domain:

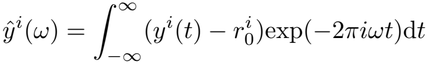

where 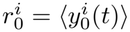 is the baseline firing rate of neuron *i*.

We use the hat notation 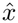 to denote the Fourier transform of *x*. The full response 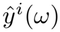 is given by [43]:

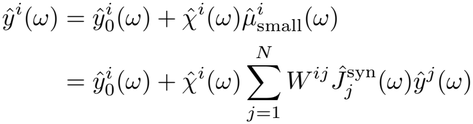

where 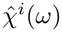 is the linear response function of neuron *i*, 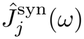 is the synaptic filter of neuron *j*, and *W*^*ij*^ is the synaptic coupling from neuron *j* to *i*. We note that the sign of the interaction (excitatory or inhibitory) is contained in the sign of 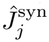, which makes all entries of *W*^*ij*^ non-negative and allows us to interpret the signs of all of motif variables discussed in the following sections the same way. Following others [44], we define the interaction matrix 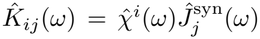 which allows us to write down the spike train cross-covariance function as

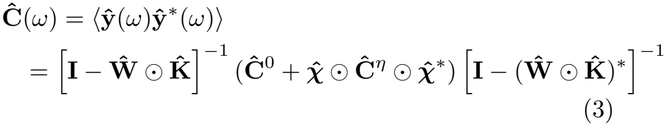

where we have suppressed the *ω*-dependence in the second line. The symbol *⊙* denotes an elementwise product, ^*\**^ denotes complex conjugate transpose, **Ĉ**^0^(*ω*) is the autocovariance in the absence of synaptic coupling, 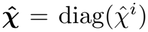 is the matrix of linear responses, and **Ĉ**^*η*^ is the covariance of the external stimulus *η*. In the weak-coupling regime studied here, the spectral radius Ψ of the effective interaction matrix 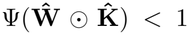 and we can apply the Neumann series 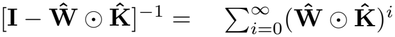 to the r.h.s of Eq. 3, giving

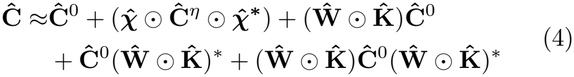

where we have expanded the sums and truncated the Neumann series to *i* = *j* = 1 as the higher order terms are negligible when connections are weak. We show the accuracy of this theory for estimating the spike train cross-covariance of four different types of neuron pairs in Fig. 2A receiving uncorrelated (*c* = 0.0, left of Fig. 2A) and correlated stimuli (*c* = 0.3, right of Fig. 2A) of the form:

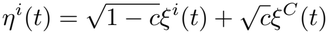

where *ξ*^*i*^(*t*) is a white noise process unique to neuron *i, ξ*^*C*^(*t*) is a white noise process common to both neurons, and 0 *≤c ≤*1 is a stimulus correlation parameter controlling their relative contribution. With this model of correlated white noise stimuli, the off-diagonal entries of the stimulus covariance matrix **Ĉ**^*η*^ (*ω*) are given by 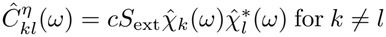, where 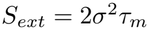 is the power spectral density of the shared external noise and *c* is the pairwise noise correlation coefficient [43, 45]. In Fig. 2A, the gray traces for *C*_*ij*_ are computed numerically from the simulated spike trains and the blue curves are computed from the truncation in Eq. 4.

**FIG. 2.**
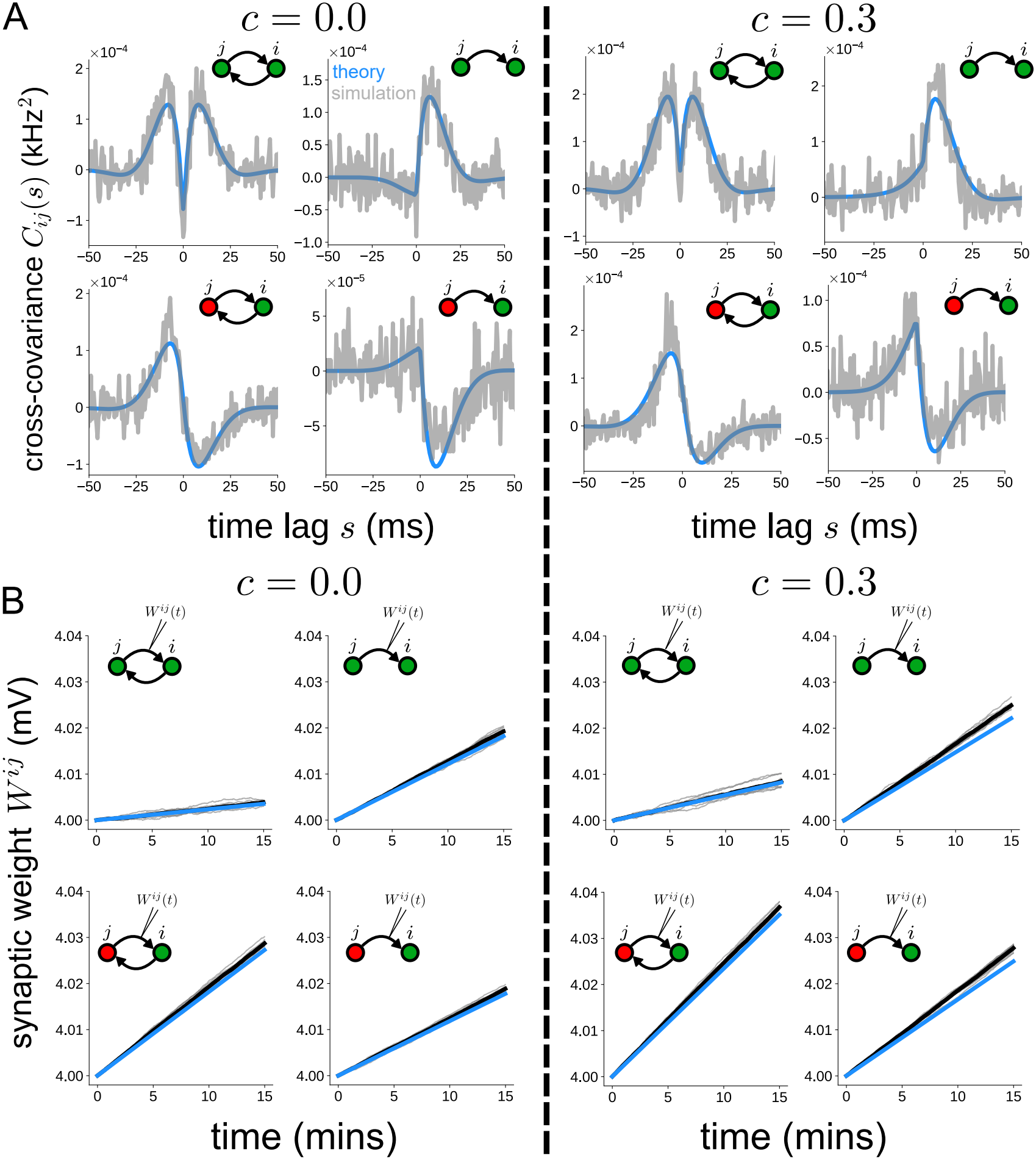
(A) Spike train cross-covariances in the time domain *C*_*ij*_ (*s*) for 4 types of neuron pairs (*E ↔E, E → E, I ↔E*, and *I → E*; see inset diagrams) receiving white noise stimuli of correlation level *c* = 0.0 (left) and *c* = 0.3 (right). We use Eq. 4 to compute the blue theory curves and the gray traces are obtained numerically from a simulated spike train over a single random stimulus realization, averaged over the duration of the trial. (B) Dynamics of individual weights under eSTDP+iSTDP for the same 4 types of neuron pairs as in (A) receiving white noise stimuli of correlation *c* = 0.0 (left) and *c* = 0.3 (right). The blue theory curves result from integration of Eq. 5 for (A) and Eq. 6 for (B), the thin gray traces show the values of the weight for 10 independent random stimulus seeds, and the thick black traces show the mean across the stimulus seeds. The electrode cartoon shows which weight in the neuron pair is being tracked over time. For the *E ↔E* and *I ↔E* reciprocal pairs, both synaptic weights are initialized at the same value. In (B), the target firing rate of the iSTDP rule is set to 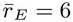 Hz.

If we assume that the spike train cross covariance *C*_*ij*_(*s*) is static on the timescale of eSTDP and iSTDP [21], we may write the dynamics of *E → E* weights as

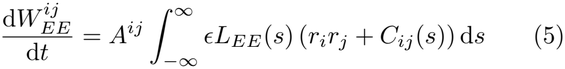

and the dynamics of *I → E* weights as

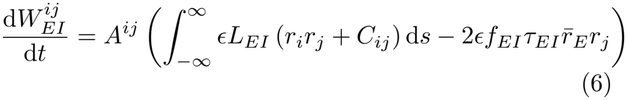

where stimulus correlations shape the spike train cross-covariance *C*_*ij*_ via the 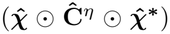 term in the expansion Eq. 3. In Eqs. 5 and 6 above, the adjacency *A*^*ij*^ = 1 if the connection *j → i* exists and 0 otherwise. The parameter *ϵ* = 1*/N* is a quantity that sets the scale of the learning rules and the synaptic weight matrix so that weak-coupling and a separation of timescales between spiking and learning are maintained. The quantity *r*_*i*_ is the average firing rate of the *i*^th^ neuron, *f*_*EI*_ is the iSTDP amplitude, *τ*_*EI*_ is the iSTDP time constant, and 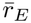 is the excitatory target firing rate of the iSTDP rule (see Methods for details). Evaluating the cross covariance *C*_*ij*_(*s*) with Eq. 4 at the initial weights **W**(*t* = 0) and inserting this into the synaptic dynamics provided by Eqs. 5 and 6 allows for direct integration of the evolution of an individual weight under eSTDP and iSTDP. The result of which is shown in Fig. 2B for uncorrelated (*c* = 0.0) and correlated (*c* = 0.3) white noise stimuli.

Note that for both correlated and uncorrelated stimuli in Fig. 2B, the *E → E* pair shows faster potentiation than the *E ↔ E* pair. This is due to the causal nature of the eSTDP rule used here. Pre-synaptic spikes preceding post-synaptic spikes in time results in potentiation and the reverse results in depression. For a bidirectionally-coupled pair of excitatory neurons, the reverse occurs more often than for a unidirectionally-coupled pair, thus resulting in slower potentiation. In both the *E → E* and *E ↔E* pair, stimulus correlations speed up synaptic potentiation. Due to the symmetry of the iSTDP rule, stimulus correlations speed up synaptic potentiation and potentiation occurs more quickly for reciprocally-coupled pairs than unidirectionally-coupled ones.

### C. Mean-field theory for motif dynamics in eSTDP networks

In this section, we start by focusing on the simple case of a network with both excitatory and inhibitory neurons (an E-I network) but only excitatory STDP. As we are ultimately interested in the dynamics of motifs in the networks and not just individual weights, let us define the mean *E → E* synaptic strength across the network as

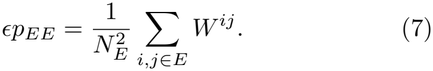

where the notation *i, j ∈ E* denotes that both neurons *i* and *j* are in the excitatory population. In order to obtain a mean-field description of the dynamics of this variable under eSTDP, we require a mean-field description of the covariance *C*_*ij*_. From the truncation in Eq. 4, the spike train cross covariance between neurons *i* and *j* in the temporal domain reads [10, 43]

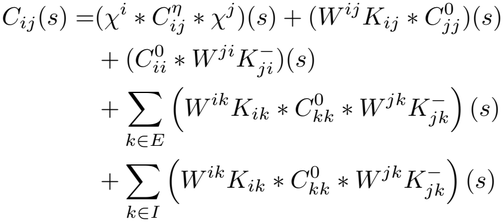

where **C**^*η*^ is the covariance matrix of the external stimulus, *χ*^*i*^(*s*) is the linear response of the *i*^th^ neuron, and 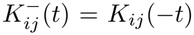 is the time reversal of the interaction from *j* to *i*. The first term represents covariance from external inputs, the second term represents forward interactions, the third backward connections, the fourth common input from excitatory neurons, and the fifth common input from inhibitory neurons. If the external stimulus to neuron *i* is given by 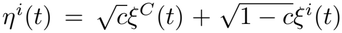 where *ξ*^*C*^ *∼ N* (0, *σ*) and *ξ*^*i*^ *∼ N* (0, *σ*), then 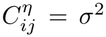 for *i* = *j* and 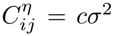 for *i ≠ j*. Defining the population averaged autocovariances in the absence of synaptic coupling 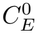 over excitatory neurons and 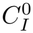 for inhibitory neurons, as well as the population-averaged interactions *K*_*EE*_, *K*_*EI*_, *K*_*IE*_, and *K*_*II*_ and firing rate *r*_*E*_, we may rewrite the covariance between excitatory neurons (*i, j ∈ E*) as

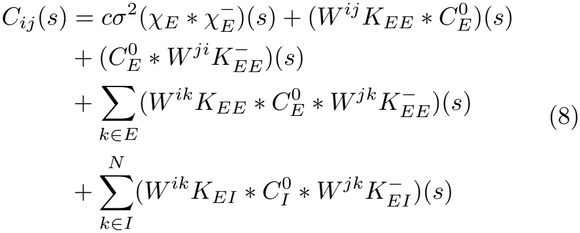

The time derivative of the mean *E → E* weight is

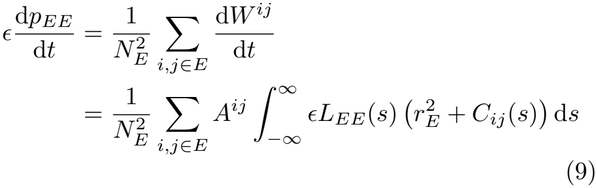

Inserting Eq. 8 into Eq. 9 and performing re-summing over the sums of weights [44] yields the leading order dynamics for *p*_*EE*_:

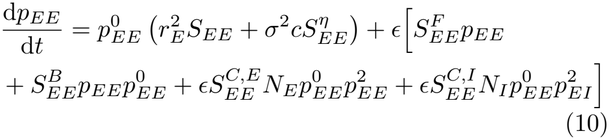

where 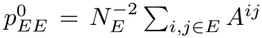 is the connection probability between excitatory neurons, *r*_*E*_ is the population-averaged firing rate of the excitatory neurons and 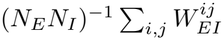 is the mean inhibitory-to-excitatory synaptic strength. The quantities 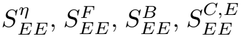 and 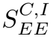 are referred to as the motif coefficients and come from integrating the eSTDP learning rule multiplied by each term in the cross-covariance expansion in Eq. 8. The motif coefficients are defined and visualized in Appendix D. In general, eSTDP causes the excitatory firing rate *r*_*E*_ to drift due to dynamic recurrent connections *p*_*EE*_ from plasticity. When there is no iSTDP in the network, the *r*_*E*_ dynamics are given by:

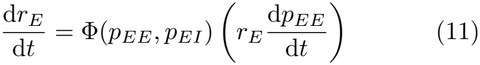

where Φ(*p*_*EE*_, *p*_*EI*_ ) is a function of *p*_*EE*_ and *p*_*EI*_ whose exact form is given in Appendix E. From Eq. 11, it is clear that d*r*_*E*_*/*d*t* = 0 when d*p*_*EE*_*/*d*t* = 0. The curve in the (*r*_*E*_, *p*_*EE*_) plane that satisfies d*p*_*EE*_*/*d*t* = 0 thus forms a nullcline for both variables and is visualized in the vector field plots of Fig. 3A as a function of stimulus correlation *c* and inhibition strength *p*_*EI*_ . It is clear that the nullcline is a separatrix in each case, whose position and shape is modulated by stimulus correlations and inhibition strength. On one side of the separatrix, networks depress toward *p*_*EE*_ = 0 in the long term. On the other side of the separatrix, the network potentiates toward a maximum value 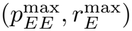 determined by the maximum *E → E* weight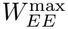. Increasing the inhibition strength shifts the separatrix toward higher values of *p*_*EE*_, thus requiring higher initial recurrent excitation *p*_*EE*_(*t* = 0) to be in a state tending to long-term potentiation. Increasing the stimulus correlation has the opposite effect, shifting the separatrix toward lower and in some cases, negative, values of *p*_*EE*_. This results in larger areas of phase space where networks tend to potentiate in the long term. In the examples where the the separatrix is located at unphysical values of *p*_*EE*_ *<* 0, the network will potentiate to 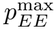 no matter how small of an initial mean exc. strength *p*_*EE*_ it has (e.g. as in the bottom two panels of Fig. 3A).

**FIG. 3.**
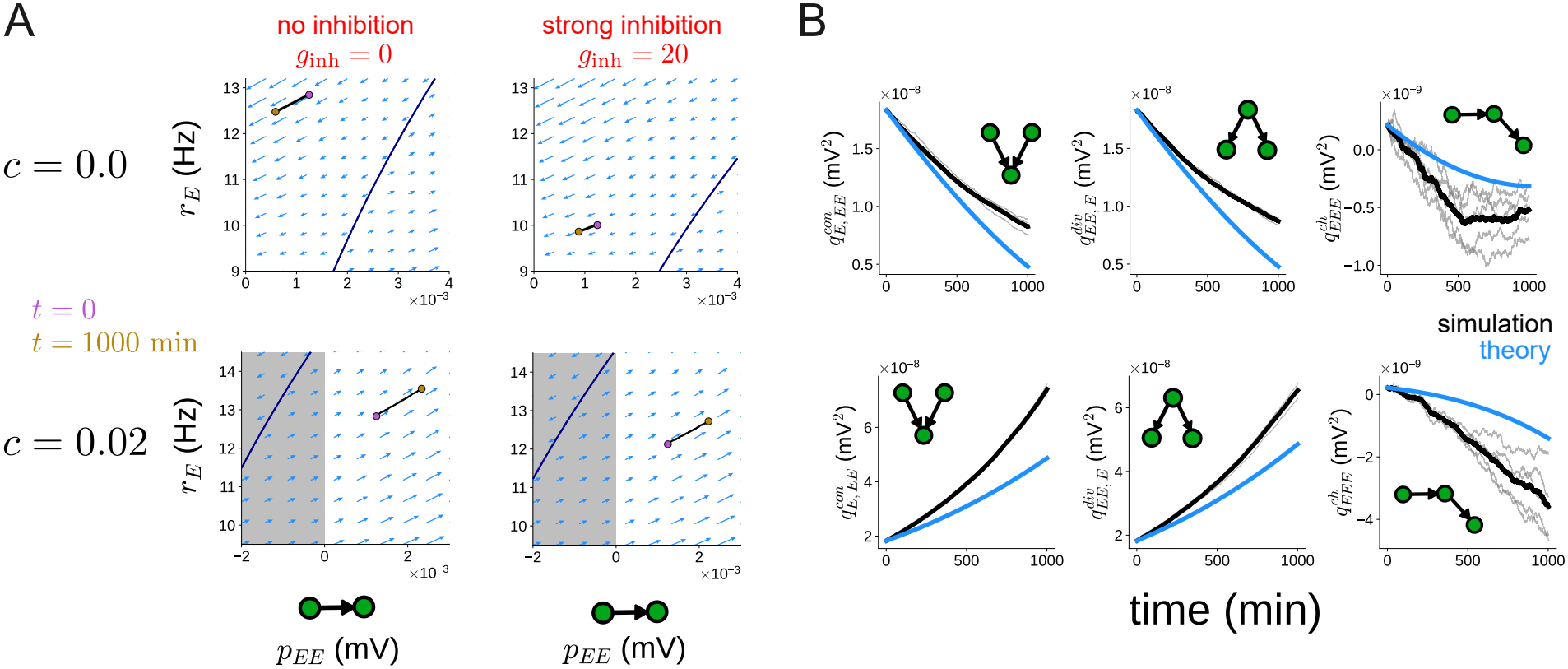
Low dimensional motif theory for E-I network with eSTDP and correlated stimuli (A) Joint dynamics of the population averaged excitatory firing rate *r*_*E*_ and the mean excitatory synaptic strength *p*_*EE*_ in networks with eSTDP and static inhibition. The first column is for a network with no inhibition *g*_inh_ = 0 and the second column for strong inhibition *g*_inh_ = 20 where *g*_inh_ is the ratio of the inhibitory/excitatory synaptic weights at initialization. The magenta dots show the initial conditions of simulations whose trajectories are shown for 5 different stimulus seeds (gray traces) and the average over stimulus seeds (black traces). The simulation seed noise is small enough here that the black trace covers the gray traces. The blue arrows denote the vector field and the dark blue curves denote the nullclines where 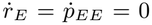, both evaluated from the theory with all other motif values frozen at their initial values. Gray regions denote the unphysical regions where the mean excitatory weight *p*_*EE*_ *<* 0. (B) Simulation v.s. theory for the 3 two-synapse dynamical motifs in an E-I network with eSTDP, receiving uncorrelated stimuli (*c* = 0.0, top) and correlated stimuli (*c* = 0.02, bottom). An Erdős–Rényi network was used here with the same motif strengths at initialization for both the *c* = 0 and *c* = 0.02 case. The simulation values in the plots (black/gray) are obtained from direct computation based on the motif definitions in Appendix B. The theory values (blue) were obtained via integration of the dynamical equations for the excitatory motifs in Appendix C. The strength of inhibition in (B) is *g*_inh_ = 4.

We also obtain the dynamics for the strengths of convergent (*con*), divergent (*div*), chain (*ch*), and reciprocal (*rec*) motifs over and above that which would be expected in an Erdős–Rényi network with mean synaptic strength *p*_*EE*_. The first three of these two-synapse motif variables are defined as:

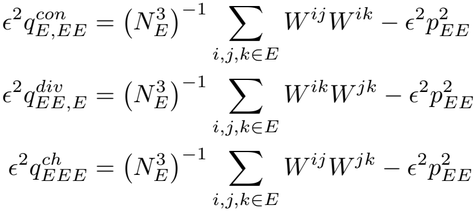

We follow a similar procedure as described above in differentiating these equations, substituting in the *E→ E* weight dynamics (Eq. 5), and expanding the cross-covariance and truncating it to obtain the dynamics. To leading order in *ϵ*, the dynamical equations for these 3 motif strengths are:

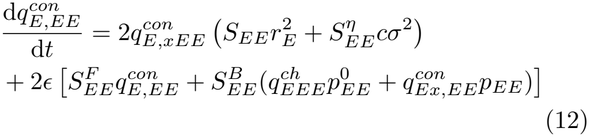

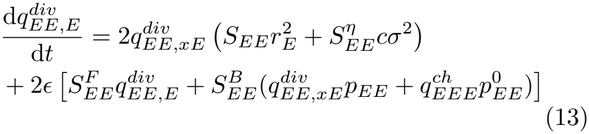

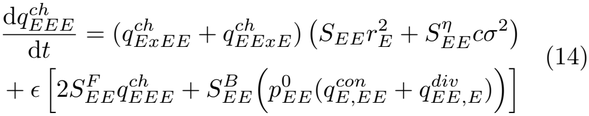

where 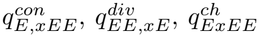, and 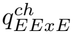 are auxiliary variables given by substituting one of the weights *W*^*ij*^ for the binary adjacency matrix *A*^*ij*^ in the summations. The full dynamical system for the motif variables is given in Appendix C. Note that the only way in which inhibition shapes the leading order dynamics of the two-synapse motifs in Eqs. 12-14 is indirectly through the *p*_*EE*_ variable whose dynamics have a dependence on the mean *I → E* weight *p*_*EI*_ . While the chain motif 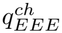 in Eq. 14 does not depend explicitly on *p*_*EE*_, it does depend on 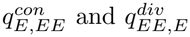 whose dynamics depend on *p*_*EE*_ in Eqs. 12 and 13. The motif equations are integrated for an E-I network with a moderate level of static inhibition in Fig. 3B. The top row of Fig. 3B shows the motif evolution in a network receiving uncorrelated stimuli, where all three motifs tend to negative values, corresponding to being underrepresented with respect to an independent network with the same mean synaptic strength. In the bottom row of Fig. 3B, the motif evolution in a network receiving correlated stimuli is shown. Interestingly, stimulus correlations cause the convergent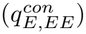 ) and divergent 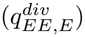 motifs to grow, but the chain motif 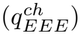 decays in either case. We will see later in Sec. II D 3 that chains can become potentiating in non-Erdős–Rényi networks with the same eSTDP rule by increasing the frequency of chain motifs.

The dynamics we observe in this section are consistent with what was been observed previously [9] for the same shaped eSTDP rule but in purely excitatory networks receiving uncorrelated white noise stimuli. In Ref. [9], the connection probability 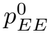 was modulated to shift the separatrix observed here along the *p*_*EE*_ dimension, whereas here we show that modulating the stimulus correlations *c* and inhibition strength *p*_*EI*_ can shift it, as well.

### D. Mean-field theory for motif dynamics in networks with eSTDP and iSTDP

The same procedure as was outlined in the previous section can be applied to the motif strengths involving inhibitory neurons in networks with both eSTDP and iSTDP. In this case, the cross-covariance expansion for *C*_*ij*_ with *i ∈ E* and *j ∈ I* becomes:

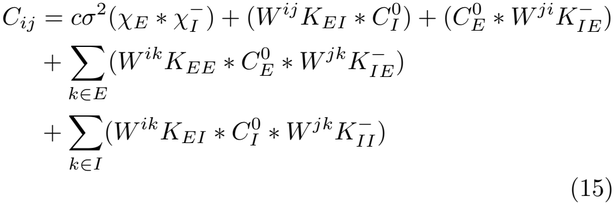

where we have suppressed the dependence on time lag *s*. Inserting the expansion of the spike train cross-covariance *C*_*ij*_ given by Eq. 15 into the time derivatives of the following motif definitions:

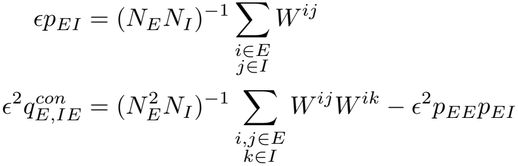

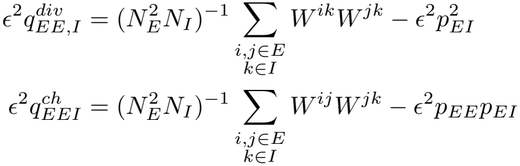

and following the steps outlined in the previous sections yields the leading order dynamics of the mean *I → E* weight *p*_*EI*_ and the two-synapse motifs 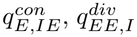, and 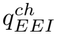 in networks with eSTDP and iSTDP:

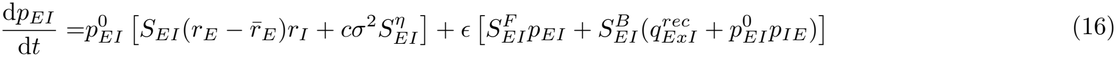

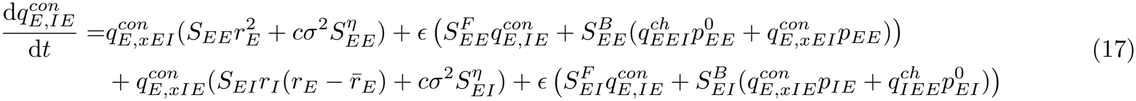

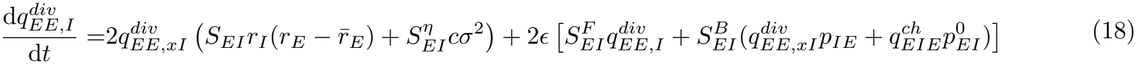

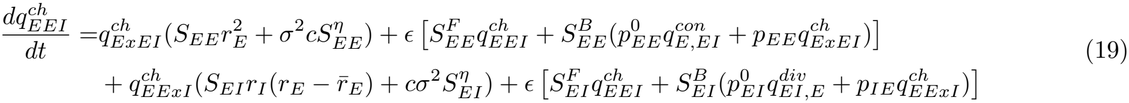

where 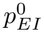 is the connection probability between *I* and *E* neurons and *S*_*EI*_ is the area under the iSTDP rule with target excitatory firing rate 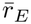. The 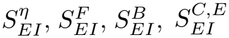, and 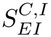 are the motif coefficients for the iSTDP rule (see Appendix D for their definitions). Following the same notation as in the previous section, 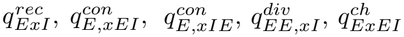, and 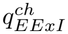 are conditioned motif variables representing the synaptic strengths in a motif, conditioned on whether they are part of that motif. For a full list of definitions of each of the one- and two-synapse motifs in an E-I network, see Appendix B. The dynamics for all 39 motifs that evolve under *E →E* and *I →E* plasticity have been derived and are listed in Appendix C. Finally, detailed derivations for a few select motifs are shown in Appendix E.

#### 1. Mean weight and firing rate dynamics

We start our analysis of the mean-field theory by focusing on the dynamics of mean synaptic weights and population firing rates. The leading order dynamics (neglecting *O*(*ϵ*) terms) of the mean synaptic weights under eSTDP and iSTDP are

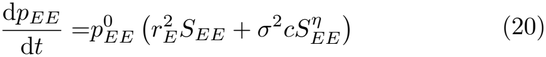

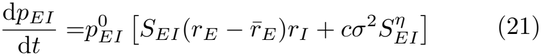

From Eq. 21, we have that 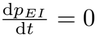 when

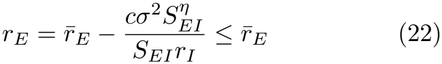

where the inequality is satisfied due to the non-negativity of all of the quantitie 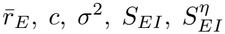, and *r*_*I*_ involved in this expression. The relation given by Eq. 22 has been derived elsewhere (Supporting Information of Ref. [10]) but studied only in the *c* = 0 case. Here, we let *c≥* 0 and find that the excitatory firing rate at which d*p*_*EI*_*/*d*t* = 0 is shifted below the target rate 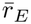 by an amount 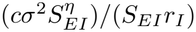 when stimulus correlations are present (*c >* 0). The effect of this is clear from the joint dynamics of (*r*_*E*_, *p*_*EI*_ ) depicted in Fig. 4 for both *c* = 0 and *c >* 0. When *c* = 0, the nullcline for *p*_*EI*_ lies at a higher value of *r*_*E*_ than the nullcline for *r*_*E*_, which is also the region of phase space where our network was initialized. This results in *r*_*E*_ dynamics that cross 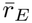 and subsequently flip the sign of 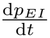 as the network settles to a quasi-steady excitatory firing rate. When *c* = 0.02 *>* 0, the *p*_*EI*_ nullcline sits at a value of *r*_*E*_ that is lower than the target rate 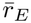, as is evident from Eq. 22. This shift in the *p*_*EI*_ nullcline due to *c >* 0.02 results in networks that are initialized with 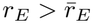 to exhibit monotonic trends of *r*_*E*_ toward 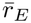 without a reversal of *p*_*EI*_, as is present in the *c* = 0 case. Instead, once *r*_*E*_ falls within a close neighborhood of its nullcline, it slowly drifts upward due to an increasing *p*_*EE*_.

**FIG. 4.**
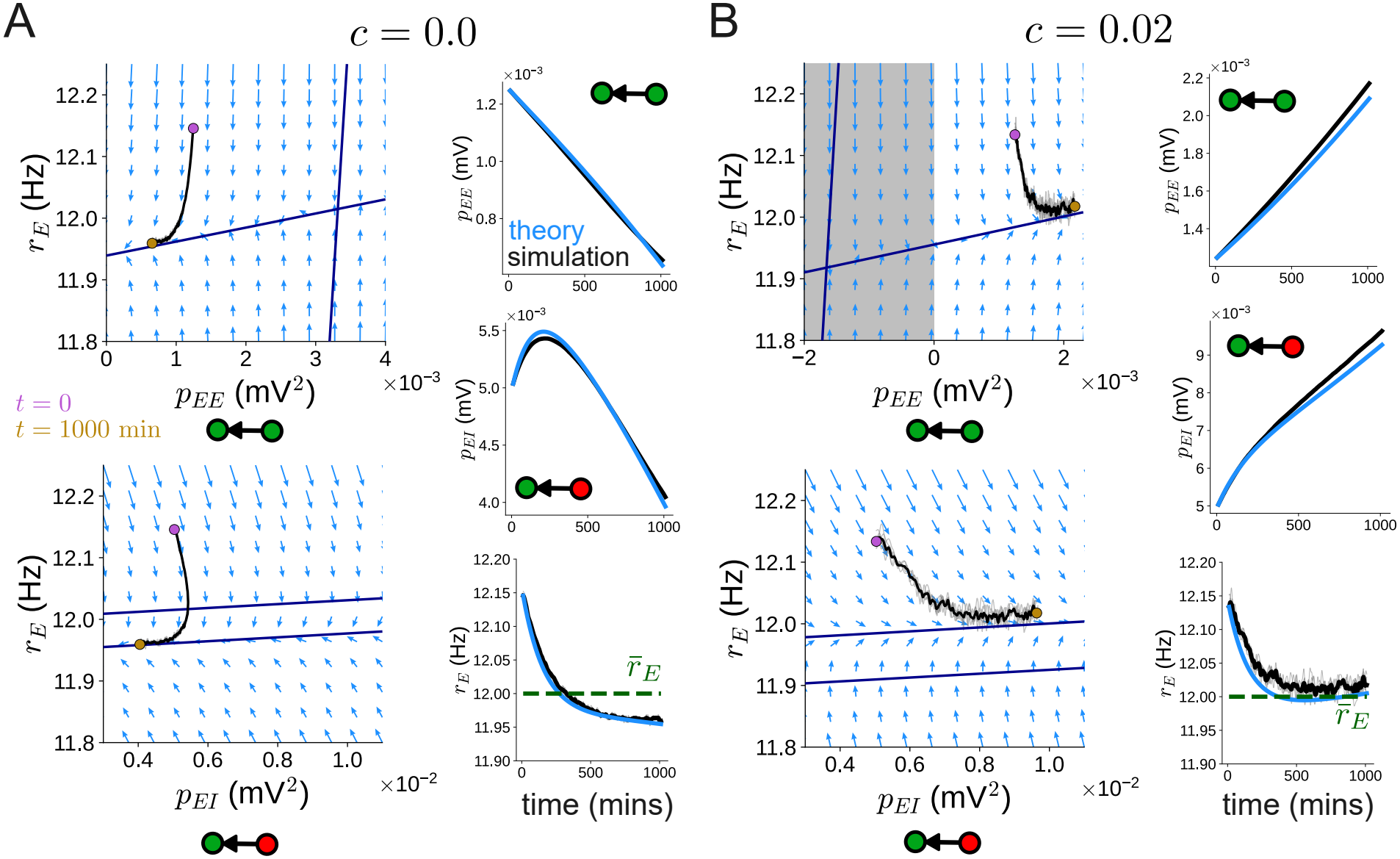
Firing rate and mean weight dynamics for Erdős–Rényi network with (B) and without (A) stimulus correlations. In the vector field plots, the dark blue traces denote the nullclines. The magenta dot denotes the initial motif value at *t* = 0 and the orange dot denotes the value at *t* = 1000 minutes, averaged over stimulus seeds. The gray traces are the numerical values of the motif strengths for each of the 5 stimulus seeds (computed from the motif definitions in Appendix B), the black trace is the average numerical value over stimulus seeds, and the blue theory curves come from numerically integrating the dynamical system described in Appendix C, which is obtained using the theory described here. The dashed green line in the time series plots for the excitatory firing rate *r*_*E*_ denote the target firing rate 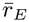 of the homeostatic iSTDP rule.

From Eq. 20, we have that 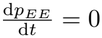 when the stimulus correlation *c* has the value

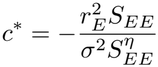

For the depression-dominated eSTDP rule we study here, defined by 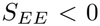, we also have that 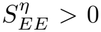. With these values and *r*_*E*_ *≈* 12 Hz and *σ* = 4 mV, this threshold stimulus correlation is *c*^*\**^ *≈* 0.01. We show the dynamics of *p*_*EE*_ for networks receiving stimuli of correlation *c < c*^*\**^ and *c > c*^*\**^ in Fig. 4A and Fig. 4B, respectively, where it is clear that 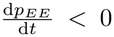 in the *c < c*^*\**^ case and 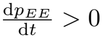 in the *c > c*^*\**^ case. Thus, in networks with depression-dominated eSTDP rules and homeostatic iSTDP, the mean synaptic strengths *p*_*EE*_ and *p*_*EI*_ tend to zero (both depress) when stimuli are uncorrelated but potentiate to maximum when stimuli are spatially correlated. We will see in the next section how this dichotomy of dynamics modulated by stimulus correlations is also present in the two-synapse motifs.

#### 2. Two-synapse motif dynamics

It is clear from Fig. 4 that the homeostatic component of the iSTDP rule brings the excitatory firing rate *r*_*E*_ within a small neighborhood of its target 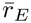 before the dynamics of *r*_*E*_ remain somewhat steady; this occurs whether stimuli are uncorrelated (*c* = 0, Fig. 4A) or correlated (*c* = 0.02, Fig. 4B). Past studies [10, 12] have taken the iSTDP rule to be of magnitude *S*_*EI*_ *∼O*(1*/ϵ*) and eSTDP to have magnitude *S*_*EE*_ *∼O*(*ϵ*), allowing for a simplification of the dynamics of *p*_*EI*_ that discard higher-order contributions from two-synapse motifs (*O*(*ϵ*) terms in Eq. 16) and treat the dynamics of inhibitory motifs as quasi-steady on the timescale of eSTDP. We instead take *S*_*EI*_ *∼O*(*ϵ*) here, which makes the higher-order terms in the evolution equations for *p*_*EI*_ non-negligible. Our assumption of slow iSTDP is also substantiated from experimental evidence in auditory cortex showing that plastic inhibitory weights stabilize after tens of minutes and not instantaneously [40, 41].

Even with slow iSTDP *S*_*EI*_ *∼O*(*ϵ*), when 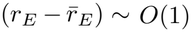 the terms containing 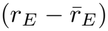 in the evolution of motifs involving inhibitory synapses dominate the other terms. Due to the rapid changes in **W** and *r*_*E*_ during this initial period, there is also significant drift in the population-averaged linear responses *χ*_*E*_ and *χ*_*I*_ which are used to compute the motif coefficients. When there are no stimulus correlations (*c* = 0), the drift in the motif coefficients and change in sign of 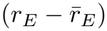 is enough to reverse the dynamics for some of the two-synapse motifs. This is evident in Fig. 5A, where we plot the dynamics of the excitatory reciprocal (*rec*) and open chain (*op*) motifs:

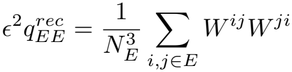

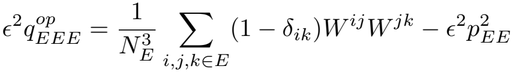

and the excitatory-inhibitory reciprocal and open chain motifs:

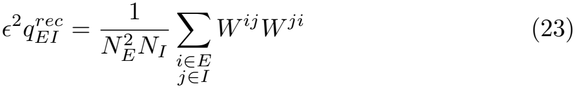

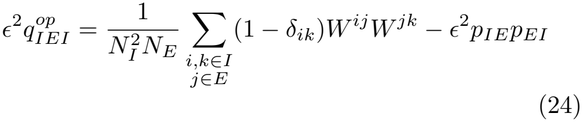

where *δ*_*ik*_ is the Kronecker delta. For uncorrelated stimuli *c* = 0, the initial transient dynamics of 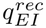 potentiate before depressing toward 0 in the long term. The excitatory reciprocal motif 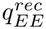 displays no such reversal (since its growth is proportional to *r*_*E*_ and not 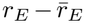) and instead trends negative for all *t* when *c* = 0. On the other hand, the open chain motifs 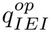 and 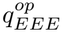 trend in a positive direction for the duration of the run when *c* = 0. The presence of stimulus correlations *c >* 0 reversed this trend (*c* = 0.02, Fig. 5B) and also stabilized the vector fields leading to more uniform dynamics in time. Overall, these results indicate that the growth of open chains 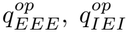 is promoted by uncorrelated stimuli at the expense of the depression of reciprocal loops 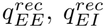, When stimuli are correlated, the reciprocal loops grow at the expense of the depression of open chains. This qualitative result concerning long-term motif dynamics is true whether we are talking about excitatory or inhibitory motifs, although the distinct learning rules have an effect on the global structure of the vector fields and nullclines. For example, in the correlated stimulus case (*c* = 0.02, Fig. 5B, left), the excitatory motifs evolve without bound and are only capped by the maximum weight 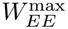. Due to the homeostatic component of the iSTDP rule however, the inhibitory motifs in the same correlated stimulus case are bounded by a stable fixed point, defined by the intersection of the nullclines in the 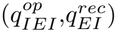 plane (intersection of the blue lines in the right vector field of Fig. 5B).

**FIG. 5.**
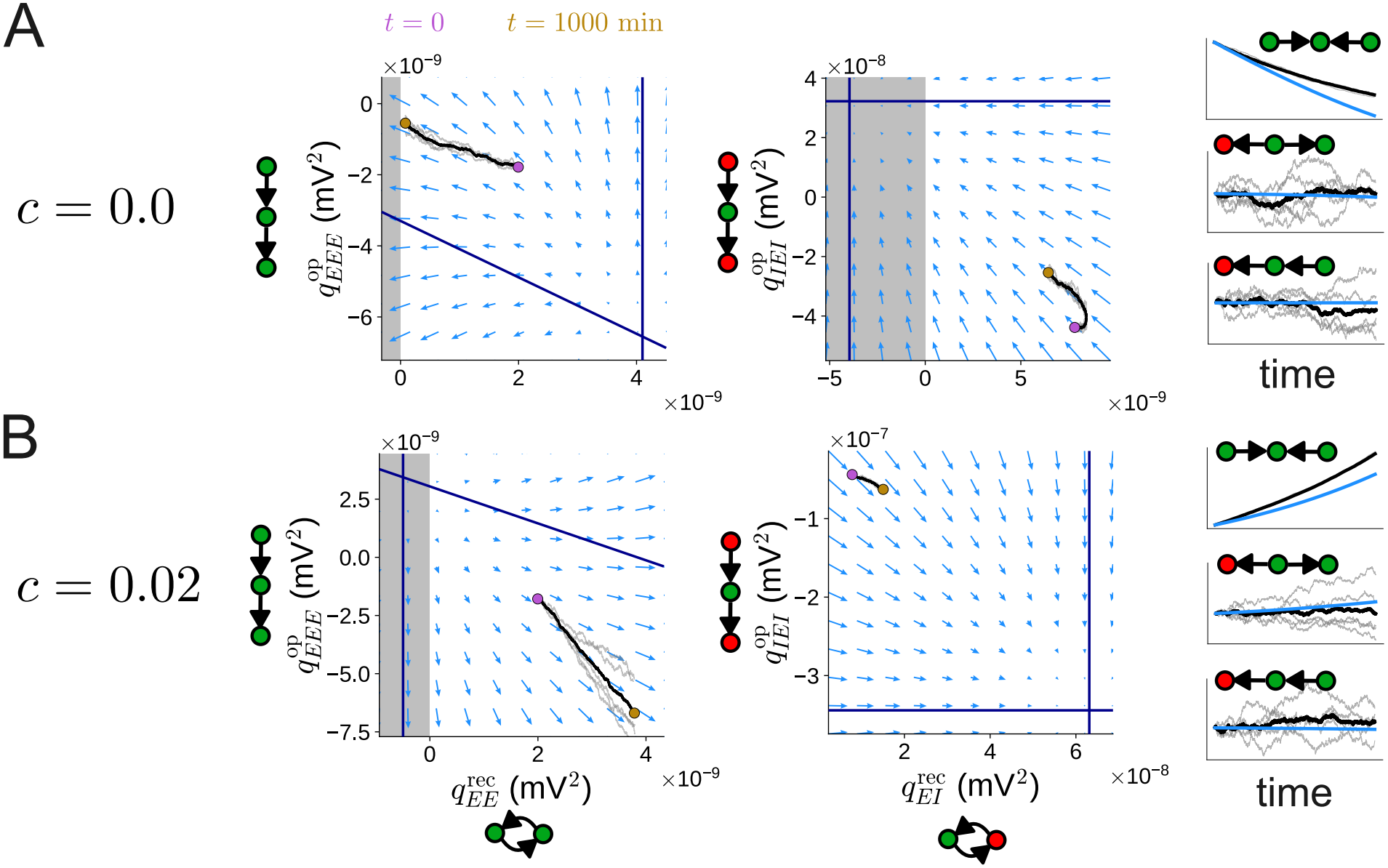
Joint dynamics of reciprocal and open chain motifs in an Erdős–Rényi network for *c* = 0.0 (A) and *c* = 0.02 (B). Gray regions denote unphysical regions where *q*^*rec*^ < 0. Time series plots on the right show the concurrent dynamics of 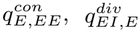, and 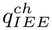 from top to bottom. Simulation values for each of the 5 random stimulus seeds are in gray, with the average in black. The theory is shown in blue. The vector field arrows and nullclines are evaluated with all other motif variables and population-averaged firing rates fixed at their time-averaged values over their theoretical trajectories.

In the Erdős–Rényi (ER) network used here, the mean evolutions of 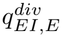 and 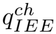 are negligible compared to their variance (time series plots on the right of Fig. 5), due to the fact that only one of their synapses is plastic (the *E →E* one) and the frequencies of those motifs are low in ER networks. We next examine the dynamics of motifs in networks with more realistic motif frequency distributions.

#### 3. Motif dynamics in non-Erdős–Rényi networks

In Figs. 3-5, the adjacency matrix for the networks studied were Erdős–Rényi with *A*^*ij*^*∼* Bernoulli(*p*_*conn*_). However, there have been connectome studies demonstrating significant deviations from Erdős–Rényi network structure in rat visual cortex [46] and Drosophila whole brain [36], among others. To investigate how more biologically-realistic structure in the adjacency matrix affects motif dynamics with eSTDP and iSTDP, we utilize the SONET algorithm [42, 47] and publicly available connectome data from Drosophila whole brain [48, 49] to construct adjacency matrices with realistic distributions [36, 46] of convergent, divergent, chain, and reciprocal motifs.

In Fig. 6, we compare simulation to theory for 4 different networks, focusing on the 2-synapse motifs 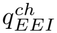 and 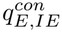 that involve both *E → E* and *I → E* plasticity. The leading order dynamics of these motifs are

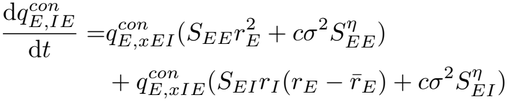

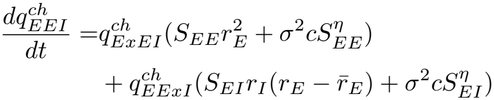

where the dynamics of the conditioned convergent motifs 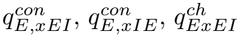, and 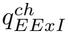 are given in Appendix C and the motif frequencies are given by

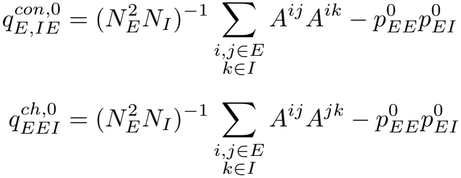

**FIG. 6.**
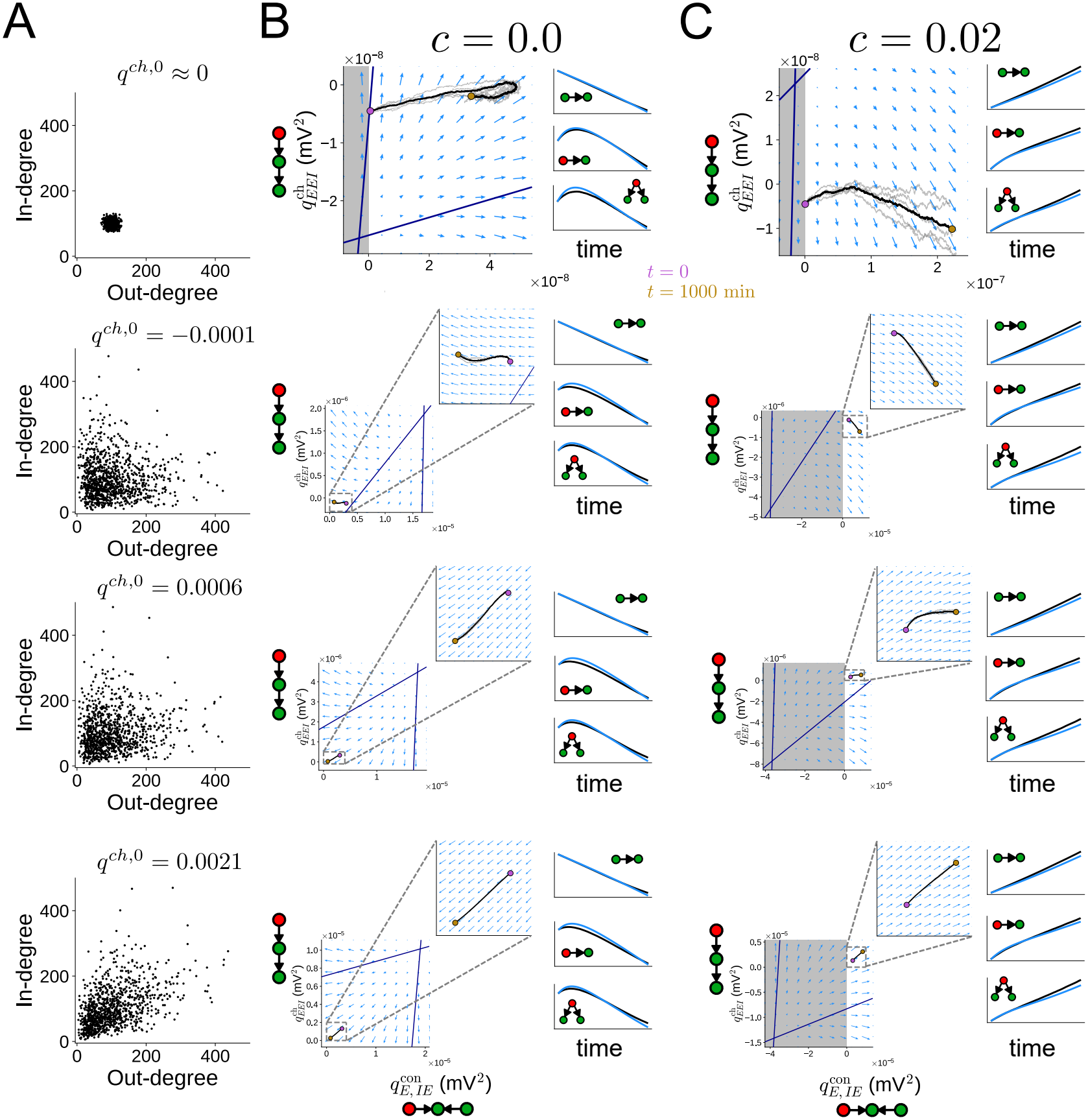
Demonstration of the theory in Erdős–Rényi (top row) and non-Erdős–Rényi networks (bottom three rows) with both eSTDP and iSTDP for the two triplet motifs that have both types of plastic synapses (*E → E* and *I → E*). (A) Degree distributions of the 4 different networks studied in each row (B) Vector fields in the 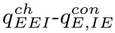 plane for an Erdős–Rényi network (1st row) a SONET network with chain frequency *q*^*ch*,0^ = *−*0.0001 (2nd row) *q*^*ch*,0^ = 0.0006 (3rd row) and *q*^*ch*,0^ = 0.0021 (4th row). Time series plots to the right of the vector fields show simultaneous evolution of *p*_*EE*_, *p*_*EI*_, and *q*_*EE,I*_^*div*^ with theory in blue. Simulation values are shown in gray over 5 independent white noise stimulus realizations, the average of which is shown in black. (C) same as (B) but for stimulus correlation *c* = 0.02. For a complete list of motif frequency statistics for the networks here, see Table IV. Vector fields are derived from motif coefficients averaged over simulation time.

The signs of these motif frequencies relative to an Erdős–Rényi (ER) network affect the signs of the dynamics of the conditioned motifs 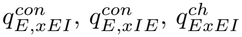, and 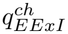 which in turn feed into the dynamics of 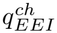 and 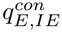. In the SONET networks of Fig. 6, the network-wide frequencies of the convergent, divergent, and reciprocal motifs 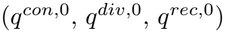 are kept positive while the chain frequency 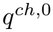 is modulated from negative to positive values. From Fig. 6, it is clear that flipping the sign of the chain motif frequency also flips the sign of the long-term dynamics for 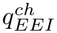, for networks initialized at the same point in the phase plane (compare the direction of 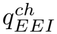 dynamics in 2nd and 3rd row of Fig. 6). The long-term dynamics of 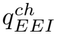 and 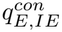 also depend on the presence of stimulus correlations. For the network with *q*^*ch*,0^ *<* 0 receiving uncorrelated stimuli *c* = 0, the chain motif 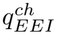 tends to values overrepresented with respect to an ER network, whereas the convergent motif 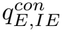 tends to values that are underrepresented with respect to an ER network. Thus, although this network is initialized with fewer chain motifs than in an ER network, plasticity strengthens the existing chain motifs over and above what would be expected in an ER network, when stimuli are uncorrelated (*c* = 0.0). When the stimuli are correlated (*c* = 0.02), the network with *q*^*ch*,0^ *<* 0 displays a weakening of the chain motif 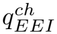 and a strengthening of the convergent motif 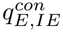 with respect to an ER network. Comparing only the dynamics of the convergent motif 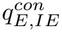 for the uncorrelated (Fig. 6B) and correlated stimulus (Fig. 6C) cases, it is clear that for each network tested, the convergent motif 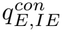 is weakened when stimuli are uncorrelated and strengthened when stimuli are correlated. In fact, the same is true for the chain motif 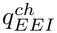 when its frequency is positive (*q*^*ch*,0^ = 0.0005 and *q*^*ch*,0^ = 0.002 in the bottom two rows of Fig. 6). We note that the bottom row of Fig. 6 corresponds to a SONET network with the same two-synapse motif probabilities (*α*_*rec*_, *α*_*con*_, *α*_*div*_, *α*_*ch*_) = (3.0, 0.4, 0.3, 0.2) as observed in rat visual cortex by Song et al. [46]. The vector field plots in this row thus correspond to predictions for the evolution of these motifs in a network with both eSTDP and iSTDP, depending on their initial state. The trajectories shown are specific predictions for the networks motif dynamics when initialized in a state where excitation and inhibition are balanced (see parameter values for *J*_*EE*_, *J*_*EI*_, *J*_*IE*_, *J*_*II*_ in Table III).

In addition to SONET networks mimicking the topological structure of mammalian cortex, we also tested our motif theory on a network with an adjacency matrix taken directly from the central complex of *Drosophila melanogaster*. Although there is currently no evidence that STDP occurs in the central complex, this brain region is known to be involved in place learning and spatial memory [50]. In regards to our present study, the advantage of the Flywire Connectome dataset [48, 49] over the rat visual cortex connectome [46] is that the cell types of the neurons were identified in the former dataset. This allows us to separate connections into that of excitatory and inhibitory neurons and study what effect a realistic distribution of cell type specific motif frequencies has on the resulting dynamics under eSTDP and iSTDP. For methodological details on how we constructed the central complex network from the whole brain dataset, see Section IV B.

The distribution of cell-type specific connection probabilities and motif frequencies for the central complex network is shown in the barplot of Fig. 7A. A subset of the full network of *N*_*E*_ = 1338 excitatory neurons and *N*_*I*_ = 940 inhibitory neurons is visualized in Fig. 7B. We note that almost all of the motif frequencies are greater than expected in an Erdős–Rényi network, with the exception of the chain motif 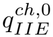.

**FIG. 7.**
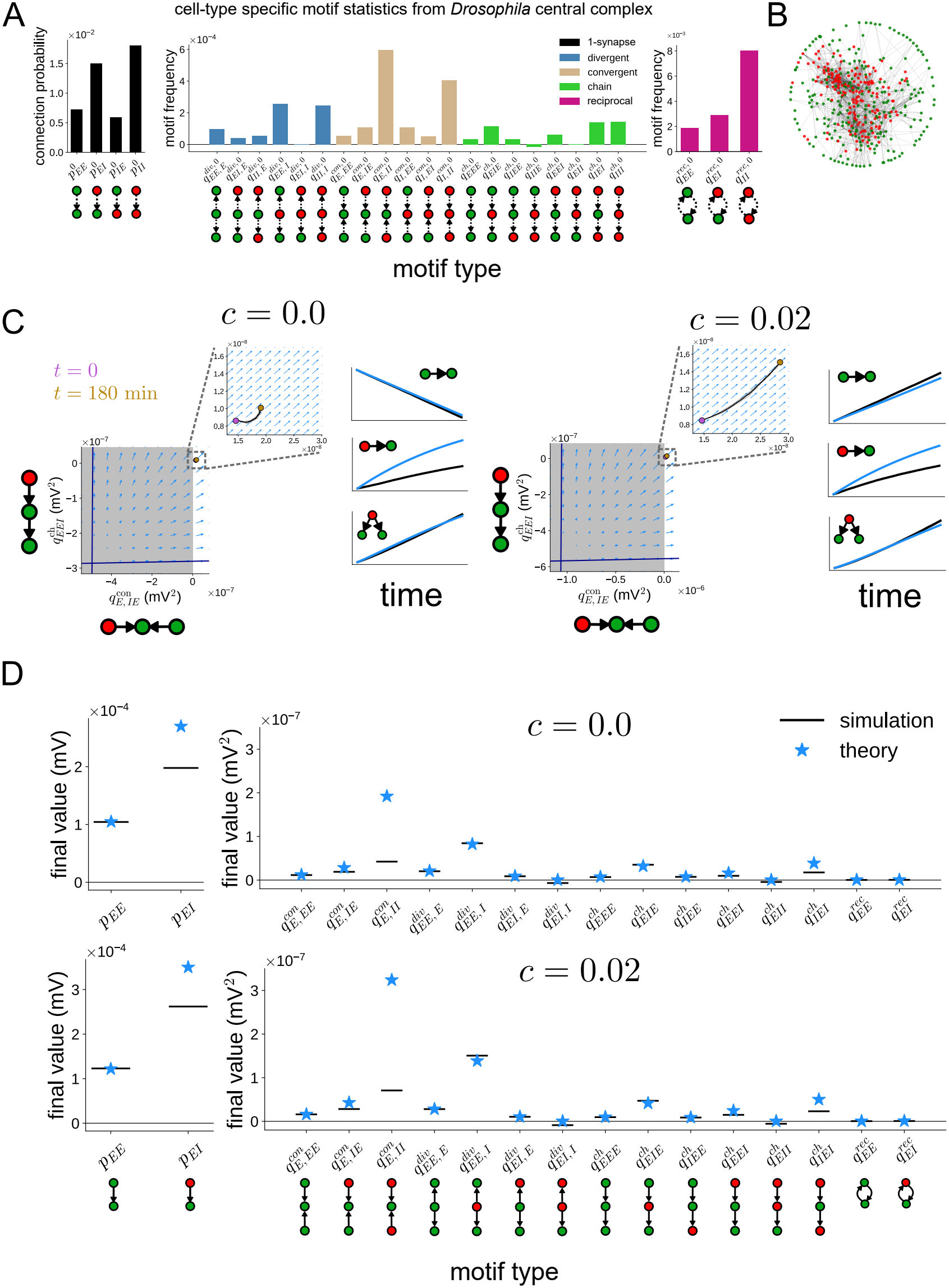
(A) Cell-type specific motif frequencies observed in the central complex of *Drosophila melanogaster*, which are computed from the Flywire Connectome dataset [48, 49] using the motif frequency definitions in Appendix B. A full list of the numerical values of each of these motifs is provided in Table V. (B) A visualization of a random 400 neuron subset of the full *N* = 2278 network (*N*_*E*_ = 1338, *N*_*I*_ = 940) toplogy. Neurons are positioned via the Fruchterman-Reingold force-directed algorithm. Excitatory neurons are colored green and inhibitory neurons red. (C) Vector fields in the 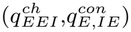 plane and corresponding time series for *p*_*EE*_, *p*_*EI*_, and 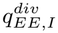 for the central complex network receiving uncorrelated white noise stimuli (*c* = 0.0, left) and correlated stimuli (*c* = 0.02, right). Gray traces denote simulation values for each stimulus seed, the black trace is the average over the 5 stimulus seeds, and the blue curves are computed from the theory. (D) Comparison of simulation and theory across all dynamical motifs in the central complex network under *E → E* and *I → E* plasticity receiving uncorrelated (top, *c* = 0.0) and correlated (bottom, *c* = 0.02) stimuli. Trajectories in (C) and final values in (D) result from 180 minutes of plasticity.

We ran simulations of the central complex network with the same eSTDP and iSTDP rules used in the previous sections and compared it to the predictions of the motif theory. In networks receiving uncorrelated stimuli, several of the motif types that we observed to depress in the Erdős–Rényi and SONET networks of previous sections now potentiate in the central complex network. This is due to the presence of strong over-representations of many of the cell-type specific motif frequencies, which appear as multiplicative factors in the leading order terms of the motif dynamics. As an example of this, we show the dynamics of the two-synapse motifs 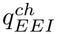 and 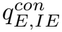 in Fig. 7C for networks receiving uncorrelated (*c* = 0.0) and correlated (*c* = 0.02) stimuli. In either case, the dynamics of both motifs are potentiating, although stimulus correlations speed up the potentiation. The mean inhibitory synaptic strength *p*_*EI*_ and the divergent motif 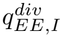 also potentiate in either case. The mean excitatory weight *p*_*EE*_ is affected by stimulus correlations in this network in the same way as it is in the Erdős–Rényi and SONET networks before: uncorrelated stimuli lead to depression and correlated stimuli lead to potentiation.

The ability of the theory to predict the motif evolution in the central complex network is shown in the plots of Fig. 7D across all of the plastic motif types in the network. Almost all of the motif strengths are predicted quite well by the theory, with notable deviations for the mean inhibitory weight *p*_*EI*_ and the convergent motif 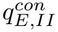. Since both of these motifs are driven exclusively by the homeostatic iSTDP rule, they depend strongly on the firing rates of the neurons. The large deviations of the theory from the simulations for these motif types are likely due to heterogeneity in the firing rates of this network, which are collapsed to single population-averaged firing rates *r*_*E*_ for the excitatory neurons and *r*_*I*_ for the inhibitory neurons in the theory. This heterogeneity in the firing rates results from the sparseness of the network (*∼*1% connection probability) and the strong heterogeneity of the degree distributions. Even so, our mean-field theory for motif evolution in eSTDP+iSTDP networks performs surprisingly well for this biologically-realistic circuit receiving correlated stimuli.

### E. Local information transfer modulated by eSTDP+iSTDP

We sought to investigate whether the stimulus correlation-dependent anatomical changes in motif strengths we observed and analyzed using a mean-field theory in the previous sections would subsequently reshape the local computations occurring at these motifs. We focus on the mixed convergent motif 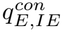 which involves both plasticity types and provides a substrate for multivariate computation (2 sources, 1 target). One information-based metric for quantifying such multivariate computation is the Partial Information Decomposition (PID) [51, 52], which we perform on the convergent motifs in a large recurrent network before and after plasticity (full details provided in Section IV). A schematic outlining the method is shown on the top of Fig. 8A. In short, the joint transfer entropy is decomposed into 4 non-overlapping components describing the synergistic, redundant, and unique components of the information transfer from the sources to the target.

**FIG. 8.**
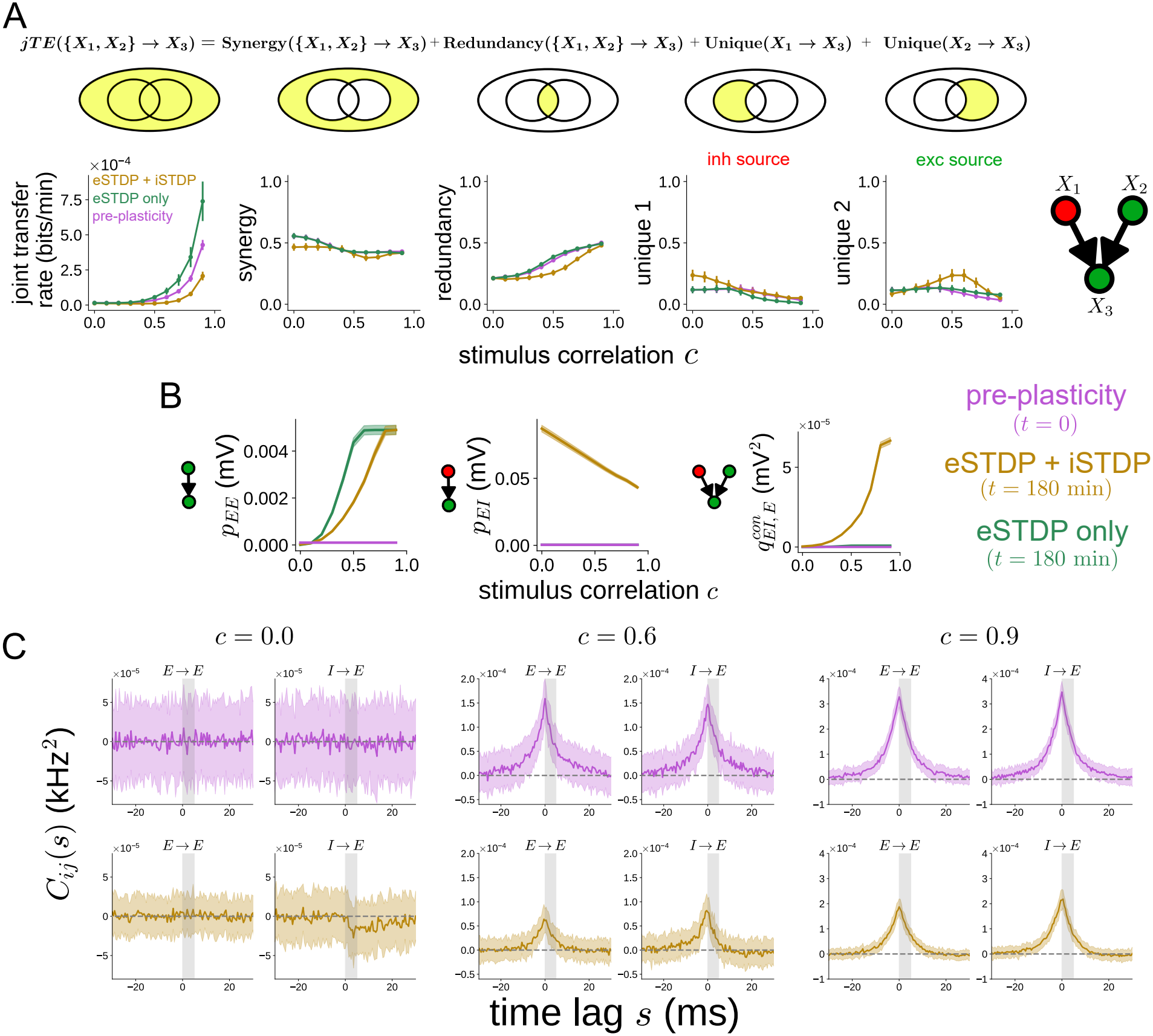
Local information transfer in the convergent motifs of a large recurrent network. (A) A schematic of the Partial Information Decomposition (PID) method used here to separate the joint transfer entropy *jTE*( *{X*_1_, *X*_2_*} → X*_3_) into 4 nonoverlapping components (top). The total joint transfer and normalized PID atoms for the convergent motifs with an *E → E* synapse and an *I → E* synapse in networks before and after 3 hours of plasticity, as a function of the stimulus correlation (bottom). (B) Anatomical strengths of the mean excitatory weight *p*_*EE*_ (left), the mean inhibitory weight *p*_*EI*_ (middle), and the convergent motif 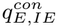 which we perform the PID on in (A). As networks are initialized in a weak-coupling regime, the pre-plasticity networks have anatomical strengths very close to zero. (C) Spike train cross-covariances for 50 randomly chosen *E → E* and *I → E* synapses, before (magenta) and after (orange) eSTDP+iSTDP for three different levels of the stimulus correlation *c*. The shaded gray rectangles denote the time delay within which the PID is computed in (A).

To see what the combined effect of STDP and stimulus correlations have on local computation, we calculate the information transfer of the convergent motifs in a recurrent network before and after plasticity. Compared to the pre-plasticity networks, the joint transfer rate of 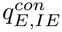 motifs in networks with only eSTDP is significantly higher than in the other two networks at high values of the stimulus correlation *c*. However, given the fact that our STDP networks exhibit a drift in the population firing rates (see Figs. 3 and 4), we tested whether the changes in information transfer were simply an artifact of the changes in firing rates due to plasticity. In Appendix Fig. 12, we perform the same PID analysis on a Poisson surrogate model that preserves the marginal firing rates of the network but removes pairwise interactions by removing all recurrent connectivity. Since the joint transfer is only negligibly higher in the eSTDP-only Poisson surrogate compared to pre-plasticity, it is clear that excitatory plasticity in these convergent motifs increases overall information transfer more so than would be expected due to the higher firing rates, alone. Additionally, the reduction in joint information transfer observed in the real networks after eSTDP+iSTDP at high *c* in Fig. 8A is negligible in the Poisson surrogate model in Appendix Fig. 12C. Overall, the changes in joint transfer mediated by eSTDP and iSTDP at high stimulus correlation values cannot be accounted for by the changes in firing rates of the network induced by plasticity.

We next note that the synergy is reduced in the convergent motifs of networks with both eSTDP and iSTDP, whereas eSTDP by itself does not appear to affect synergy at all. The magnitude of synergy reduction observed in the eSTDP+iSTDP networks of Fig. 8A is similar to that observed in the Poisson surrogate network of Appendix Fig. 12C, suggesting that these modulations in synergy due to plasticity can mostly be explained by the changes in firing rates. Since synergy quantifies the amount of transfer based exclusively on the joint state of the sources, it is possible that significant changes in synergy due to plasticity may require higher-order STDP kernels than used here, such as triplet STDP rules [53, 54] heterosynaptic plasticity [55], or three-factor rules [56]. The STDP rules considered here only modulate weights depending on pairwise interactions, and thus their ability to shape synergistic computation involving three neurons appears limited. However, the significant reduction in redundancy in the convergent motifs of networks with eSTDP+iSTDP receiving stimuli with moderate correlations (Fig. 8A, orange curve middle panel) cannot be explained by the firing rates alone (compare to Appendix Fig. 12C). In networks with only eSTDP, redundant information is slightly increased at moderate stimulus correlation levels. Overall, these results suggest a novel computational role for eSTDP+iSTDP whereby local redundant information transfer in the network is reduced by plasticity.

In networks that have evolved with eSTDP+iSTDP, the stimulus correlation level *c* at which unique information transfer peaks is different for the excitatory v.s. the inhibitory neurons. Inhibitory neurons process unique information optimally at *c* = 0 whereas the peak for excitatory neurons is around *c* = 0.6 (orange traces in Fig. 8A). This non-monotonicity in the information with respect to *c* does not appear to be cleanly explained by the final anatomical strengths of the corresponding motifs after plasticity (Fig. 8B). Instead, this effect is related to the way in which eSTDP v.s. iSTDP reshape the spike train cross covariances *C*_*ij*_ as a function of stimulus correlation (Fig. 8C). For a given stimulus correlation level *c*, the *E → E* unique information and the *I → E* unique information before plasticity are practically identical to each other (Fig. 8A, magenta traces in unique 1 and unique 2) because the network is very weakly coupled at initialization and interactions are dominated by stimulus correlations. Since the networks are initialized at an excitatory firing rate *r*_*E*_ above the target rate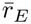, the homeostatic nature of the iSTDP rule potentiates inhibitory synapses to bring *r*_*E*_ close to 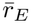 (via the *d*_*EI*_ update in Eq. 2 that is independent of pairwise spiking), even when stimulus correlations are low (orange post-plasticity *C*_*ij*_ trace for *I → E* panel, *c* = 0 in Fig. 8C). This is associated with an increase in the unique information transfer of the inhibitory source in Fig. 8A at *c* = 0, especially when compared to the negligible change in unique transfer of the excitatory source at *c* = 0, as the eSTDP rule exclusively depends on pairwise spiking. At an intermediate value of the stimulus correlation (*c* = 0.6, middle panel of Fig. 8C), the *I → E* and *E → E* cross-covariances are both reduced by plasticity but become distinct in their shapes. While the *E → E* cross-covariance remains rather after plasticity, the *I → E* cross-covariance exhibits reduced post-synaptic spiking for positive time lags *s >* 0. This uniqueness of the cross-covariances with respect to each other results in high unique information transfer of the excitatory sources and low unique transfer for the inhibitory sources, at *c* = 0.6. At high stimulus correlation levels (*c* = 0.9), both *E → E* and *I → E* cross-covariances before and after plasticity are dominated by commmon input and are similar to each other, resulting in low unique information for both. All in all, eSTDP+iSTDP appears to result in specializations of inhibitory v.s. excitatory neuron unique transfer at distinct levels of stimulus correlation. We also computed the information transfer in the chain and divergent motifs before and after plasticity, shown in Appendix Fig. 13, and did not find any notable non-monotonic trends with respect to stimulus correlation *c* as we did for the convergent motifs.

## F. Global network properties modulated by eSTDP+iSTDP

Motivated by previous work demonstrating a predictive relationship between the strengths of local connectivity motifs and global dimensionality of a network’s response [57], we investigated whether the STDP-mediated changes in the anatomical strengths of motifs and their resulting local computations would also have an effect on global properties and computations of the network. Consistent with classical results [31], we show in Fig. 9A that the irregularity of the network’s spiking is increased from eSTDP+iSTDP across stimulus correlation values. In networks with only eSTDP, the irregularity is still increased but at the cost of slightly reduced dimensionality in response to correlated input, as seen in Fig. 9B. In contrast to the eSTDP only case, networks that evolved with both eSTDP and iSTDP show increases in their response dimensionality at stimulus correlations *c >* 0.1 and reductions in dimensionality at correlations *c ≤* 0.1. The significant change in dimensionality for eSTDP+iSTDP networks relative to the change in eSTDP-only networks is likely due to the faster speed and decorrelating nature of the iSTDP rule.

**FIG. 9.**
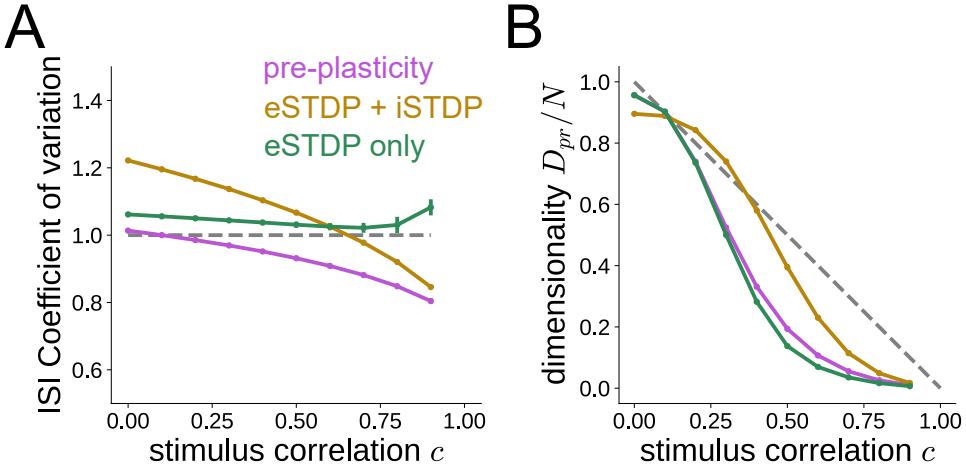
Global network state is modulated by eSTDP+iSTDP in a stimulus-dependent way. (A) Coefficient of variation of the network’s interspike interval (ISI) distributions before and after 3 hours of plasticity. Dashed gray line denotes CV=1, the value corresponding to the irregularity of a Poisson process. (B) Participation ratio *D*_*pr*_ normalized by the network size *N*, before and after 3 hours of plasticity. Gray dashed line denotes a negative identity linear relationship between network response dimensionality and stimulus correlation level. In both (A) and (B), error bars denote the standard deviation of these measures over (4 network seeds)*×*(5 stimulus seeds)=20 random seeds.

High dimensionality in a network’s response has previously been attributed to better linear separability [58] and has recently been shown to increase with neural heterogeneity in spiking networks, modifying their computational capabilities [59]. We therefore sought to investigate whether the stimulus correlation-dependent shifts in the response dimensionality mediated by plasticity we observe in Fig. 9B would result in changes of the ability of the network to perform biologically-relevant computational tasks.

The first task we tested was a continuous reconstruction of a time-dependent stimulus (Fig. 10A). In this framework, we took the networks that evolved with plasticity at different levels of white noise stimulus correlation, froze their synaptic weights, and replaced their common white noise input *ξ*^*C*^ with a deterministic sum-of-sines input. This signal was then reconstructed based on the filtered synaptic currents of the network that resulted from this stimulus. We did not remove the private independent white noise inputs *ξ*^*i*^ to the neurons during this procedure. Importantly, we chose amplitudes for the sum-of-sines stimulus that are of the same magnitude as the variance of the white noise inputs, so that the reconstruction task was not trivial. For details regarding the sum-of-sines decoding analysis, see Sec. IV E. The mean-squared error between the true stimulus and reconstructed stimulus are shown in Fig. 10A for the network before plasticity, after eSTDP only, and after eSTDP+iSTDP. By presenting the same sum-of-sines stimulus multiple times throughout the decoding analysis with different random seeds for the white noise stimulus component, we were also able to estimate the total dimensionality as well as the signal and noise dimensionality [60, 61] of the spiking network’s response. Overall, networks whose weights were shaped only by eSTDP performed the same or worse on this stimulus reconstruction task compared to the networks before plasticity, whereas networks whose weights evolved from eSTDP+iSTDP exhibited lower reconstruction error. The same eSTDP+iSTDP networks that performed the best in terms of MSE, also have higher signal dimensionality and lower noise dimensionality than the pre-plasticity and eSTDP only networks. Overall, eSTDP+iSTDP appears to re-organize network dynamics favorably by increasing computational capacity in the context of time-dependent stimulus encoding in the face of noise. Example spiking activity and reconstructions of the sum-of-sines stimulus during this computational task are shown in Appendix Fig 14.

**FIG. 10.**
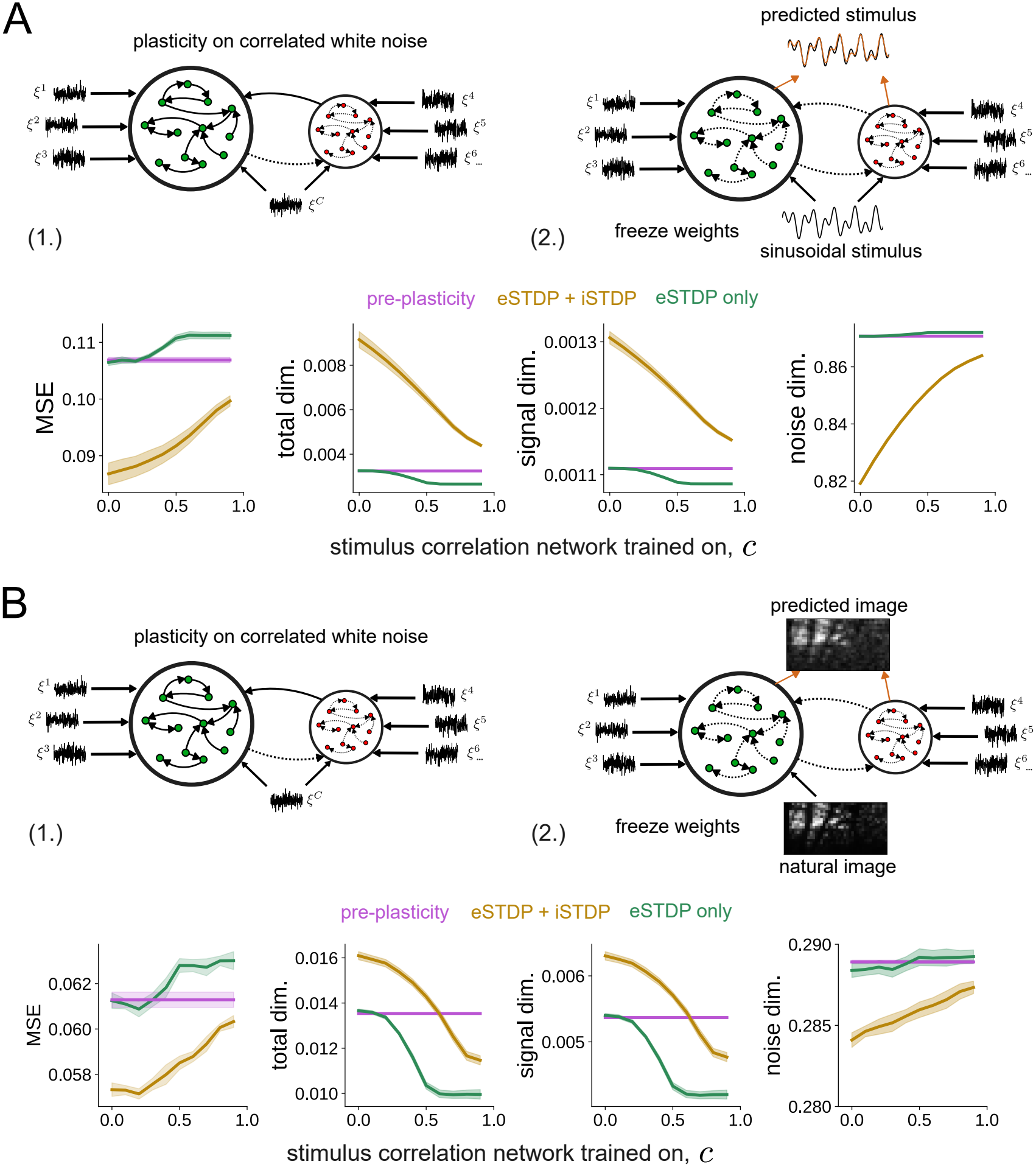
Networks that evolved with eSTDP and iSTDP for three hours perform better than eSTDP-only networks on global computational tasks due to increased signal dimensionality and reduced noise dimensionality. (A) Sum-of-sines reconstruction task. Step (1.) is to let networks evolve with eSTDP only or eSTDP+iSTDP for three hours, in response to white noise stimuli of correlation *c*. Step (2.) is to freeze the synaptic weights *W* ^*ij*^, replace the common white noise input *ξ*^*C*^ with a sinusoidal stimulus, and decode that stimulus based on the network activity. (B) Natural scene reconstruction task. Step (1.) is same as in (A) but step (2.) involves a static natural image (encoded by a Poisson layer) instead of a continuous sum-of-sines stimulus. In both (A) and (B), we report the mean-squared error MSE between the true stimulus and reconstructed stimulus, the total dimensionality, signal dimensionality, and noise dimensionality of the network response as a function of the correlation *c* of the stimulus the network underwent STDP on. SONET networks used here were generated with the parameters (*α*_*rec*_, *α*_*con*_, *α*_*div*_, *α*_*ch*_) = (3.0, 0.4, 0.3, 0.2) corresponding to rat visual cortex [42, 46]. Shaded areas denote the standard deviation across the same SONET network trained on 5 independent stimulus seeds.

Although time-dependent encoding of a 1-dimensional signal is a task that biological brains regularly have to perform, this is a relatively low dimensional computation compared to the size of the network. Therefore, the next task we sought to give the network is analogous to the first, but with a 800-dimensional static image stimulus instead of a 1-dimensional time-dependent stimulus. We provided thousands of different grayscale images from the Van Hateren dataset of natural scenes [62] to our networks trained with plasticity in response to white noise stimuli of correlation *c*. We computed image predictions based on a linear readout of the network’s population response, binned over 1.8 seconds of the 2-second trial (first 0.2 seconds are discarded). The result of this analysis is shown in Fig. 10B. As in the sum-of-sines stimulus case, the networks with both eSTDP and iSTDP perform the best, and this appears to be partially related to the fact that the total dimensionality and signal dimensionality of the networks tend to increase from eSTDP+iSTDP. However for high stimulus correlations *c >* 0.7, the total and signal dimensionality of eSTDP+iSTDP networks is actually lower than pre-plasticity networks even though their reconstructions (MSE) are better, indicating that signal dimensionality alone does not account for the reconstruction performance. The superior natural scene reconstruction performance of eSTDP+iSTDP networks is also related to the reduced noise dimensionality across all stimulus correlation levels (noise dim. panel in Fig. 10B). In total, the irregular spiking and high dimensional activity we observed in networks that evolved with eSTDP+iSTDP (Fig. 9) appear to create favorable substrates for global computations of various dimensionality, with respect to networks without plasticity and networks that only have excitatory STDP, which tend to have lower signal dimensionality and higher noise dimensionality.

## III. DISCUSSION

The main contribution of our work is to extend a previous theoretical framework, which examined the evolution of one- and two-synapse motifs in purely excitatory networks under eSTDP driven by independent (*c* = 0) white noise stimuli [9], toward a more biologically realistic setting. The theory derived and examined here generalizes to a recurrent network of excitatory and inhibitory neurons (EI network) whose cell-type specific motifs evolve under eSTDP+iSTDP (*E → E* and *I →E* synapses are plastic) and is driven by white noise stimuli of network-wide correlation *c ≥* 0. Our mean-field approximations accurately estimate the dynamics of both individual synapses as well as one- and two-synapse motif strengths in recurrent networks, in the presence and absence of spatial stimulus correlations. Our theory was shown to accurately predict motif dynamics in simple Erdős–Rényi networks where the re-summing approximation was met (see Refs [9, 44] and derivation in Appendix E), as well as in networks with heterogeneous degree distributions [42] that more accurately reflect the motif frequency statistics in real brains [46, 48, 49]. Overall, our theory provides a quantitative framework for conceptualizing how the interaction of cell-type specific STDP, stimulus correlations, and initial network structure jointly shape the dynamics of motif evolution in recurrent networks.

The second contribution of our work is a study of how the anatomical changes in motif strengths characterized by our low-dimensional motif theory result in changes to the local and global computations performed in the network. In the convergent motifs of networks that evolved with both eSTDP and iSTDP, we found significant reductions in the redundancy of the joint transfer entropy [63], a local measure of information transfer. In the convergent motifs with mixed cell types as the sources, {*E, I } → E*, we found that eSTDP+iSTDP increases the unique information transfer for both *E* and *I* sources, with peak information occurring at low stimulus correlations for the *I* sources and at intermediate stimulus correlation for the *E* sources. This effect is a direct result of the difference between how the eSTDP rule and the iSTDP rule interact with spiking correlations: whereas iSTDP homeostatically adjusts to maintain excitatory firing rates *r*_*E*_ close to the target 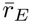 with a fixed component *d*_*EI*_ that is independent of spike correlations, the eSTDP rule exclusively potentiates synapses with pairwise spiking correlations and has a preference for unidirectionally-coupled *E → E* pairs. Lastly, we found that both spike train irregularity and response dimensionality of the network were increased by eSTDP+iSTDP, and that this modulation of the network’s global state resulted in favorable abilities for the network to perform both low- and high-dimensional stimulus reconstruction tasks under noise.

### A. Relation to other work

Multiple studies have also derived connectivity evolution dynamics in spiking networks with inhibitory plasticity, using the same linear response framework used here. In Refs. [10, 12], recurrent networks with both eSTDP and iSTDP were studied in the context of stimulus-driven assembly formation between excitatory neurons. Although equations for the evolution of the mean inhibitory weight (“*p*_*EI*_” here) were derived in these studies, the authors did not obtain equations for two-synapse EI motifs and assumed unbalanced inhibitory STDP (*S*_*EI*_ *∼ O*(1)) where *p*_*EI*_ instantaneously tracks *p*_*EE*_ and allowed for a significant simplification of the dynamics of *p*_*EI*_ which decouple from higher order motif strengths. While this is a sensible choice for a theoretical investigation of assembly dynamics under eSTDP+iSTDP, experimental evidence from auditory cortex shows that iSTDP stabilizes synaptic weights on the order of tens of minutes, not instantaenously [40, 41]. We incorporate such evidence by setting *S*_*EI*_ *∼ O*(*ϵ*) in our model, which allows for the *O*(*ϵ*) terms that depend on other motif strengths to be non-negligible compared to the terms proportional to *S*_*EI*_ .

Recent connectome studies demonstrating the over- and underepresentation of cell-type specific two-synapse motifs in real brain networks [35, 36, 48, 49] also motivates the extension of the motif theory to two-synapse inhibitory motifs (e.g. 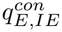 and 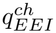 ) and not just the mean inhibitory weight *p*_*EI*_ . Additionally, Refs. [10, 12] were interested in the dynamics of assemblies between excitatory neurons, and thus only considered stimulus correlations between excitatory neurons. However, recent experiments have shown that excitatory pyramidal cells and inhibitory parvalbumin neurons in the motor cortex of mice receive correlated input from somatosensory cortex and thalamus [33]. Thus, our choice to extend the theories beyond those previously studied in Refs. [10, 12] is justified by recent experimental findings.

Another related line of work investigates the dynamics of unidirectional and mutual EI motifs (analogous to our *p*_*EI*_ and 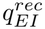 motifs) in small EI circuits and large ring network models evolving with combinations of anti-symmetric and symmetric iSTDP rules [64], which have been observed in somatostatin- and parvalbumin-expressing (PV) inhibitory interneurons, respectively [65]. A primary focus of Ref. [64] is on characterizing how the long-term dynamics of unidirectional v.s. mutual EI motifs (which one dominates the other at steady state) are affected by the shape of the iSTDP kernel in all-to-all coupled networks receiving uncorrelated inputs. Our work complements this scenario by focusing on a well-studied iSTDP rule – the Vogels rule [31], which has been observed widely in both cortex [40] and hippocampus [27] – and characterizing how one- and two-synapse, cell-type specific motifs evolve in a way that depends on initial network structure (the adjacency matrix, **A**) and stimulus correlations (*c*).

Past studies [66–71] have considered the effect of stimulus correlations in networks of Poisson neurons with eSTDP feedforward weights and used a similar separation of timescales argument to derive mean-field equations. In Ref. [68] specifically, the authors found that increasing correlations of two separate input pools of Poisson neurons led to a symmetry breaking in their feedforward weights to a downstream recurrent network with fixed weights. This result is an early precedent demonstrating *c*-mediated transitions in the qualitative behavior of mean weights under STDP, and is consistent with our results in EI networks with both eSTDP and iSTDP. More recent work has delivered mixed results on the effect of stimulus correlations in EI networks with plasticity. In tightly-balanced EI networks whose weights scale like 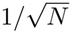 in the limit *N → ∞*, eSTDP+iSTDP is mostly driven by external input correlations which were shown to have negligible effect [72]. On the other hand, input correlations to excitatory neurons and internally-generated *E ↔ I* correlations were shown to be essential in reproducing the functional and structural organization of Exc-PV subnetworks in cortex with iSTDP [73]. Our work adds to these results by showing that modest stimulus correlations to *E* and *I* neurons *c ≈* 0.01 can induce a bifurcation in the network dynamics leading to the growth of mean weights, reciprocal motif overrepresentation, and open chain underrepresentation, depending on the motif statistics of the adjacency matrix on which plasticity evolves. Similar dichotomies between the dominance of unidirectional or reciprocal can be induced in networks with triplet STDP rules by modulating the symmetry of the adjacency matrix [74].

### B. Limitations and future outlook

Pairwise STDP rules have been shown to produce a rich repertoire of motif dynamics in recurrent networks [9, 12, 34, 75]. Several studies have shown, however, that triplet based eSTDP rules [54] can increase network coding performance [10], reproduce experimental results faithfully [38, 53, 76], and learn spiking correlations between three neurons (third-order correlations) [77] in ways that pairwise STDP cannot. In our study, pairwise eSTDP and iSTDP increased unique information in convergent motifs and reduced synergy (Fig. 8). It is possible that increases in synergy may require higher-order interactions than pairwise STDP can modify. The motif expansion theory based on triplet STDP developed by Montangie et al [78] is a promising framework for understanding how third-order correlations shape anatomical motifs and subsequently multivariate computation in recurrent EI networks.

Our motif theory assumed that *E − E* pairs and *I − E* pairs received the same amount of correlated input parameterized by a single *c*. While experimental results suggest that pairwise correlations between excitatory neurons in visual cortex strongly depend on feedforward stimuli whereas correlations in excitatory-inhibitory pairs are stimulus-independent [79], we are unaware of any direct measurements of the magnitude of *E − E* versus *I − E* correlations. Nonetheless, our theory can easily be extended to the case of separate pairwise correlations coefficients *c*_*EE*_ and *c*_*EI*_, which we leave for future work.

An additional assumption of our theory is that the form of the eSTDP and iSTDP rule is identical across all neurons in the E and I populations. By utilizing a similar linear response theory and separation of timescales argument as we do here, recent work has derived equations for individual weights in 3-neuron circuits under eSTDP, demonstrating that homogeneous eSTDP rules across all neurons cannot produce all possible 3-neuron motifs (ranging from 0 to 6 synapses) [34]. Their theory predictions at the small circuit scale were shown to hold at the level of large all-to-all coupled networks receiving uncorrelated stimuli, namely that heterogeneous eSTDP rules were needed for all possible 3-neuron motifs to form. While this study [34] included inhibitory plasticity to stabilize excitatory firing rates in their networks, the 3-neuron motifs studied were purely excitatory and only the eSTDP parameters were varied. Our work complements this study by deriving explicit equations for the cell-type specific motif strengths under eSTDP+iSTDP in recurrent networks with sparse connectivity. Whether explicit equations for the evolution of mean-field variables in networks with heterogeneous plasticity rules could be derived, as has been done for population firing rates and voltages in networks with neural heterogeneities [59, 80], is a potential area for future study.

Although a systematic sweep of STDP parameters was not performed here, our theory does not assume one specific choice for the STDP parameters and is valid in the general case of weakly-coupled networks with a separation of timescales between neuronal activity and synaptic plasticity [21]. Regarding the STDP parameters we chose for the results shown here, the relative sizes of eSTDP time constants and the order of magnitude of iSTDP amplitude *f*_*EI*_ *∼ O*(*ϵ*) were motivated by experimental observations [24, 40, 41]. The amplitudes of the eSTDP rule were chosen to produce the balanced, depression-dominated regime with a negative integral *S*_*EE*_ *∼ O*(*ϵ*) that admits bi-stable dynamics for the excitatory motifs [9]. Thus, instead of doing a comprehensive characterization of motif dynamics to every possible set of STDP parameters, we instead chose one set of theoretically-interesting and experimentally-motivated parameters, focusing on the important role of stimulus correlations and underlying network structure in the adjacency matrix. Recent work justifies our choice by showing that many parameterizations of the same STDP rule can result in qualitatively identical motif distributions [34].

## IV. METHODS

### A. Diffusion-based theory for spike train spectra and network response

In order to use the spike train cross-covariance expansion and truncation in Eq. 4, we need to compute the autocovariance in the absence of coupling **Ĉ**^0^(*ω*) and the linear susceptibility 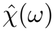. There are standard methods for calculating these quantities numerically which have been developed in [81, 82] and later used in [9, 10, 12] to derive a mean-field theory for motif strengths. We briefly describe the approach here.

The Langevin form of the sub-threshold exponential integrate and fire dynamics of the voltage *V* ^*i*^ of neuron *i* is given by:

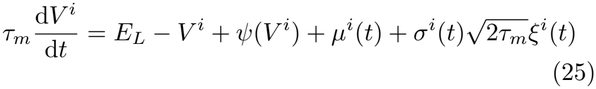

where *ψ*(*V* ^*i*^) = Δ_*T*_ exp((*V* ^*i*^ *− V*_*T*_ )*/*Δ_*T*_ ) is the exponential nonlinearity, *µ*^*i*^(*t*) is the mean input to neuron *i*, and *σ*^*i*^(*t*) is the noise strength of the input to neuron *i*. With the dynamics given by Eq. 25 above, the probability flux *J*(*V* ^*i*^, *t*) is given by

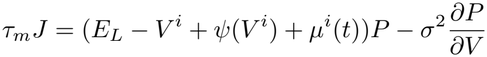

The corresponding Fokker-Planck equation is:

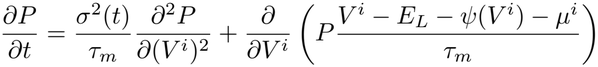

where *P* (*V* ^*i*^, *t*) is the probability density and *J*(*V* ^*i*^, *t*) is the probability flux for the voltage *V* ^*i*^ at time *t*.

In a recurrent network receiving external input, we may write the mean and noise strengths as [12]:

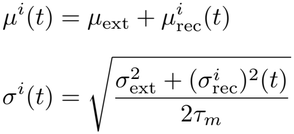

where *µ*_ext_ and *σ*_ext_ are the static mean and noise strengths from external input and 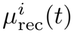 and 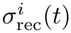 are the dynamic components from recurrent input. Under the assumption of weak coupling, we have 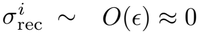 and thus approximately constant noise strength 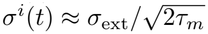.

In order to compute the spike train power spectrum **Ĉ** ^0^(*ω*) and the linear susceptibility 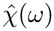 for the motif theory, we require the firing rates of the neurons around which to linearize. The firing rate *r*^*i*^(*t*) of neuron *i* at time *t* is given by the boundary conditions on the Fokker-Planck equation above [81]:

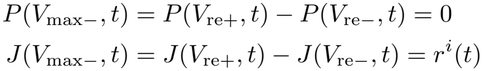

where the subscripts + and *−* denote limits of the variables from below (*−*) or above (+). Assuming the input to the neurons is approximately steady with some small fluctuations, the mean input is of the form:

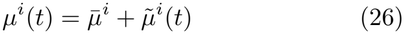

where *µ*^*i*^ is a constant input and 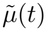 is a dynamic component with 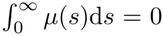. In this regime, the steady-state firing rate 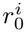 is given by:

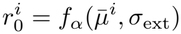

where *f*_*α*_ is the voltage-rate transfer function for *α ∈ {E, I}*. We compute 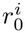 using the methods developed in Refs. [81, 82], namely by numerically integrating the Fokker-Planck equation in the steady-state. To account for the effect of recurrent input, we start with an initial guess 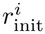 and integrate the auxiliary differential equations [83]:

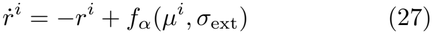

where 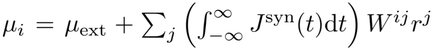 is the effective input to neuron *i* [9] which comes from the current firing rates *r*^*j*^ of the network scaled by the synaptic weights *W*^*ij*^ and the integral of the synaptic filter *J*^syn^(*t*). At each iteration of integrating Eq. 27, the quantity *f*_*α*_(*µ*^*i*^, *σ*_ext_) is recomputed via the steady-state Fokker-Planck equation with the updated value of *µ*^*i*^.

Once we have obtained the mean-field rates *r*^*i*^, we assume weak coupling *W*^*ij*^ *∼ O*(*ϵ*) and compute the linear response of the spike trains *y*^*i*^(*t*) = ∑ _*k*_ *δ*(*t − t*^*ik*^) to small recurrent input 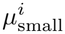 assuming the linear ansatz [9, 43, 45, 84]:

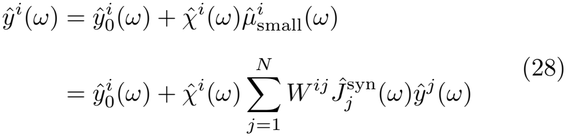

where 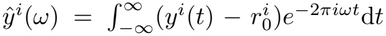 is the mean-corrected Fourier transform of the spike train *y*^*i*^(*t*) and 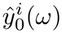 is its steady state with 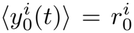. We assume that the synaptic weights *W*^*ij*^ are static on the timescale of spiking. The quantity 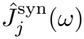 is the Fourier transform of the synaptic filter for the *j*^th^ neuron, which we take to be 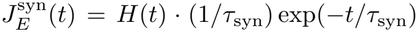 for excitatory neurons and 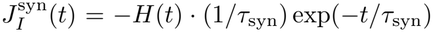 for inhibitory neurons, where *H*(*t*) is the Heaviside function *H*(*t*) = 1 for *t >* 0 and *H*(*t*) = 0 otherwise. By defining the interaction matrix 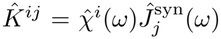, we may rewrite Eq. 28 in vector form:

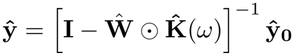

Where *⊙* denotes element-wise multiplication. Using this form of **ŷ**, the spike train cross-covariance can be written as

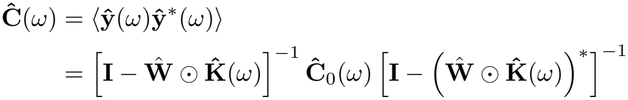

where ^*\**^ denotes conjugate transpose. The expression above is the starting point for the path expansion stated by Eq. 4 in the main text. To be able to use it, we must compute the linear susceptibilities *χ*^*i*^ in the interaction matrix 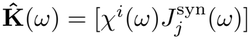 and the auto-covariance in the absence of synaptic coupling **Ĉ**^0^(*ω*). We compute the linear susceptibility by considering the linear response to voltage modulations of the form given by Eq. 26 and numerically solve the associated Fokker-Planck equations [81]. We similarly compute the auto-covariance *Ĉ*^0,*i*^ of a neuron (equivalently, its power spectrum) in the network via the expression:

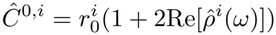

where 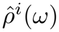 is the spike-triggered-rate density which is related to its first-passage time density *f* (*t*) = *J*(*V*_max_, *t*) via the relation 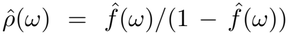 in the frequency domain [81]. The first-passage time density is also computed by numerically solving an associated Fokker-Planck equation, as described in Ref. [81].

In practice, we do not compute the linear response 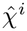 of every single neuron in the network but rather take the population averaged versions, i.e. 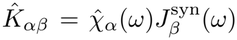 and 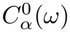 for *α, β ∈ {E, I}*. These are the same quantities defined for individual neurons *i* above but averaged over the corresponding neuronal populations for excitatory and inhibitory neurons. This is the same approach as taken in Refs. [10, 12].

### B. Central complex network construction

In order to test our theory of motif evolution on a biologically-realistic network with identified cell types, we used publicly available data of the whole-brain female adult fruit fly published by the Flywire consortium at https://zenodo.org/records/10676866 [48, 49]. The entire data set contains around 130,000 neurons and 2.6 million synapses thus making simulations of the whole brain intractable. We thus confined our investigations to the central complex, a brain region which is thought to be involved in place learning and spatial memory [50]. Since the original dataset contained neurons and synapses for the whole brain, choices were made in filtering the data down to the “central complex neurons” we actually included in the adjacency matrix **A** used for simulations. We now describe the procedure used to filter neurons and synapses down to an adjacency matrix that is representative of the central complex’s network structure.

The 6 cell types that were identified in the Flywire dataset were by neurotransmitter and consisted of acetylcholine (ach), GABA, glutamate (glut), dopamine (da), octopamine (oct), and serotonin (ser). Since oct, ser, and da are modulatory neurotransmitters in Drosophila that do not cleanly correspond to having excitatory or inhibitory effects on their post-synaptic partners, we excluded those neurons from the network. GABA is inhibitory and glutamate neurons, unlike in mammalian neural systems, are predominantly inhibitory [85, 86] in the fly and thus were aggregated them together into the “inhibitory” cell type in our network modeling. The ach neurons in the fly are excitatory and thus were the only cell type comprising the excitatory neurons in our network simulations.

The second step taken in our filtering of the whole-brain dataset was to only include neurons and synapses that are intrinsic to the central complex. We define a neuron to be intrinsic to the central complex if *>*50% of its brain-wide output synapses are located within the central complex. Lastly, for each pre- and post-synaptic pair of neurons identified in this step, we only count synapses that are physically located in the central complex. Only the pairs with *≥* 5 synapses between them are counted as a connection in the adjacency matrix, which is the same threshold choice used in Ref. [36].

### C. Partial Information Decomposition (PID) calculation

The approach we take to perform partial information decomposition follows that of previous work [51, 52, 87] which we describe below. In the convergent motifs of our network, we decompose the joint transfer entropy from sender neurons *{X*_1_, *X*_2_*}* to target neuron *X*_3_ into 4 nonoverlapping components via

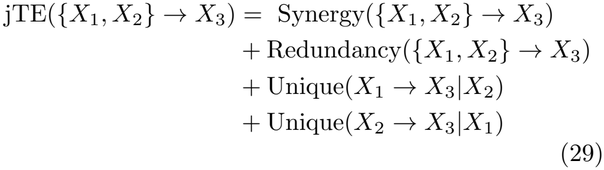

The univariate transfer entropies can similarly be decomposed:

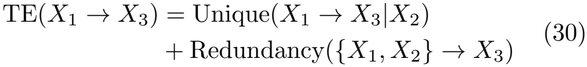

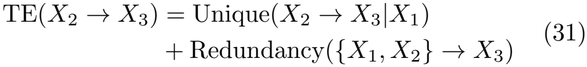

The left-hand sides (LHS) of Eqs. 29, 30, and 31 are computed via the definition of the transfer entropy:

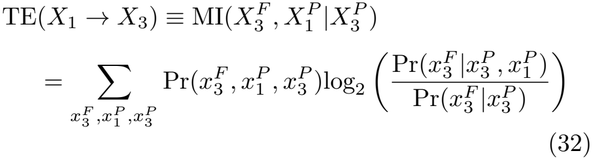

where 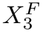 denotes the future state of *X*_3_ and 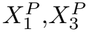 denote the past states of *X*_1_, *X*_3_, respectively. The quantity 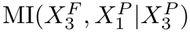 denotes the conditional mutual information between the past of sender *X*_1_ and the future of target *X*_3_, conditioned on the past of *X*_3_. We compute the redundancy on the right-hand sides of Eqs. 29, 30, and 31 as:

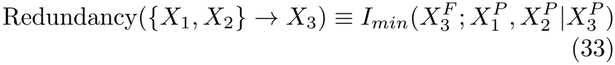

where the minimum information *I*_*min*_ is given by

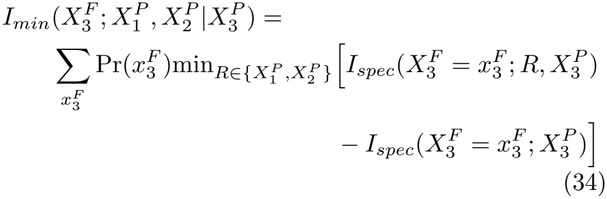

The specific information terms above are defined by the following two relations

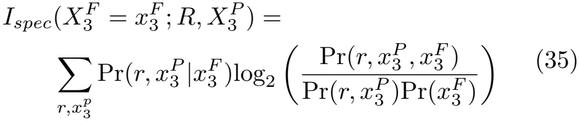

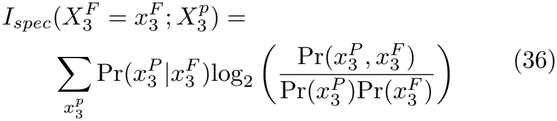

We take the states in these probability distributions as the number of spikes that occur in a small time window and use time windows small enough that there are always 0, 1, or 2 spikes in the window. The probability distributions are constructed empirically from the network’s spike trains to compute the redundancy with equations 33, 34, 35, 36, the univariate transfer entropies on the LHS of equations 30, 31, and the joint transfer entropy on the LHS of equation 29. The unique transfers are then solved for in Eqs. 30 and 31. The synergy is then solved for using Eq. 29 since all other terms are known from the previous computations. We take the delay between past and future states to be one time bin of 5 ms, which corresponds with the synaptic time constant of *τ*_syn_ = 5 ms we chose for our networks and is also consistent with past studies that implement the PID [87, 88].

### D. Poisson Surrogate Model Construction

To test if the effects we observe in our Partial Information Decomposition analyses are an artifact of the difference in firing rates before and after plasticity, we construct a null model using Poisson neurons. Concretely, we take the time-averaged firing rates *r*_*i*_ of each neuron *i* = 1, …, *N* from the network and simulate the Poisson population spike trains

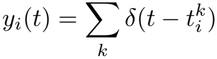

where the number of spikes in a time period *t* is given by

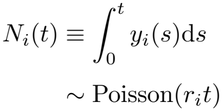

The same Partial Information Decomposition analysis is then performed on these Poisson spike trains *y*_*i*_(*t*) which have the same marginal distribution of firing rates as the real network but lack the interactions encoded by the weight matrix **W**.

### E. Decoding Analyses

#### 1. Sum-of-sines Stimulus

To test the effects of plasticity and the resulting motif structure on a low-dimensional stimulus encoding task for the network, we implemented a reconstruction task on a time-dependent stimulus provided to the network. The stimulus used is given by:

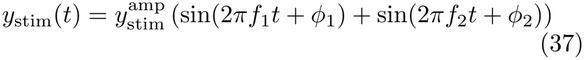

where the frequencies are *f*_1_ = 6.55 Hz, *f*_2_ = 3.06 Hz and the phases *ϕ*_1_ = 0.26, *ϕ*_2_ = 0.10, which were chosen randomly. The value for the stimulus amplitude 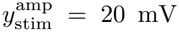 mV was chosen to be similar to the variance of the independent white noise stimuli. The common white noise stimulus used during the STDP period was removed and replaced with Eq. 37 above, i.e. 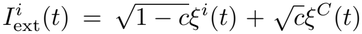 during the STDP period became 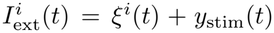 during decoding, as the external input to neuron *i*. This stimulus was provided to both excitatory and inhibitory neurons. We also added a 20 mV DC offset to the stimulus, so that negative deflections of the stimulus could be encoded by the network just as well as positive ones. The sum-of-sines stimulus was presented to the network for 14 seconds and the initial second was discarded from analysis. The population response was taken to be the collective synaptic currents, which for neuron *i* is given by 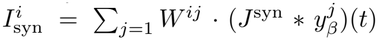 where 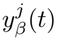 are the incoming spike trains; this choice is consistent with a reservoir computing framework [59, 89]. The synaptic currents were recorded at 5 ms resolution and smoothed with a Gaussian of width 30 ms. Smoothed currents were z-scored per neuron and aligned so that the population response at time *t* predicts the past stimulus *y*_stim_(*t − T*_mem_) with *T*_mem_ = 5 ms, forming the response matrix 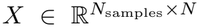 . The stimulus prediction is given by a linear readout *ŷ*_stim_ = *wX* where the readout weights *w ∈* ℝ ^*N*^ are given by a ridge regression:

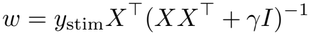

where *γ* = 10^5^ is a regularization parameter. Each trial for a network consists of 15 repeated presentations of the stimulus for 14 seconds. The first half of the trial is used for training (fitting *w*) and the second half for testing (fixed *w*, new predictions). The mean-squared error between the true stimulus *y*_stim_ and the predicted stimulus *ŷ*_stim_ on the test-data was computed and normalized by the variance of the true *y*_stim_.

#### 2. Natural Images

To test the effects of plasticity in networks driven by stimuli of various correlation levels on a higher-dimensional stimulus encoding task, we implemented image reconstruction using natural scenes from the Van Hateren database [62], which were downloaded from http://pirsquared.org/research/#van-hateren-database. The entire data set consists of 4,167 grayscale images with native resolution 1024 *×* 1536. We downsample these images to dimension 40 *×* 20 using area-averaging interpolation, where each output pixel is computed as a weighted average of the corresponding region of input pixels. We randomly select 3,000 of these downsampled images for training set, and 30 distinct images for testing. The pixel values are mapped to a population of *N*_pixel_ = 800 Poisson neurons with firing rates

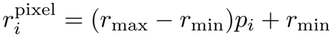

where *p*_*i*_ is the normalized intensity of the *i*^th^ pixel, *r*_max_ = 100 Hz is the maximum firing rate, and *r*_min_ = 2 Hz is the minimum firing rate. This population of Poisson neurons forms one-to-one excitatory synapses with the *N*_*E*_ = 800 excitatory neurons in our networks. When the *i*^th^ neuron in the Poisson population spikes, it delivers an input current pulse of weight *w*^pixel^ = 23.5 mV to the post-synaptic neuron with the same exponentially-decaying synaptic dynamics as the recurrent synapses in the network. The parameter values for *r*_max_, *r*_min_, and *w*^pixel^ were chosen so that the effective variance from the Poisson population is similar to that provided by the independent white noise to the network.

Simulations of duration 2000 ms were performed with distinct image presentations and the initial 200 ms were discarded. Each image was presented 3 separate times. The spike counts from the entire network over this 1800 ms period were aggregated over *N*_samples_ samples and stored as a matrix 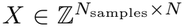 and used to predict the corresponding pixel intensities 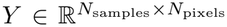 using a linear readout *Ŷ* = *WX* where the weights 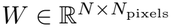 are given by a ridge regression

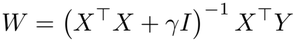

where *γ* is a regularization parameter we set to 1. The trained weights were then used on unseen testing data to make predictions *Ŷ*_test_ = *WX*_test_ and the mean-squared error between the true pixel intensities *Y*_test_ and the predicted pixel intensities *Ŷ*_test_ was computed and normalized by the variance of *Y* over all dimensions.

### F. Participation Ratio computation *D*_*pr*_

We use the participation ratio as a proxy for the dimensionality of the network before and after plasticity [90]. The participation ratio *D*_*pr*_ of the network is defined as

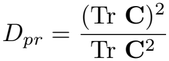

where the covariance matrix **C** is formed from the network’s spikes. In practice, we extract the eigenvalues *λ*_*i*_ for *i* = 1, …, *N* from this estimated covariance matrix **C** and then compute *D*_*pr*_ as

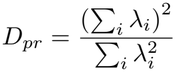

To decompose the dimensionality into signal and noise components, we apply the law of total covariance to write **C** = **C**_signal_ + **C**_noise_, where

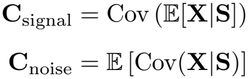

where **X** is the binned spikes and **S** is the stimulus. Once we obtain **C**_signal_ and **C**_noise_ through repeated presentations of various stimuli, we estimate the signal and noise dimensionalities as

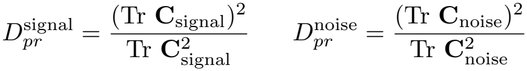

We note that, generally speaking, 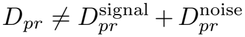 since *D*_*pr*_ is not a linear operator.

When computing *D*_*pr*_ during the the sum-of-sines stimulus in Fig. 10A, we form **X** by binning population spikes at 5 ms resolution and then smooth them with a Gaussian window of standard deviation *σ* = 10 ms. For the image reconstruction task in Fig. 10B, the response **X** for a given trial is the total spike count of each neuron in the network.

## ACKNOWLEDGEMENTS

We thank the members of the research group in mathematical neuroscience at Georgia Institute of Technology for helpful discussions throughout this work. Research was supported by the ARCS Scholar Award (Z.M.) and the Alfred P. Sloan Foundation Fellowship in Neuroscience (H.C.).

## DATA AVAILABILITY

The data supporting the findings of the article are openly available [91].

## AI USE DISCLOSURE

The authors used Claude Code (Anthropic) with the Sonnet 5.5 model to assist with code generation and debugging for the theory integration and decoding pipeline. We wrote prompts and proofread resulting code before critically evaluating, refining, and revising the results, and take full responsibility for the content here.

## APPENDIX A: MODEL PARAMETERS

**TABLE I.** Parameters for neuronal dynamics and inputs.

| Parameter | Value | Description |
|---|---|---|
| *τ<sub>m</sub>* | 20 ms | membrane time constant |
| *E<sub>L</sub>* | -55 mV | leak reversal potential |
| Δ<sub>*T*</sub> | 3 mV | spike sharpness |
| *V<sub>T</sub>* | -53 mV | spike threshold |
| *V*<sub>max</sub> | 20 mV | voltage maximum |
| *V*<sub>re</sub> | -60 mV | voltage reset |
| *τ*<sub>ref</sub> | 1 ms | refractory period |
| *τ*<sub>syn</sub> | 5 ms | synaptic time constant |
| *μ* | 0 mV | mean external input |
| *σ* | 4 mV | std. dev.<sup>a</sup> of external input |
| *c* | [0, 1] | stimulus correlation |

<sup>a</sup> Standard deviation.

**TABLE II.** Plasticity parameters.

| Parameter | Value | Description |
|---|---|---|
| *eSTDP rule* |  |  |
| *W*<sub>*EE*</sub><sup>max</sup> | 5/(*Np*<sub>conn</sub>) mV<sup>A</sup> | max EE weight |
| *S*<sub>*EE*</sub> | −*W*<sub>*EE*</sub><sup>max</sup>/(5 × 10<sup>4</sup>) mV·ms | integral of *L*<sub>*EE*</sub> |
| *τ*<sub>*EE*</sub><sup>−</sup> | 30 ms | depr.<sup>a</sup> timescale |
| *τ*<sub>*EE*</sub><sup>+</sup> | 15 ms | potent.<sup>b</sup> timescale |
| *f*<sub>*EE*</sub><sup>−</sup> | −*W*<sub>*EE*</sub><sup>max</sup>/(5 × 10<sup>3</sup>) mV | depr.<sup>a</sup> amplitude |
| *f*<sub>*EE*</sub><sup>+</sup> | (*S*<sub>*EE*</sub> − *f*<sub>*EE*</sub><sup>−</sup>*τ*<sub>*EE*</sub><sup>−</sup>)/*τ*<sub>*EE*</sub><sup>+</sup> mV | potentiation amp.<sup>c</sup> |
| *iSTDP rule* |  |  |
| *W*<sub>*EI*</sub><sup>max</sup> | 50 mV | max EI weight |
| *f*<sub>*EI*</sub> | *W*<sub>*EE*</sub><sup>max</sup>/(5 × 10<sup>3</sup>) mV | potent.<sup>b</sup> amp.<sup>c</sup> |
| *τ*<sub>*EI*</sub> | 30 ms | potent.<sup>b</sup> timescale |
| *r̄*<sub>*E*</sub> | 12 Hz | target exc.<sup>d</sup> rate |
| *d*<sub>*EI*</sub> | 2*f*<sub>*EI*</sub>*τ*<sub>*EI*</sub>*r̄*<sub>*E*</sub> mV | depr.<sup>a</sup> amp.<sup>c</sup> |

<sup>a</sup> depression <sup>b</sup> potentiation <sup>c</sup> amplitude <sup>d</sup> excitatory
<sup>A</sup> see Table III for *N* and *p*<sub>*conn*</sub>.

**TABLE III.**
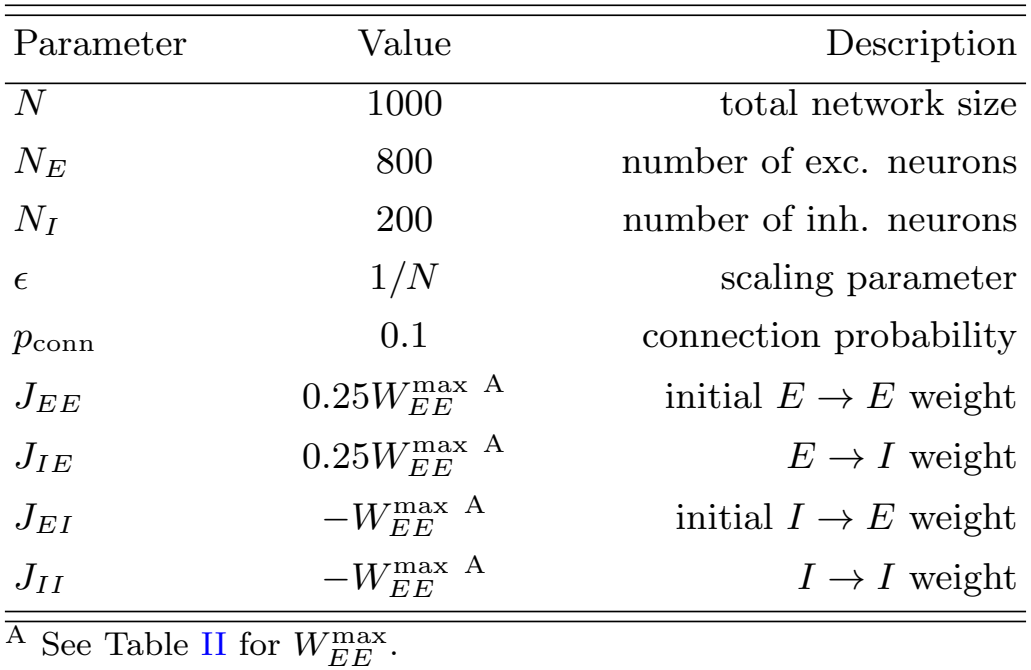
Network structure parameters.

| Parameter | Value | Description |
|---|---|---|
| *N* | 1000 | total network size |
| *N<sub>E</sub>* | 800 | number of exc. neurons |
| *N<sub>I</sub>* | 200 | number of inh. neurons |
| *ϵ* | 1/*N* | scaling parameter |
| *p*<sub>conn</sub> | 0.1 | connection probability |
| *J<sub>EE</sub>* | 0.25*W<sub>EE</sub>*<sup>max</sup> <sup>A</sup> | initial *E* → *E* weight |
| *J<sub>IE</sub>* | 0.25*W<sub>EE</sub>*<sup>max</sup> <sup>A</sup> | *E* → *I* weight |
| *J<sub>EI</sub>* | −*W<sub>EE</sub>*<sup>max</sup> <sup>A</sup> | initial *I* → *E* weight |
| *J<sub>II</sub>* | −*W<sub>EE</sub>*<sup>max</sup> <sup>A</sup> | *I* → *I* weight |

<sup>A</sup> See Table II for *W<sub>EE</sub>*<sup>max</sup>.

**TABLE IV.**
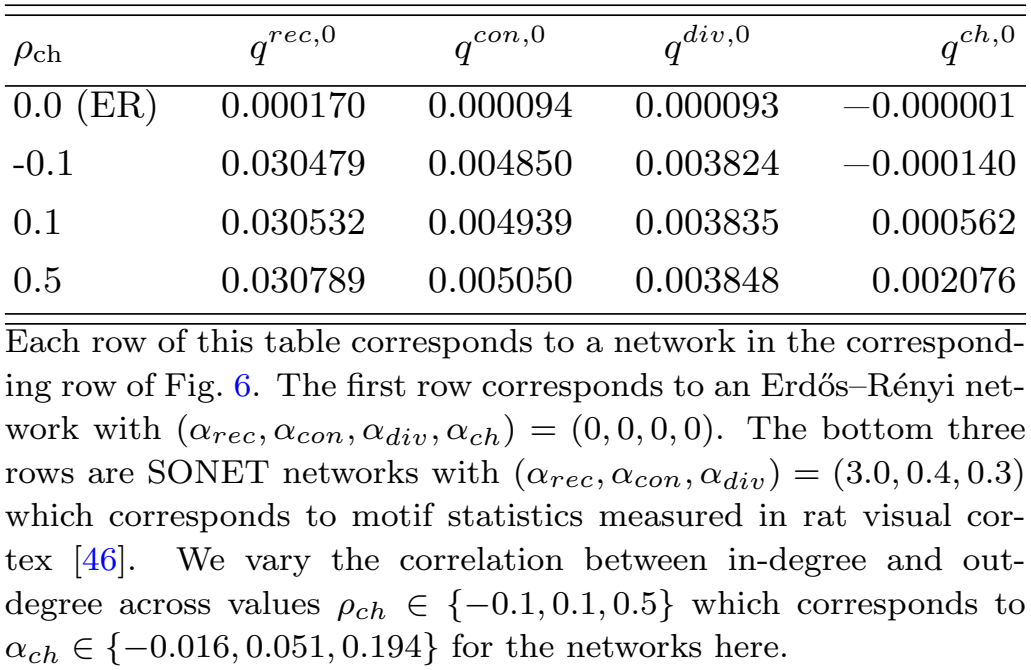
Motif statistics for networks in Figure 6.

| *ρ*<sub>ch</sub> | *q*<sup>*rec*,0</sup> | *q*<sup>*con*,0</sup> | *q*<sup>*div*,0</sup> | *q*<sup>*ch*,0</sup> |
|---|---|---|---|---|
| 0.0 (ER) | 0.000170 | 0.000094 | 0.000093 | −0.000001 |
| -0.1 | 0.030479 | 0.004850 | 0.003824 | −0.000140 |
| 0.1 | 0.030532 | 0.004939 | 0.003835 | 0.000562 |
| 0.5 | 0.030789 | 0.005050 | 0.003848 | 0.002076 |

Each row of this table corresponds to a network in the corresponding row of Fig. 6. The first row corresponds to an Erdős–Rényi network with (*α*<sub>*rec*</sub>, *α*<sub>*con*</sub>, *α*<sub>*div*</sub>, *α*<sub>*ch*</sub>) = (0, 0, 0, 0). The bottom three rows are SONET networks with (*α*<sub>*rec*</sub>, *α*<sub>*con*</sub>, *α*<sub>*div*</sub>) = (3.0, 0.4, 0.3) which corresponds to motif statistics measured in rat visual cortex [46]. We vary the correlation between in-degree and out-degree across values *ρ*<sub>*ch*</sub> ∈ {−0.1, 0.1, 0.5} which corresponds to *α*<sub>*ch*</sub> ∈ {−0.016, 0.051, 0.194} for the networks here.

**TABLE V.**
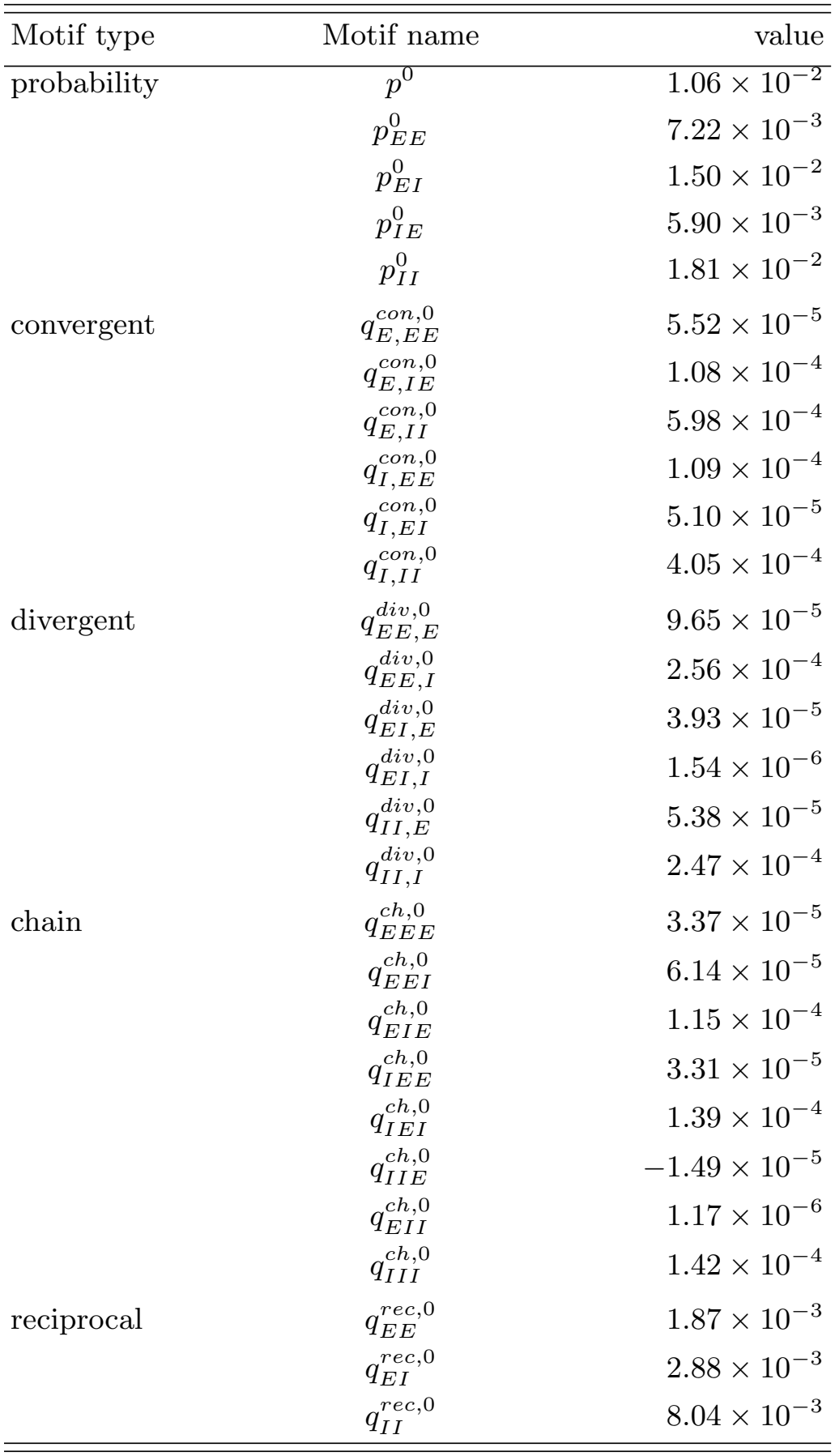
Cell-type specific motif statistics for the central complex network studied in Fig. 7.

| Motif type | Motif name | value |
|---|---|---|
| probability | *p*<sup>0</sup> | 1.06 × 10<sup>−2</sup> |
|  | *p*<sup>0</sup><sub>*EE*</sub> | 7.22 × 10<sup>−3</sup> |
|  | *p*<sup>0</sup><sub>*EI*</sub> | 1.50 × 10<sup>−2</sup> |
|  | *p*<sup>0</sup><sub>*IE*</sub> | 5.90 × 10<sup>−3</sup> |
|  | *p*<sup>0</sup><sub>*II*</sub> | 1.81 × 10<sup>−2</sup> |
| convergent | *q*<sup>*con*,0</sup><sub>*E,EE*</sub> | 5.52 × 10<sup>−5</sup> |
|  | *q*<sup>*con*,0</sup><sub>*E,IE*</sub> | 1.08 × 10<sup>−4</sup> |
|  | *q*<sup>*con*,0</sup><sub>*E,II*</sub> | 5.98 × 10<sup>−4</sup> |
|  | *q*<sup>*con*,0</sup><sub>*I,EE*</sub> | 1.09 × 10<sup>−4</sup> |
|  | *q*<sup>*con*,0</sup><sub>*I,EI*</sub> | 5.10 × 10<sup>−5</sup> |
|  | *q*<sup>*con*,0</sup><sub>*I,II*</sub> | 4.05 × 10<sup>−4</sup> |
| divergent | *q*<sup>*div*,0</sup><sub>*EE,E*</sub> | 9.65 × 10<sup>−5</sup> |
|  | *q*<sup>*div*,0</sup><sub>*EE,I*</sub> | 2.56 × 10<sup>−4</sup> |
|  | *q*<sup>*div*,0</sup><sub>*EI,E*</sub> | 3.93 × 10<sup>−5</sup> |
|  | *q*<sup>*div*,0</sup><sub>*EI,I*</sub> | 1.54 × 10<sup>−6</sup> |
|  | *q*<sup>*div*,0</sup><sub>*II,E*</sub> | 5.38 × 10<sup>−5</sup> |
|  | *q*<sup>*div*,0</sup><sub>*II,I*</sub> | 2.47 × 10<sup>−4</sup> |
| chain | *q*<sup>*ch*,0</sup><sub>*EEE*</sub> | 3.37 × 10<sup>−5</sup> |
|  | *q*<sup>*ch*,0</sup><sub>*EEI*</sub> | 6.14 × 10<sup>−5</sup> |
|  | *q*<sup>*ch*,0</sup><sub>*EIE*</sub> | 1.15 × 10<sup>−4</sup> |
|  | *q*<sup>*ch*,0</sup><sub>*IEE*</sub> | 3.31 × 10<sup>−5</sup> |
|  | *q*<sup>*ch*,0</sup><sub>*IEI*</sub> | 1.39 × 10<sup>−4</sup> |
|  | *q*<sup>*ch*,0</sup><sub>*IIE*</sub> | −1.49 × 10<sup>−5</sup> |
|  | *q*<sup>*ch*,0</sup><sub>*EII*</sub> | 1.17 × 10<sup>−6</sup> |
|  | *q*<sup>*ch*,0</sup><sub>*III*</sub> | 1.42 × 10<sup>−4</sup> |
| reciprocal | *q*<sup>*rec*,0</sup><sub>*EE*</sub> | 1.87 × 10<sup>−3</sup> |
|  | *q*<sup>*rec*,0</sup><sub>*EI*</sub> | 2.88 × 10<sup>−3</sup> |
|  | *q*<sup>*rec*,0</sup><sub>*II*</sub> | 8.04 × 10<sup>−3</sup> |

## APPENDIX B: MOTIF DEFINITIONS

### G. Motif strengths

Given a synaptic weight matrix **W**, we may compute motif strengths directly via their definitions. Starting with the mean synaptic strengths:

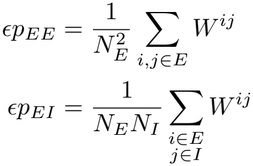

Mean synaptic strengths (continued):

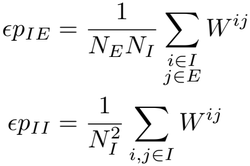

The convergent motifs:

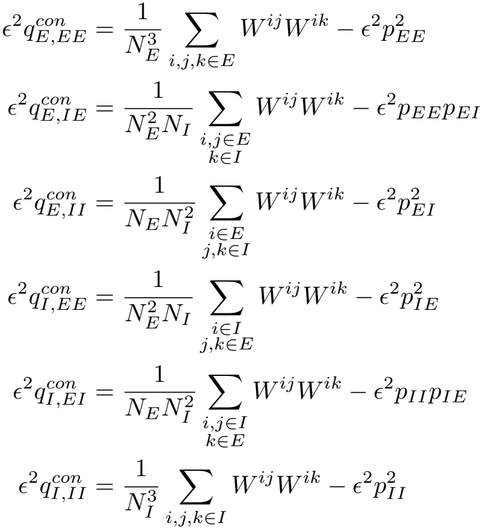

We alternatively use the variable names 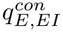 and 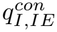 to refer to 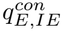 and 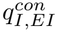, respectively. The symmetry of the source cell type labels allows for this. In other words, 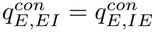 and 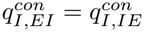.

The divergent motifs:

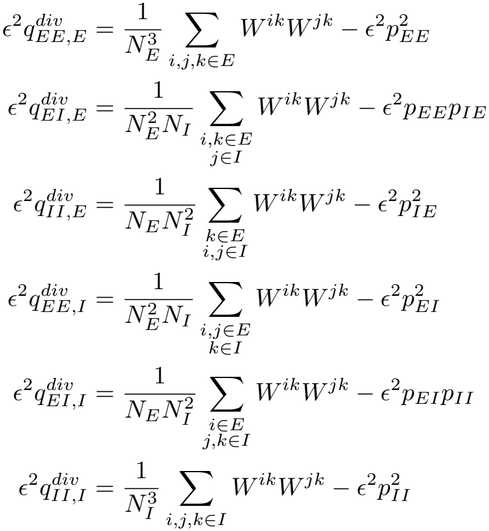

We also use the variable names 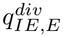 and 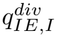 to refer to 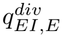 and 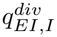, respectively. In other words, 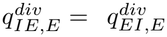 and 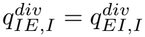.

The chain motifs:

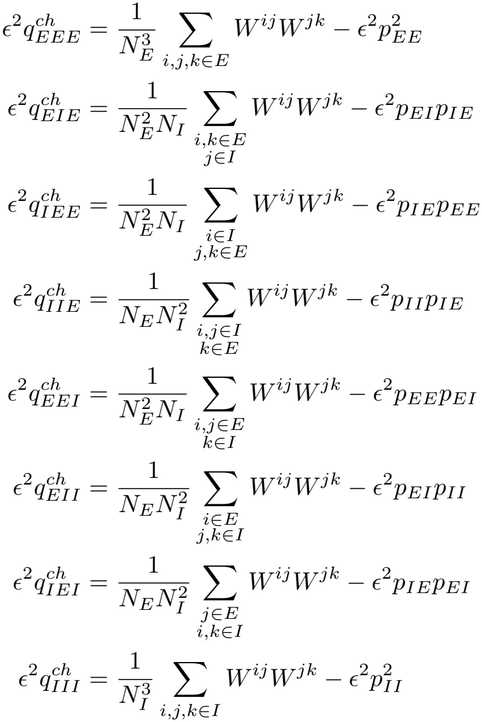

The open chain motifs:

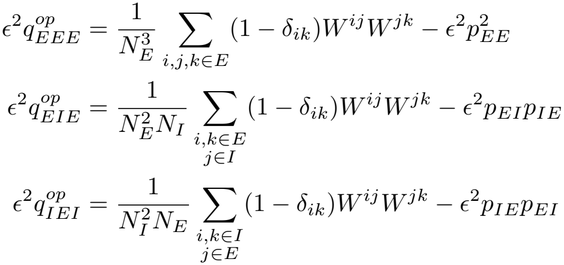

The reciprocal motifs:

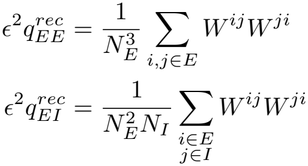

### H. Conditioned motif strengths

Conditioned convergent motifs:

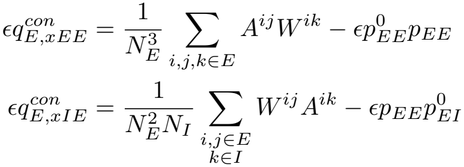

Conditioned convergent motifs (continued):

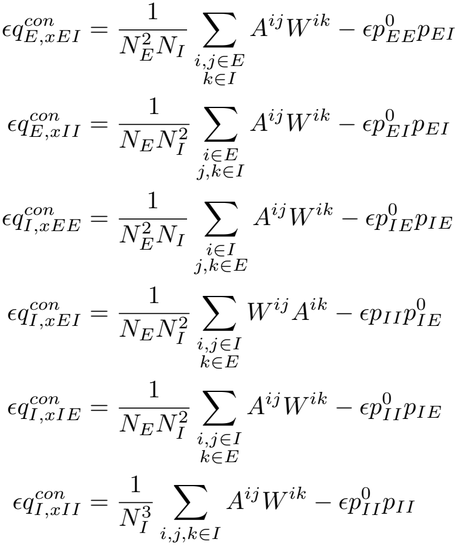

Conditioned divergent motifs:

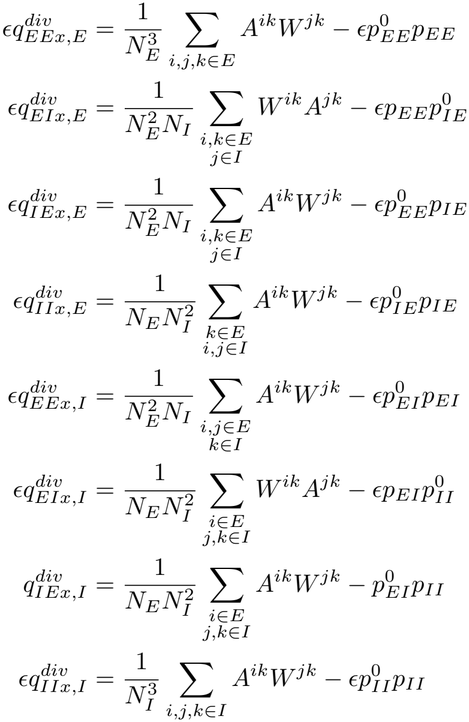

Conditioned chain motifs:

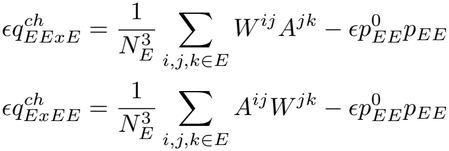

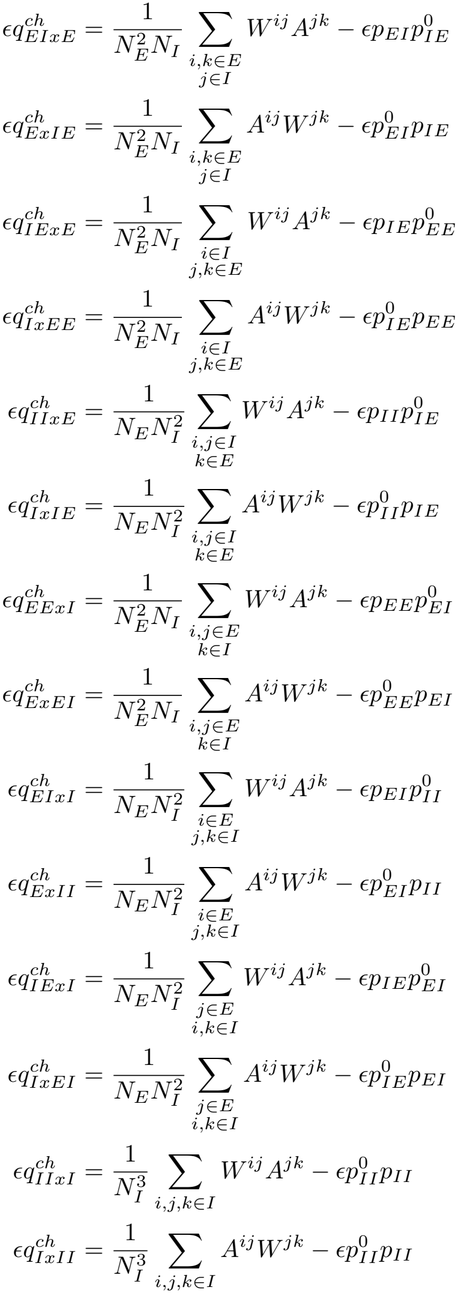

Conditioned reciprocal motifs

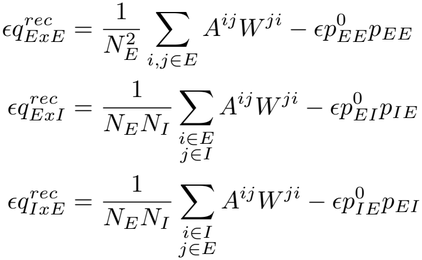

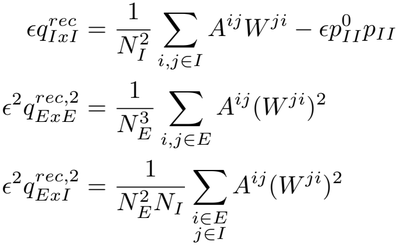

### I. Motif frequencies

Given the adjacency matrix **A**, the motif frequencies are defined as follows:

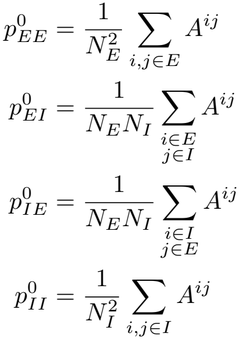

The convergent motifs:

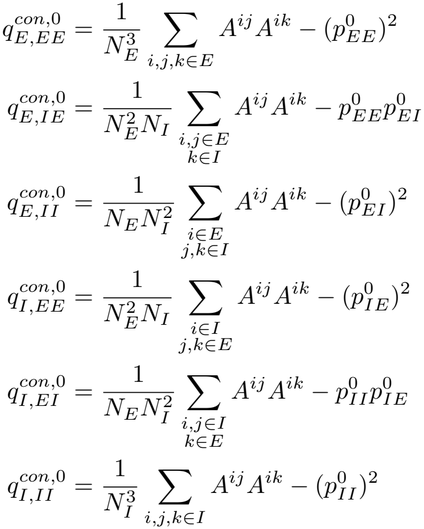

The divergent motifs:

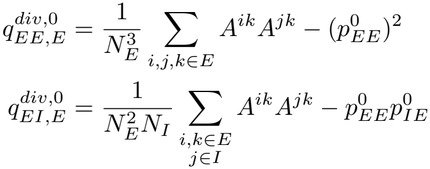

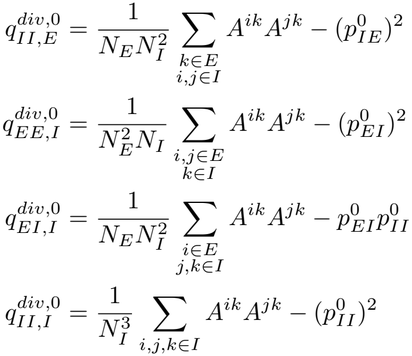

The chain motifs:

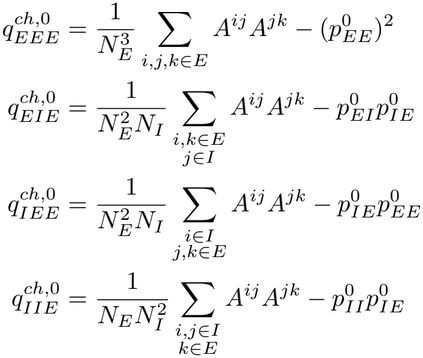

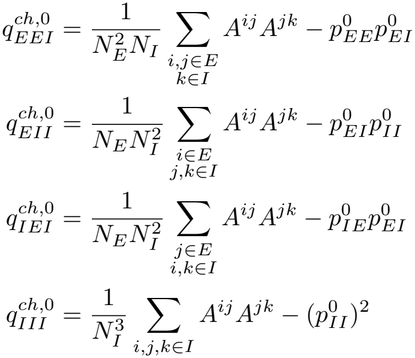

The chain motifs

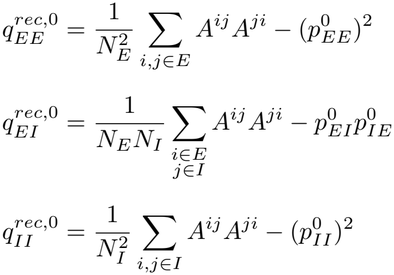

## APPENDIX C: DYNAMICAL EQUATIONS FOR MOTIF STRENGTHS

Population-averaged excitatory firing rate:

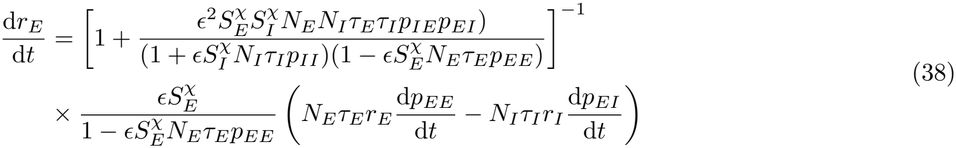

Population-averaged inhibitory firing rate:

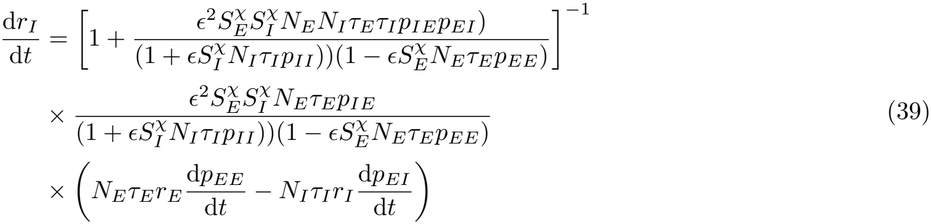

where 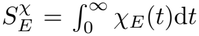 and 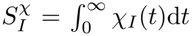. The symbols *τ*_*E*_ and *τ*_*I*_ are the excitatory and inhibitory synaptic time constants, both set to *τ*_syn_ = 5 ms in our model.

Dynamics of mean synaptic strengths:

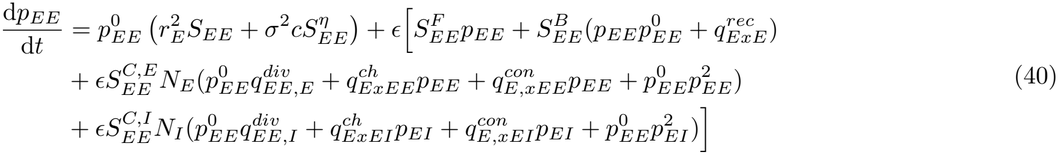

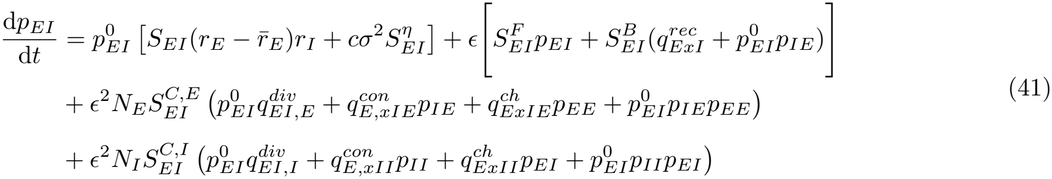

Dynamics of convergent motifs:

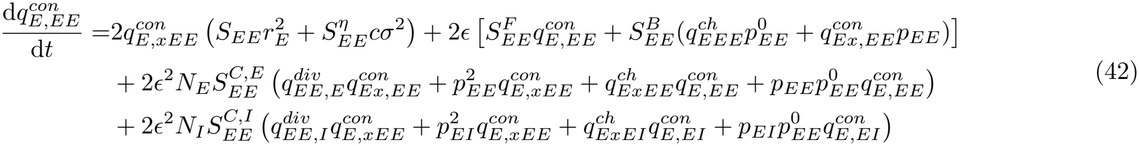

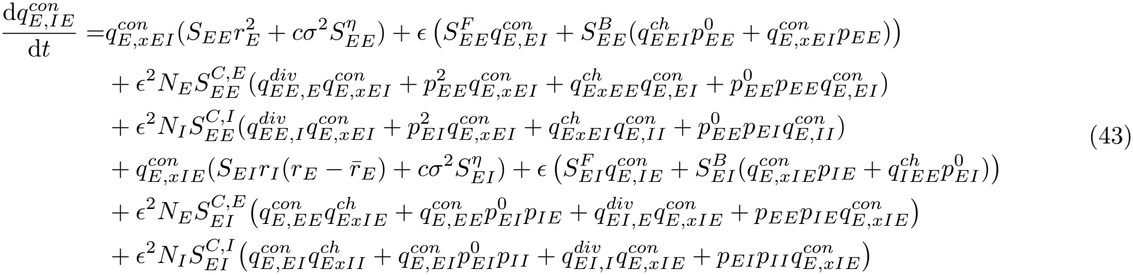

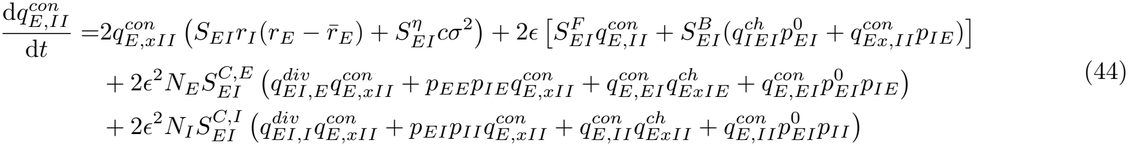

Dynamics of divergent motifs:

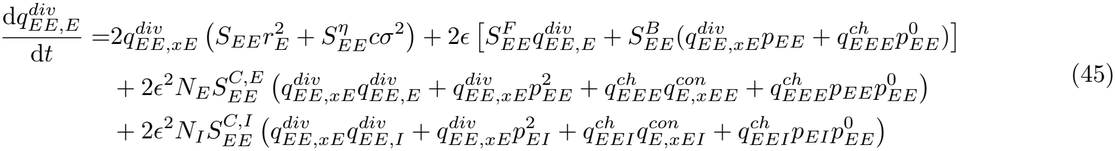

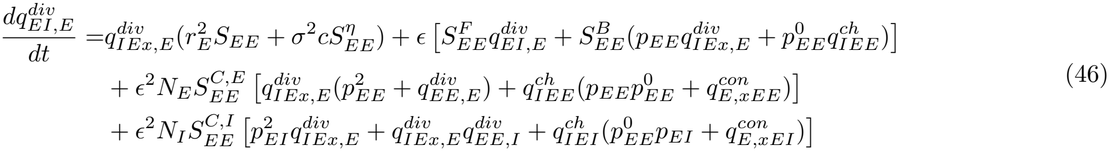

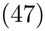

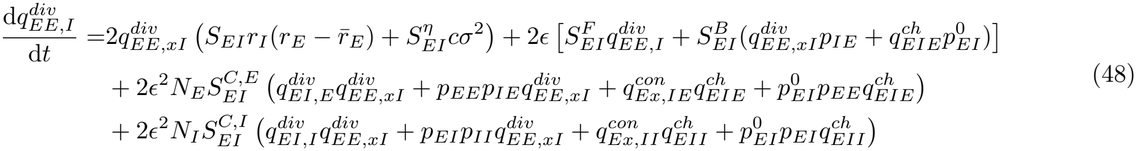

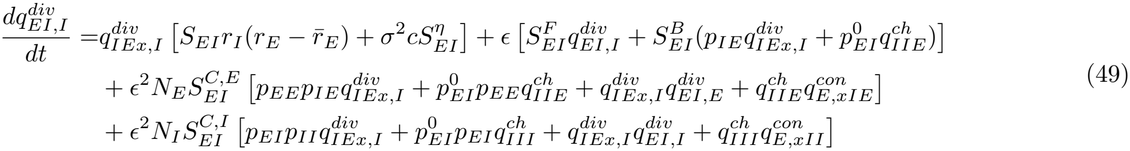

Dynamics of chain motifs:

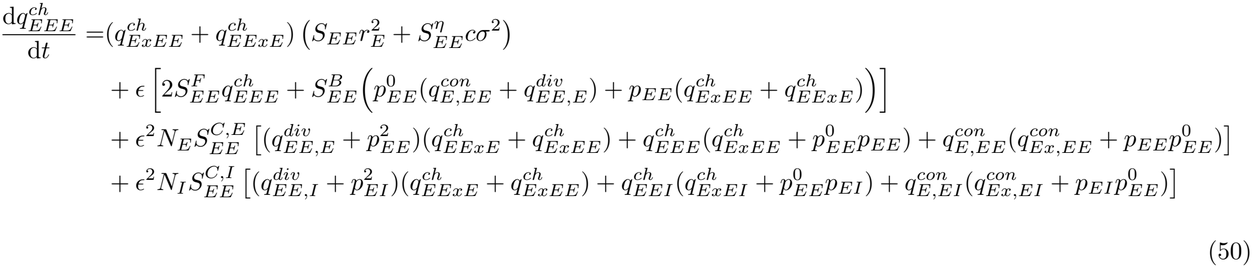

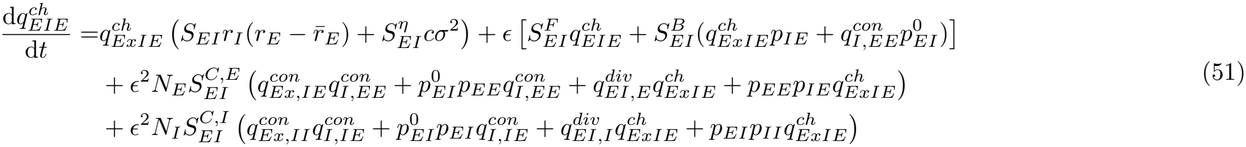

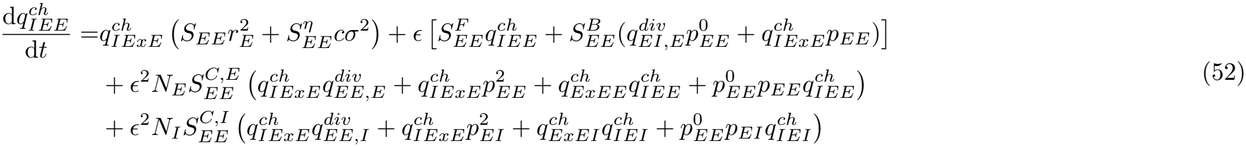

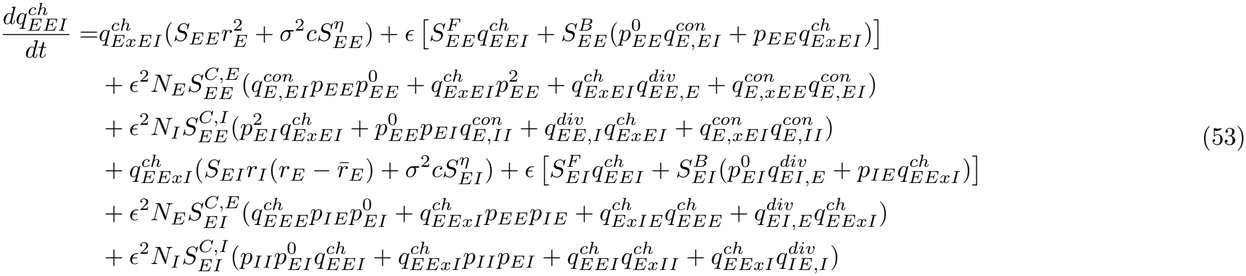

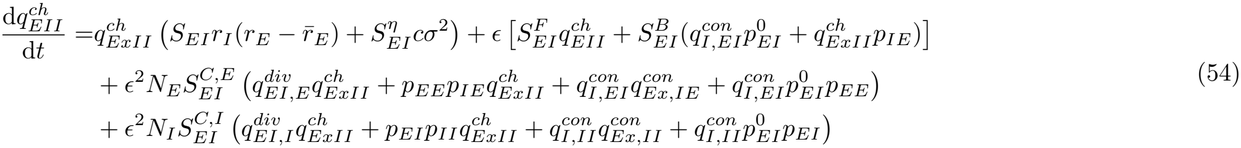

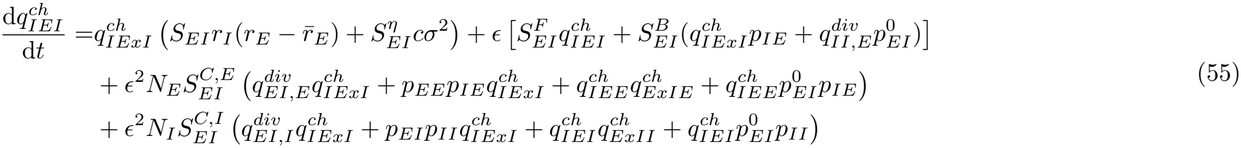

Dynamics of open chain motifs:

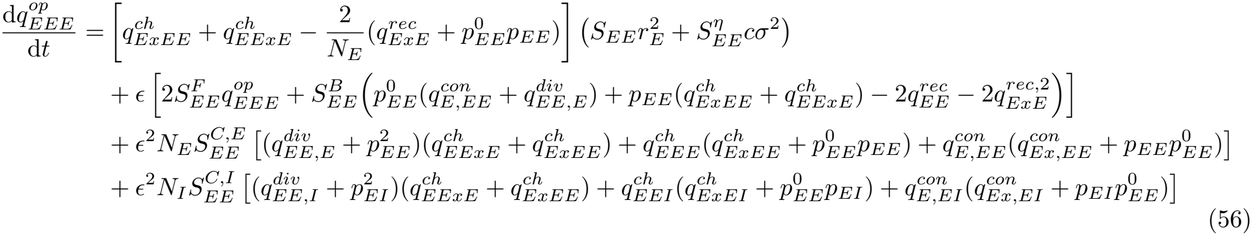

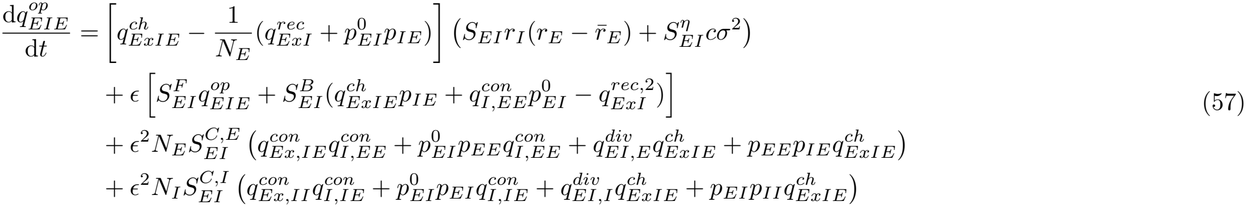

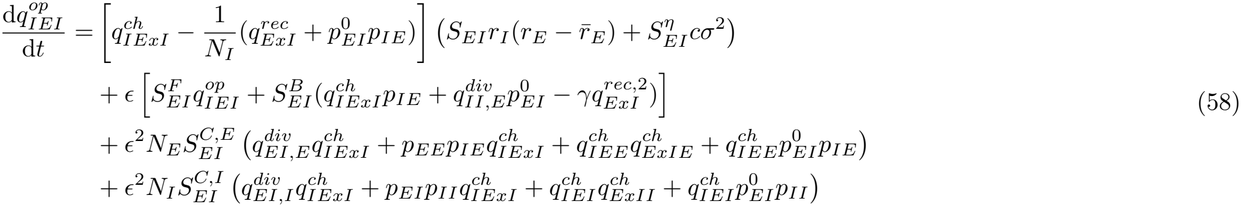

where γ = *N*_*E*_*/N*_*I*_ .

Dynamics of reciprocal motifs:

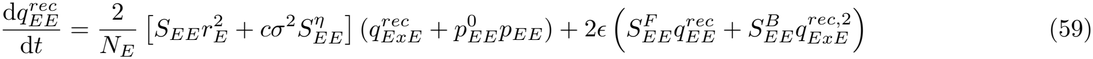

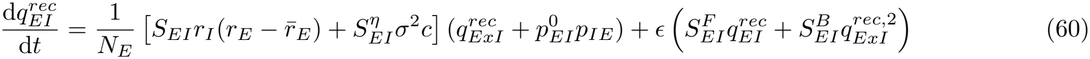

Dynamics of conditioned convergent motifs:

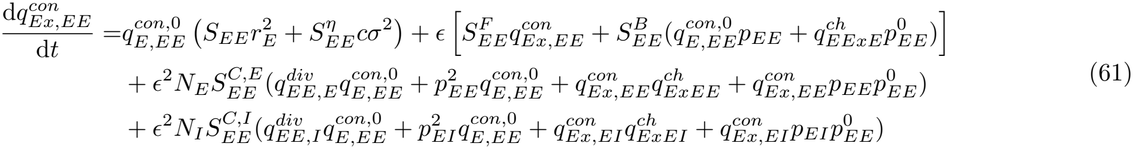

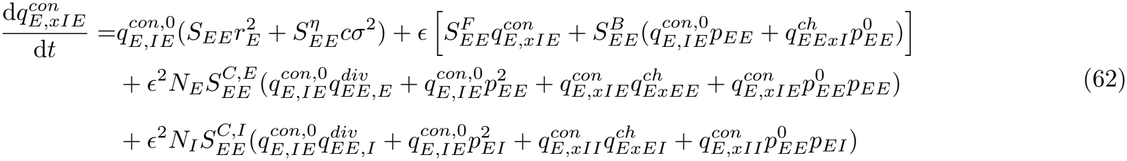

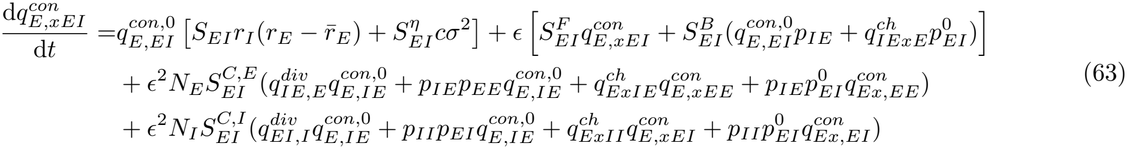

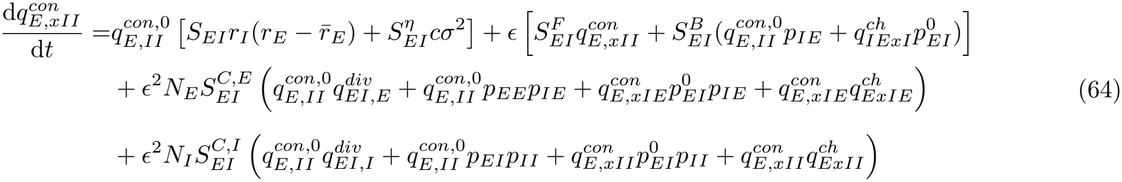

Dynamics of conditioned divergent motifs:

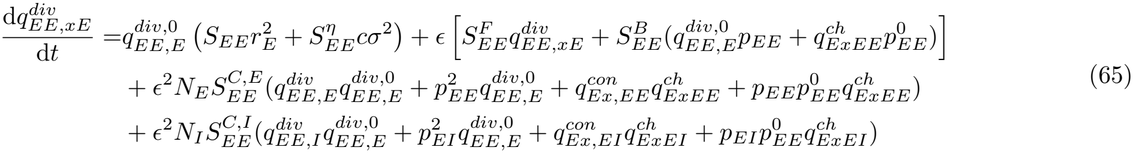

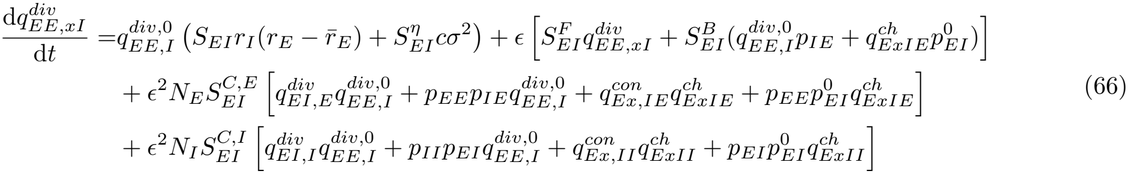

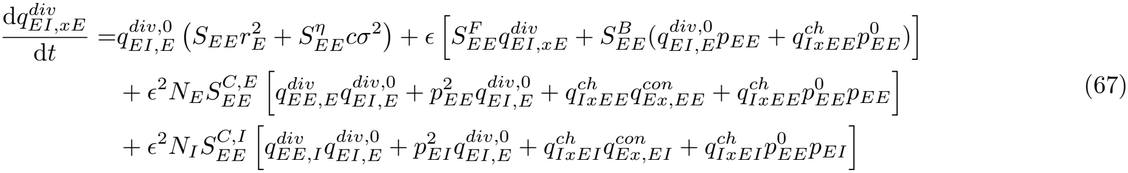

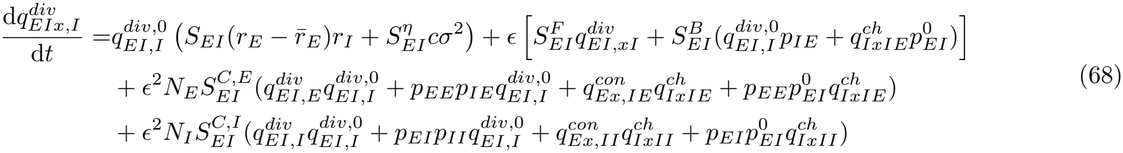

Dynamics of conditioned chain motifs:

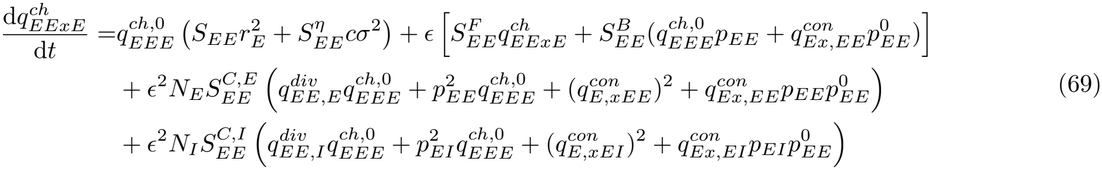

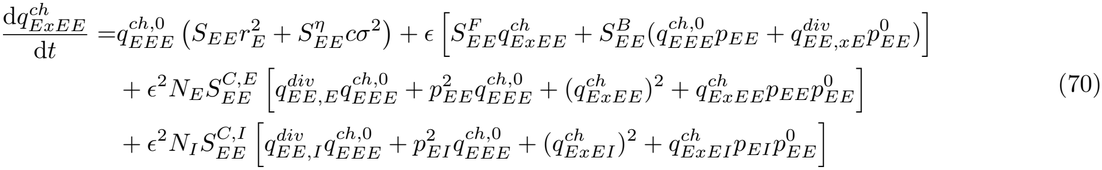

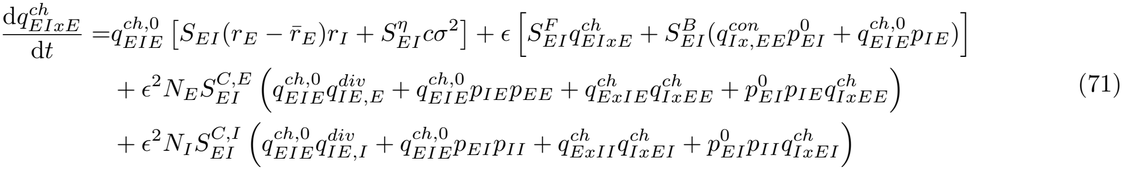

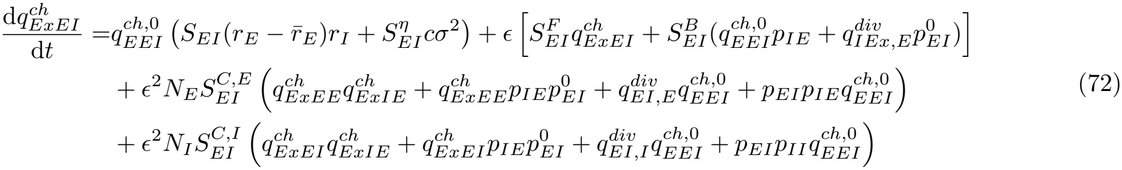

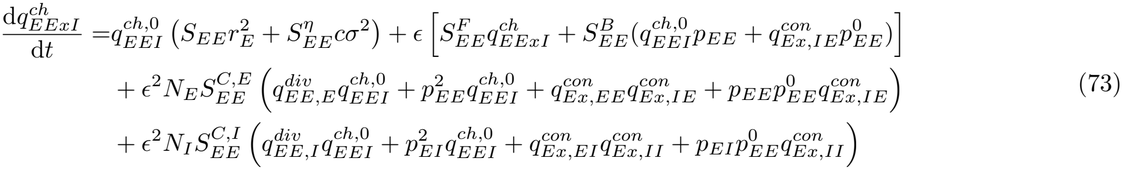

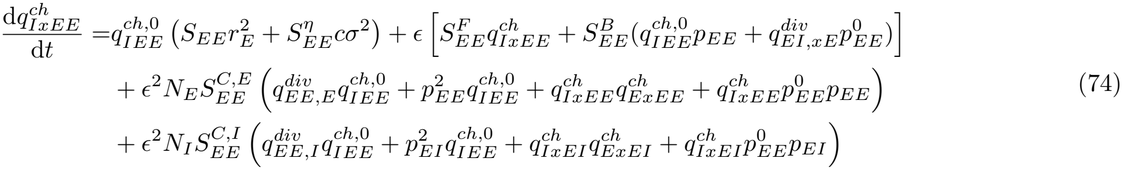

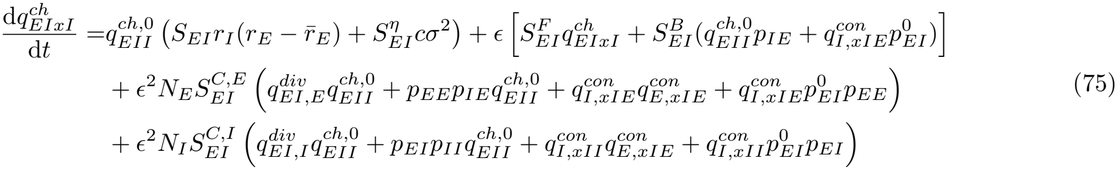

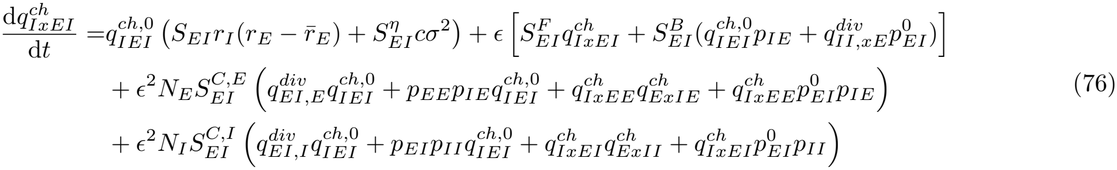

Dynamics of conditioned reciprocal motifs

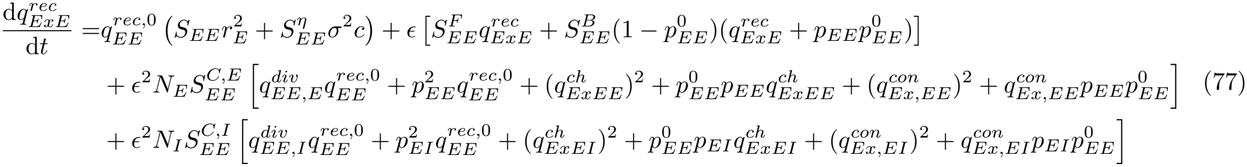

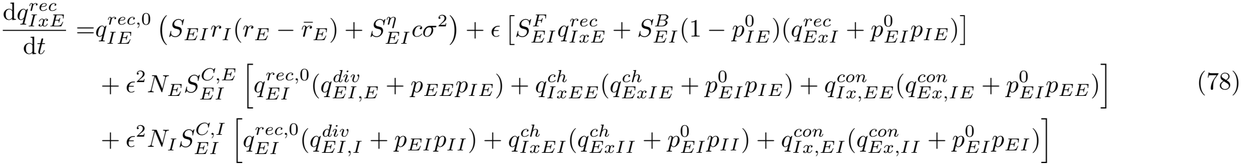

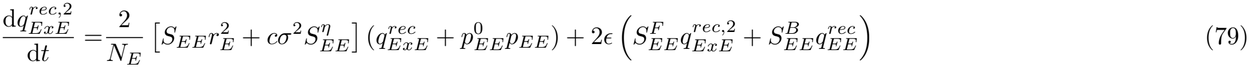

Note that if we set *c* = 0 and *N*_*E*_ = *N* in Eq. 79, we recover Eq. (54) in Ref. [9].

## APPENDIX D: DEFINITIONS AND VISUALIZATION OF MOTIF COEFFICIENTS

Excitatory motif coefficients:

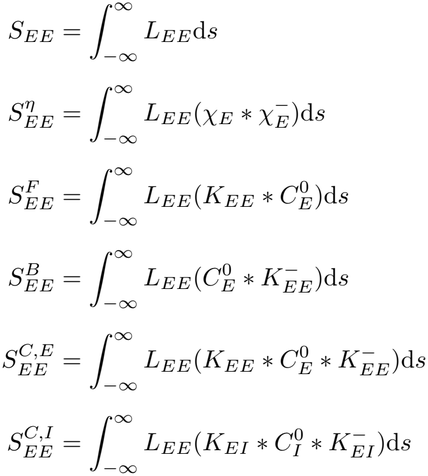

Inhibitory motif coefficients:

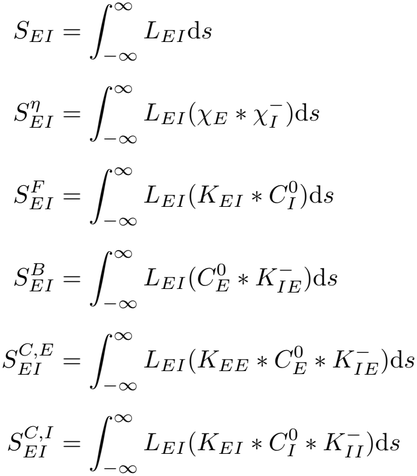

These integrands are visualized in Figure 11 below.

**FIG. 11.**
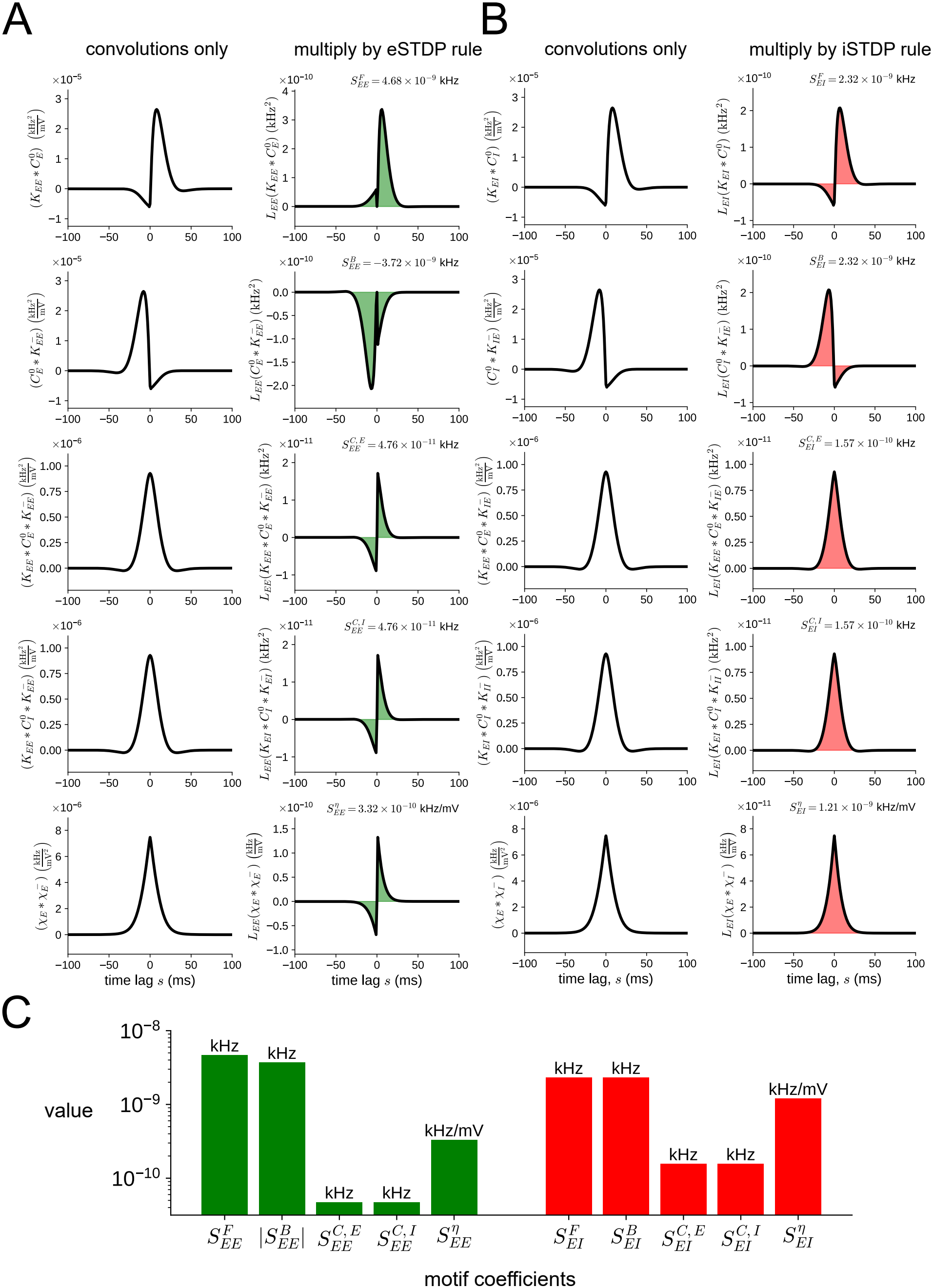
(A) eSTDP motif coefficients (B) iSTDP motif coefficients and (C) barplot comparing them. These are computed using the initial connectivity and linear responses of the Erdős–Rényi networks in Figs 3-5 of the main text.

## APPENDIX E: DERIVATIONS OF DYNAMICAL EQUATIONS

### Population-Averaged Firing rates

We follow previous work [10, 12] in deriving the dynamics of the mean population firing rates under eSTDP and iSTDP. The quasi-stationary firing rates follow

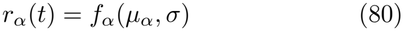

where *f*_*α*_ is a transfer function that maps the mean *µ*_*α*_ and standard deviation *σ* of the input voltage to the output firing rate *r*_*α*_ for *α ∈ {E, I}*. We assume that *σ* is constant in time and uniform across cell types but that the mean *µ*_*α*_ is unique to each cell type and time-dependent (due to eSTDP and iSTDP), following:

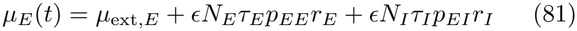

for the excitatory neurons and

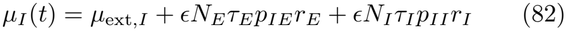

for the inhibitory neurons. Assuming that 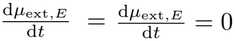, the time derivatives are given by

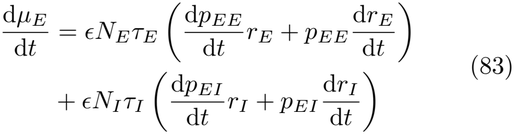

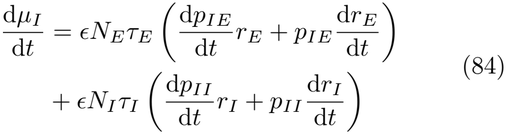

If we differentiate Eq. 80 with respect to time for both cell types, this yields

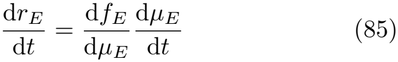

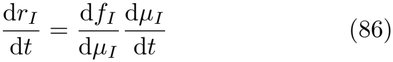

Inserting Eq. 83 and 84 into Eq. 85 and 86 yields

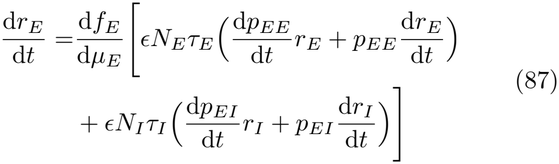

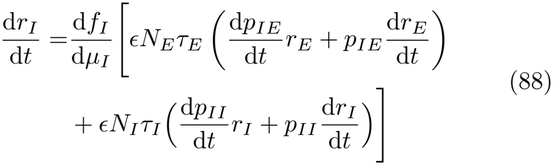

Define 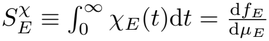 and 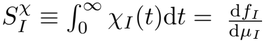 where *χ*_*E*_(*t*) and *χ*_*I*_(*t*)are the population-averaged linear response functions for the excitatory and inhibitory neurons respectively. Since *E→ I* and *I → I* synapses are not plastic, we also have that 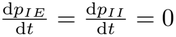. Plugmotif coefficients ging these in and solving for 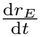 and 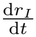 yields

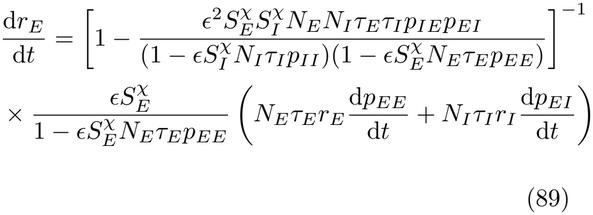

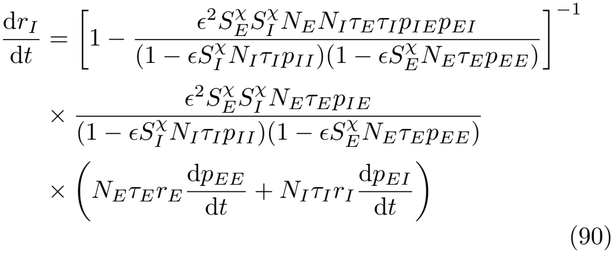

For the sake of compactness, we leave the firing rate equations in terms of 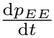 and 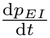 . The dynamics of the mean synaptic strengths *p*_*EE*_ and *p*_*EI*_ are derived in the following two subsections.

### Excitatory to excitatory mean synaptic weight

Mean synaptic weight from E to E neurons:

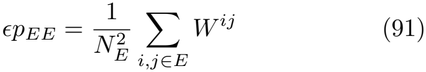

Taking the time derivative of both sides yields

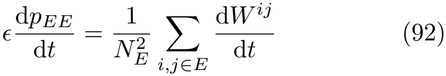

Dynamics of a weight from excitatory *j* to excitatory *i*:

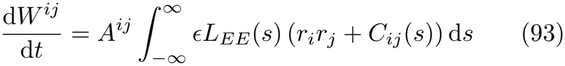

When connections *W*^*ij*^ are weak, we can expand the cross-covariance *C*_*ij*_(*s*) in a Neumann series and truncate to first order, yielding:

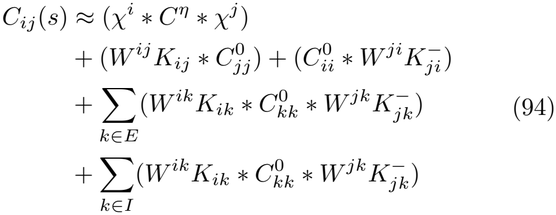

We insert Eq. 94 into Eq. 93 and then insert that expression into Eq. 92. Substituting in averaged network quantities *χ*_*E*_, *K*_*EE*_, *K*_*EI*_, 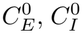 and replacing *C*^*η*^ with *σ*^2^*c* due to correlated inputs, this yields:

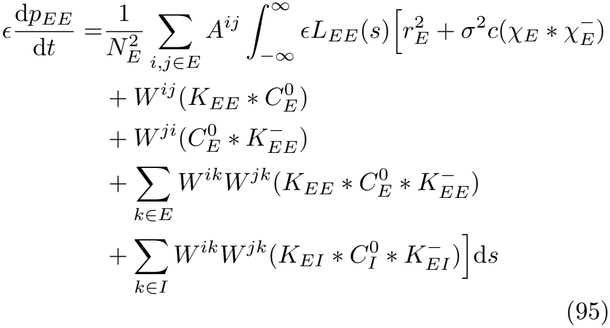

Canceling *ϵ* on both sides, substituting 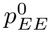 for 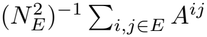 and rearranging:

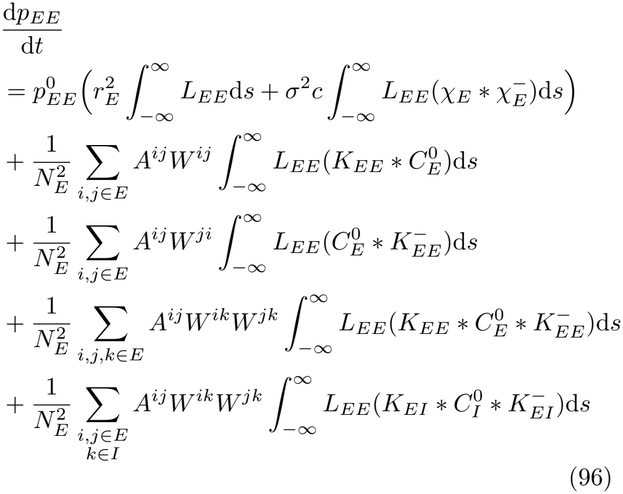

where we have suppressed the time dependence (*s*). If we define the eSTDP motif coefficients *S*_*EE*_, 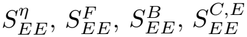, and 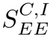 as in Appendix D and insert them into Eq. 96, we have

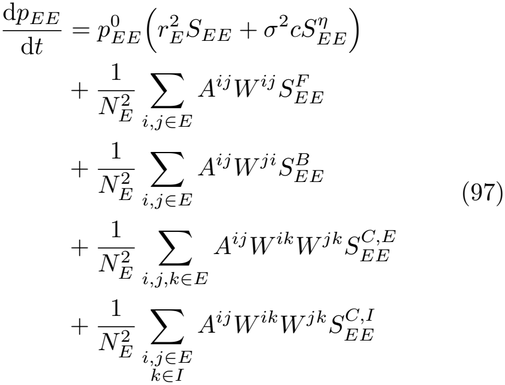

If we note the motif definitions

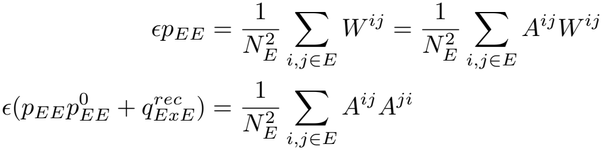

and perform re-summing [9, 44]

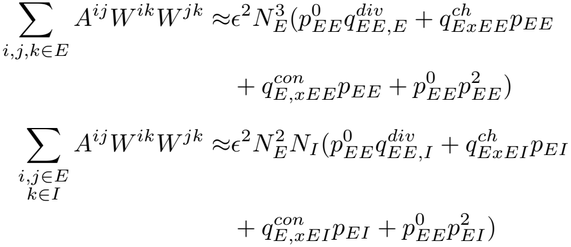

and insert these into Eq. 97, we have

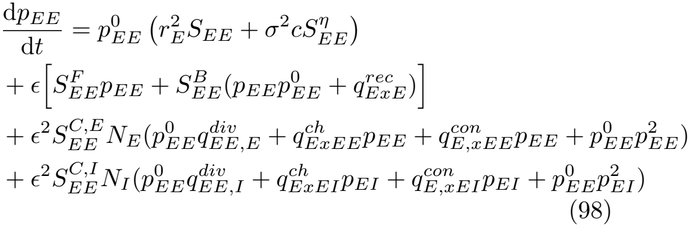

If the network is unstructured, the higher-order *q*’s vanish and this expression becomes

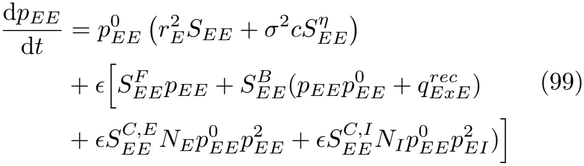

If we assume, as in [10], that 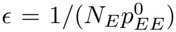 then this becomes:

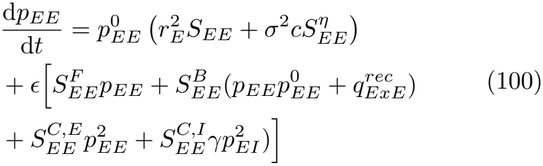

where 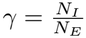 and we have retained 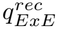 for comparison with Ref. [10]. The expression above matches equation (2) in reference [10] aside from notational differences.

### Inhibitory to excitatory mean synaptic weight

Mean synaptic weight from I to E neurons:

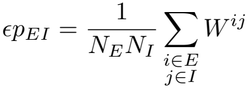

Taking the time derivative of both sides yields

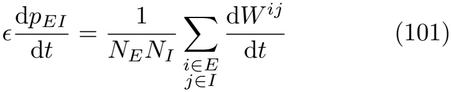

Dynamics of a weight from inhibitory *j* to excitatory *i*:

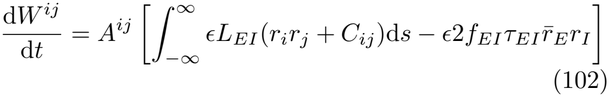

As in the excitatory to excitatory mean synaptic weight case, we substitute in the cross-covariance expansion Eq. 94 along with the network-averaged quantities into Eq. 102 and substitute this whole expression into Eq. 101, yielding

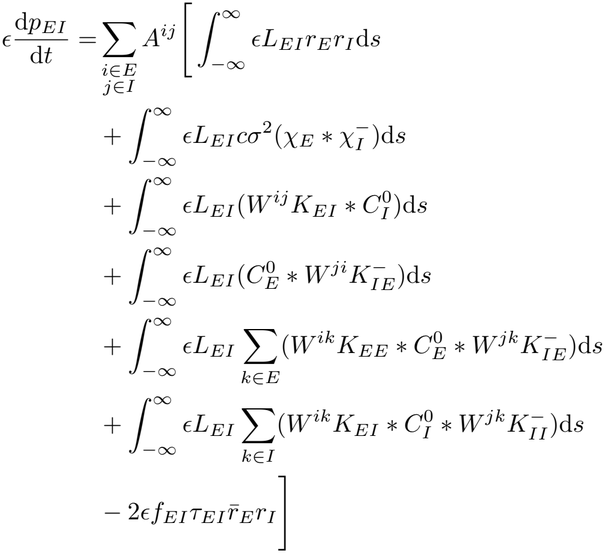

Cancelling an *ϵ* on both sides and collecting the sums

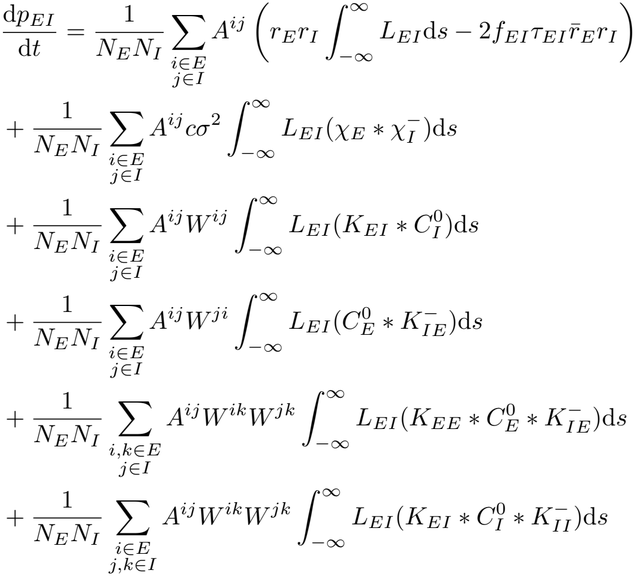

Inserting motif definitions and applying resumming, we have

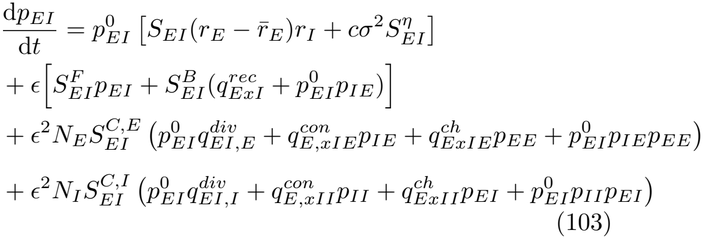

where the iSTDP motif coefficients *S*_*EI*_, 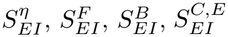, and 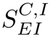 are defined as in Appendix D. If the network is unstructured (*q*’s = 0) and we let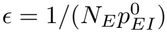, we get

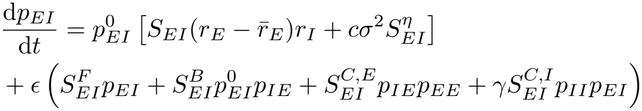

And if we further assume that 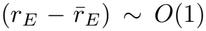 and dominates the second *O*(*ϵ*) term, we recover which matches Eq. 4 in reference [10].

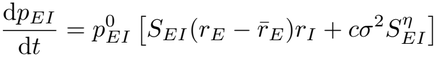

### Conditioned convergent motif 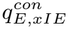

Definition:

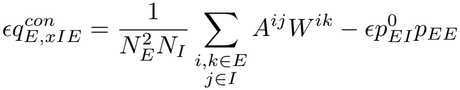

Differentiating with respect to time:

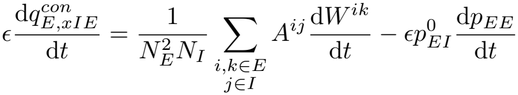

Substituting in Eq. 93 and expanding the cross-covariance:

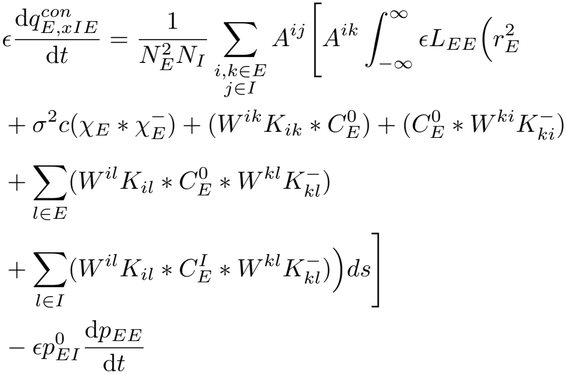

Cancelling *ϵ*, substituting in network-averaged quantities and response kernels

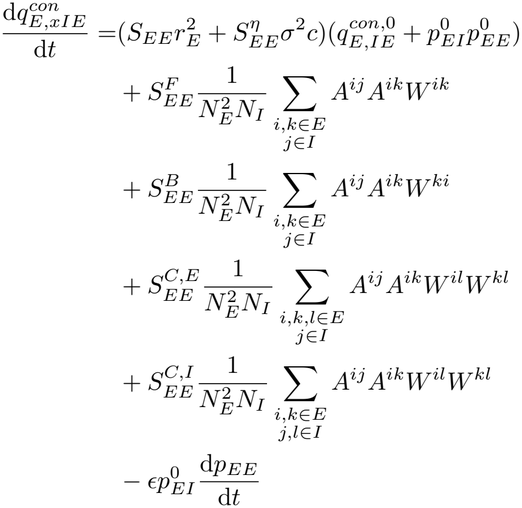

Inserting motif definitions, applying re-summing, and cancelling terms with those in 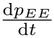;

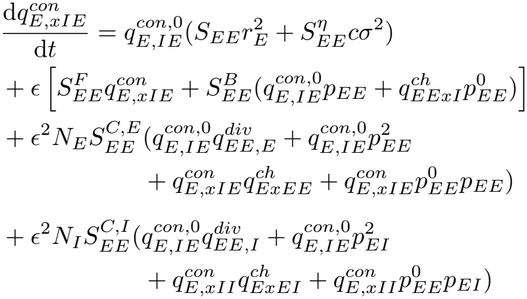

### Conditioned convergent motif 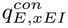

Definition:

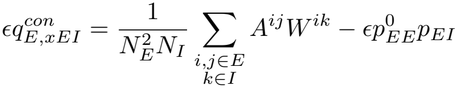

Differentiating with respect to time and and inserting Eq. 102:

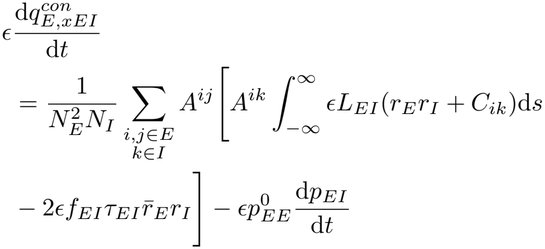

Cancelling an *ϵ*, expanding the cross-covariance, inserting response kernels, performing re-summing, and cancelling common terms in 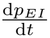, the final expression is:

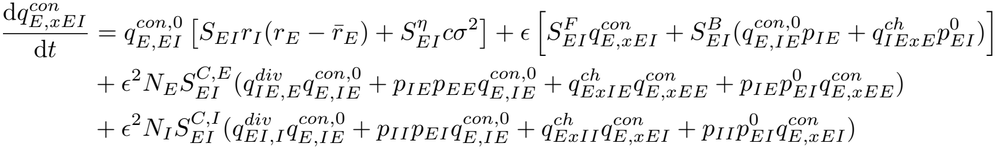

### Convergent motif 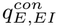

Definition:

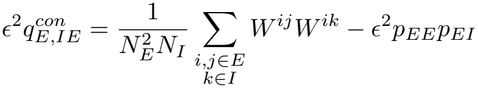

Differentiating with respect to time:

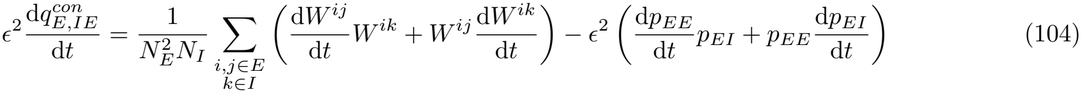

Applying the cross-covariance expansion to the first term, we have:

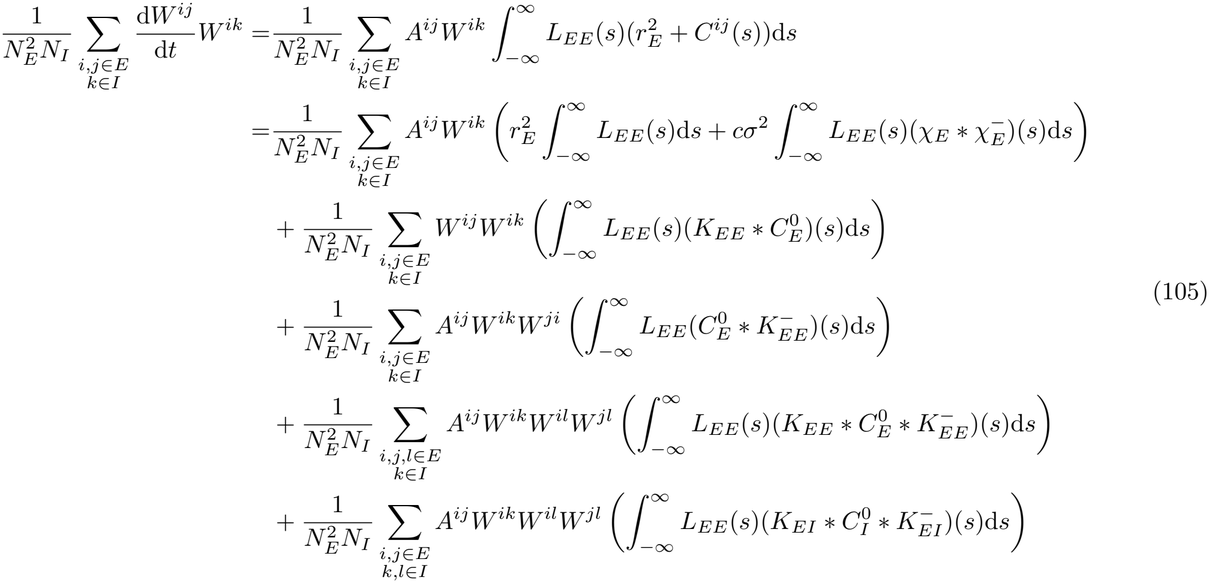

With the motif definitions:

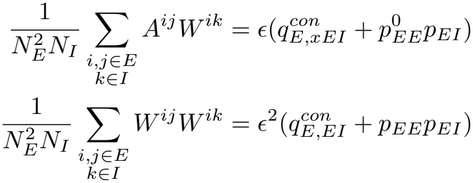

and re-summing approximations:

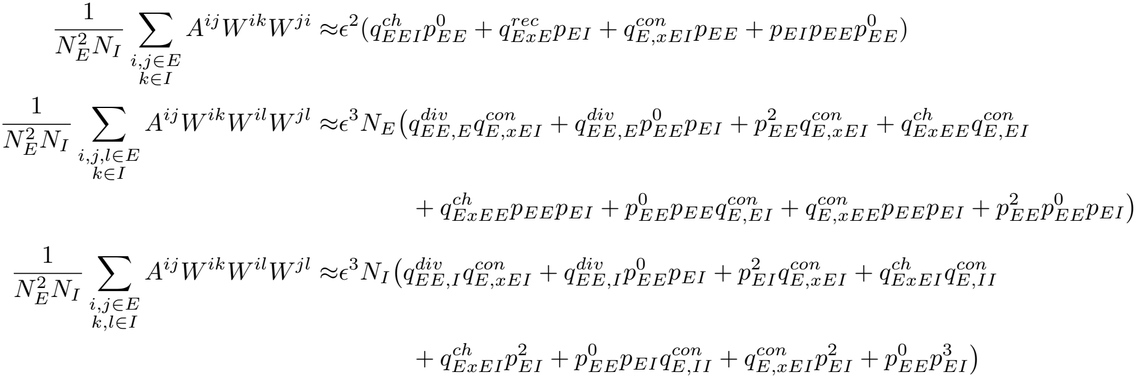

Eq. 105 becomes

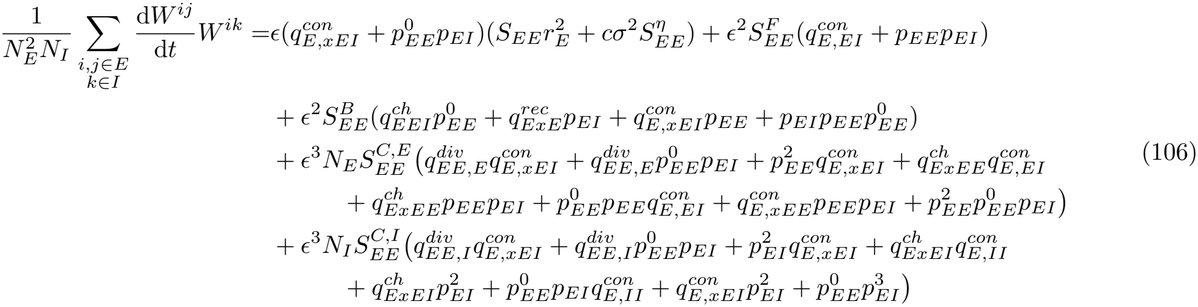

Now applying the cross-covariance expansion to the second term in Eq. 104:

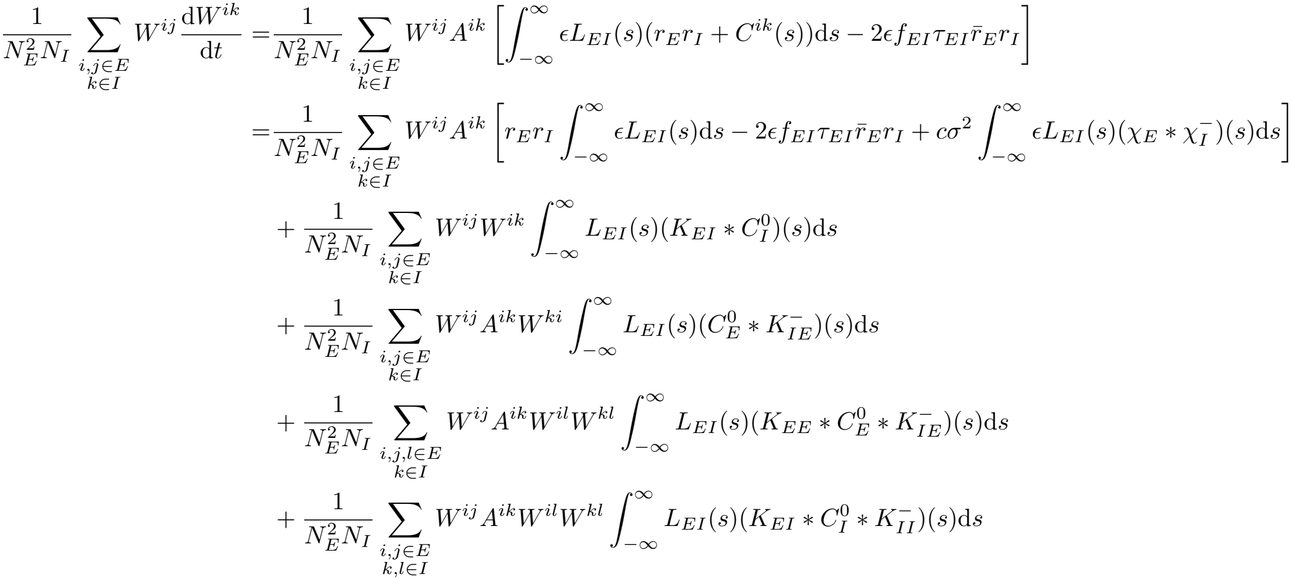

Applying motif definitions and resumming approximations, this becomes:

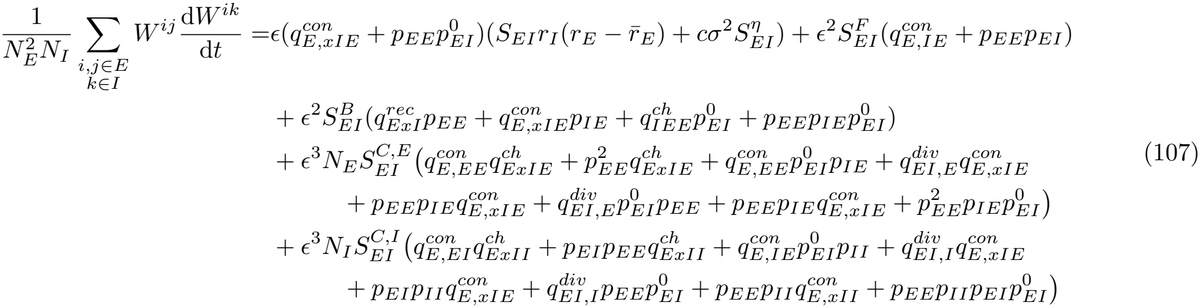

Now substituting Eqs. 105 and 107 into the original expression Eq. 104, we get the final result:

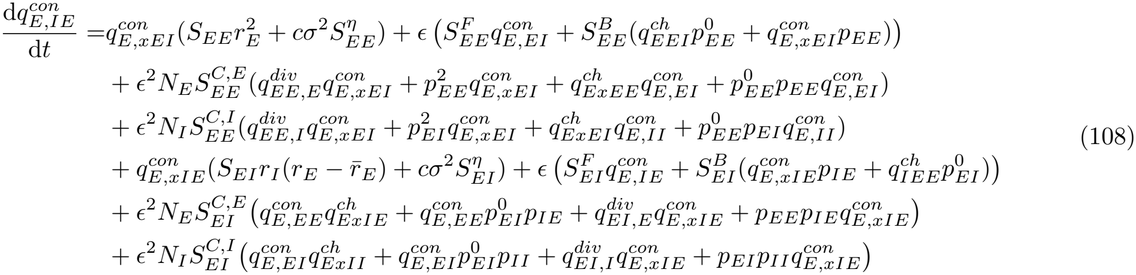

### Open chain and reciprocal loop dynamics

We extend the analysis of loops and open chains from ref. [9] to include inhibitory neurons/plasticity and stimulus correlations. As an example, we show the derivation for the mixed chain motif 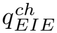 here. This motif can be decomposed as

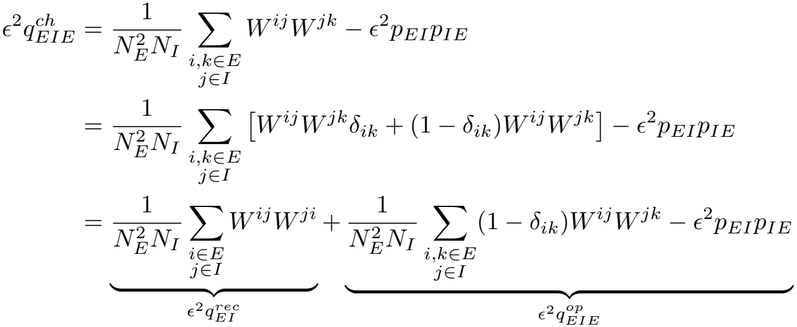

where *δ*_*ik*_ is the Kronecker delta function = 1 for *i* = *k* and 0 for *i ≠ k*. This 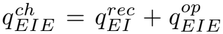 defines the reciprocal motif 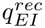 and open chain motif 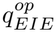 as

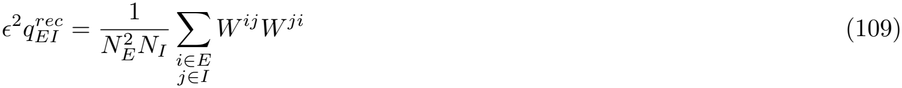

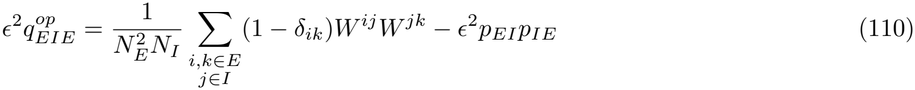

We now obtain the dynamics of these motif variables that comprise the chain motif 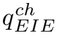. Differentiating Eq. 109 with respect to time:

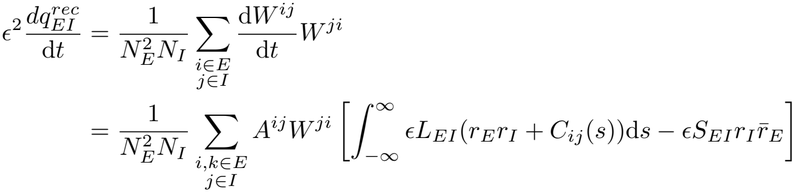

Cancelling an *ϵ* and expanding the cross-covariance up to the backward term yields

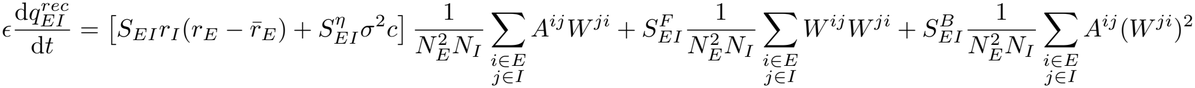

Substituting in motif definitions yields the dynamics for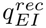:

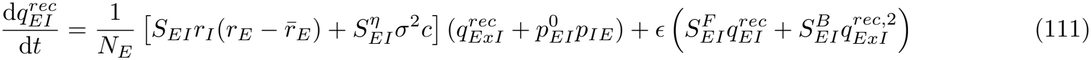

where we have defined the auxiliary motif

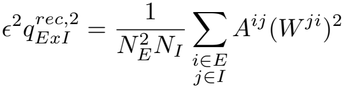

whose dynamics are 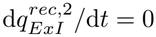 since there is no *E → I* plasticity. Now, with the relationship 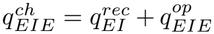 we have that

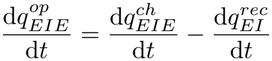

Inserting Eq. 51 for 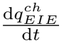and Eq. 111 for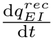, this becomes:

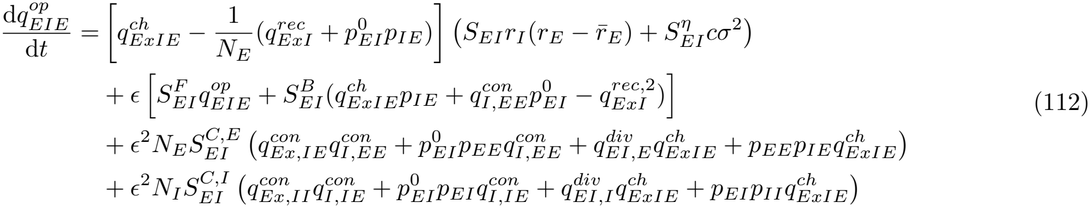

## APPENDIX F: LOCAL INFORMATION TRANSFER IN POISSON SURROGATE MODEL

**FIG. 12.**
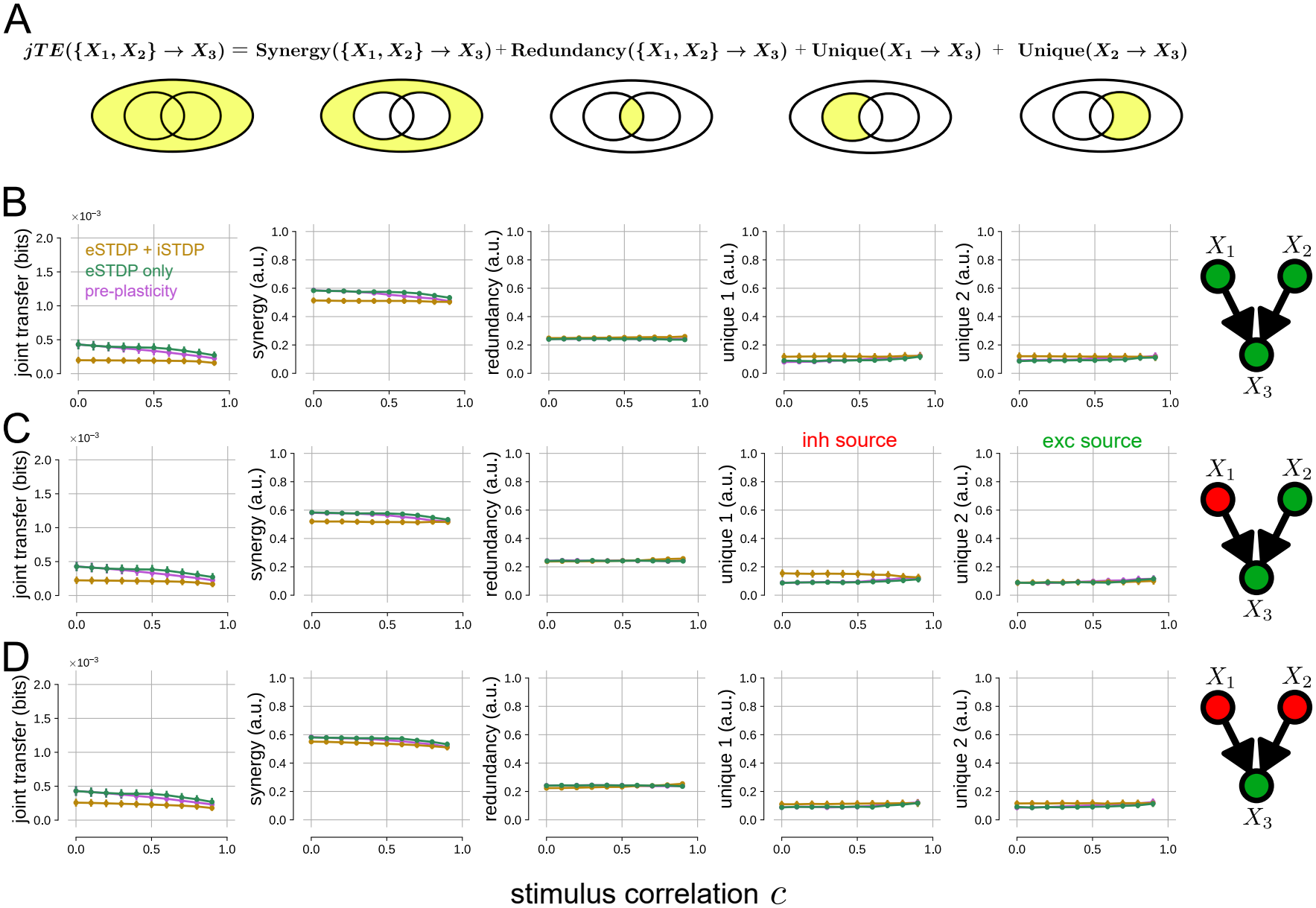
PID results across stimulus correlation level *c* but for the Poisson surrogate model described in Methods. In addition to the mixed motif 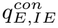 in (C), we also show results for the convergent motifs 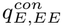 (B) and 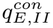 here.

## APPENDIX G: LOCAL INFORMATION IN DIVERGENT AND CHAIN MOTIFS

**FIG. 13.**
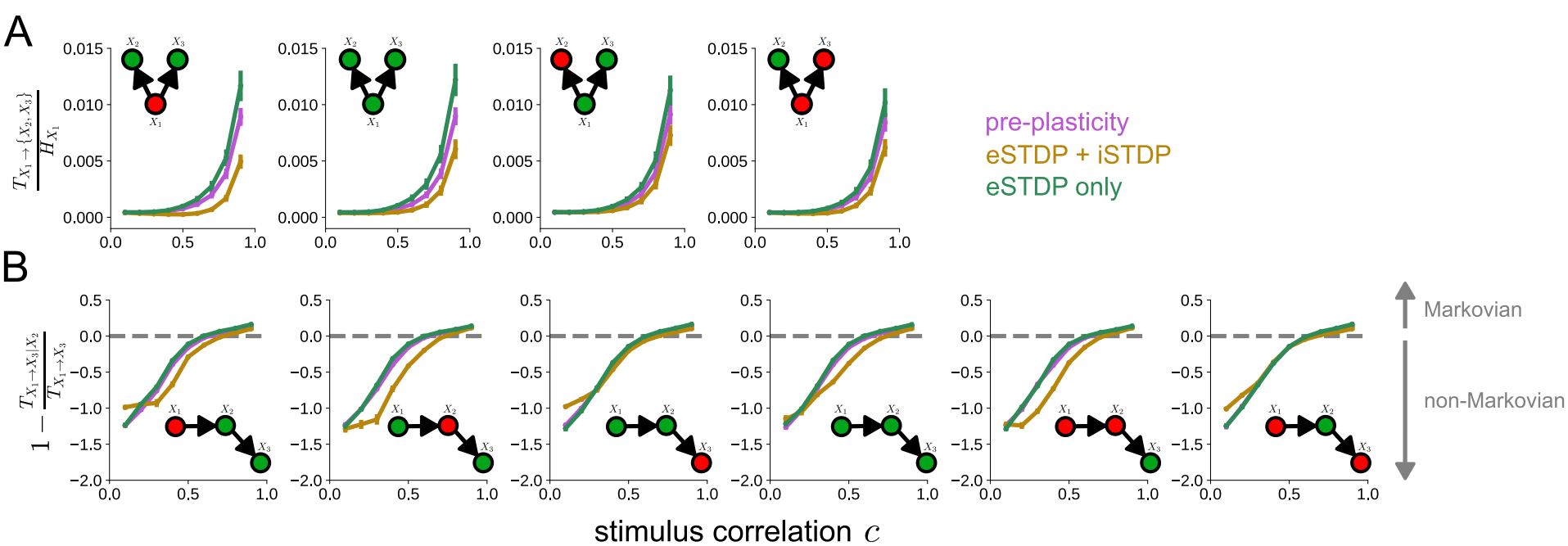
Local information transfer in divergent and chain motifs. (A) Transfer entropy 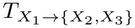 in divergent motifs as a function of the correlation of the stimulus provided to the network, before and after 3 hours of STDP. The transfer is normalized by the entropy of the sender neuron 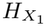. (B) Markovian index 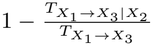 in the chain motifs, as a function of the stimulus correlation. Both metrics in (A) and (B) are evaluated from 10 minutes of spike train data before and after 3 hours of plasticity, at 100 randomly selected motifs from 5 different network seeds, each provided 5 different random stimulus realizations.

## APPENDIX H: EXAMPLE SPIKING ACTIVITY AND RECONSTRUCTIONS DURING RESERVOIR COMPUTING TASK

**FIG. 14.**
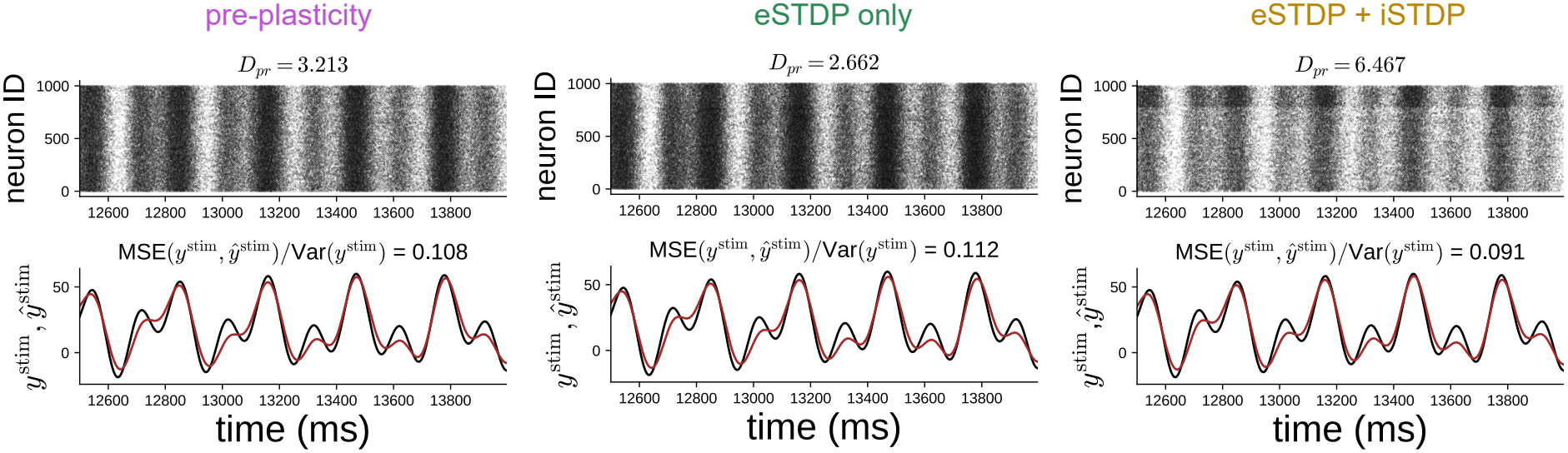
Example raster plots and reconstructions during presentation and decoding of sum-of-sines stimulus. The stimulus correlation level here is *c* = 0.5. The true stimulus *y*^stim^ is shown in black and the reconstruction based on the network activity *ŷ*^stim^ is shown in red. The participation ratios *D*_*pr*_ reported in these plots are un-normalized.

